# Fine-scale 3D genome rewiring and quantitative enhancer dependence in mouse germline development

**DOI:** 10.64898/2026.12.04.771499

**Authors:** Masahiro Nagano, Defne Ceyhan, Deniz Erkok, Maxim Imakaev, Wei-Lin Qiu, Steven J. Solar, Varshini Ramanathan, Kazuhiro Takeuchi, Yasuhiro Murakawa, Leonid A. Mirny, Robin Andersson, Anders S. Hansen

**Affiliations:** Department of Biological Engineering, Massachusetts Institute of Technology, Cambridge, MA 02139, USA; Gene Regulation Observatory, Broad Institute of MIT and Harvard, Cambridge, MA 02139, USA; The Novo Nordisk Foundation Center for Genomic Mechanisms of Disease, Broad Institute of MIT and Harvard, Cambridge, MA 02142, USA; Koch Institute for Integrative Cancer Research, Massachusetts Institute of Technology, Cambridge, MA 02139, USA; Program in Computational and Systems Biology, Massachusetts Institute of Technology, Cambridge, MA, 02139, USA; Institute for Medical Engineering and Science, Massachusetts Institute of Technology, Cambridge, MA 02139, USA; College of Life Sciences, Inner Mongolia University, Hohhot 010070, China; Section for Computational and RNA Biology, Department of Biology, University of Copenhagen, Copenhagen 2200, Denmark; Harvard Medical School, Boston, MA 02115, USA; Department of Pathology and Biology of Diseases, Graduate School of Medicine, Kyoto University, Kyoto 606-8501, Japan; Institute for the Advanced Study of Human Biology (ASHBi), Kyoto University, Kyoto 606-8501, Japan; Laboratory for Gene Structure and Regulation, RIKEN Center for Integrative Medical Sciences, Yokohama 230-0045, Japan; Department of Physics, Massachusetts Institute of Technology, Cambridge, MA 02139, USA

## Abstract

How fine-scale 3D genome folding changes during development and why genes differ in their dependence on distal enhancers remain unclear. Here, we combine more than 10 billion Micro-C contacts per cell type with machine learning-mediated upscaling to resolve fine-scale genome folding across mouse germ-cell development. We find extensive changes in chromatin-loop strength and regulatory identity, while only 6.4% of embryonic-stem-cell microcompartment networks are conserved across four states. Integrating single-cell RNA and accessibility profiling with genetic deletions identifies *Otx2* and *Tfap2c* enhancers that quantitatively regulate germ-cell specification. Across 98 regulatory-element-gene pairs, deletion effects depend on both the relative contribution of an element and its target-promoter’s enhancer responsiveness. Highly accessible promoters exhibit lower distal enhancer-dependence, whereas cohesin-enriched promoters show higher enhancer-dependence. Incorporating promoter responsiveness to enhancers improves the quantitative fit of an activity-by-contact model. These findings reveal 3D regulatory architecture at unprecedented resolution and a promoter-dependent component of enhancer responsiveness.

## Introduction

Precise gene regulation during development depends on enhancers activating the correct promoters at the appropriate time while aberrant enhancer-promoter (E-P) looping causes developmental disorders and disease.^1–5^ E-P looping is constrained by 3D genome folding.^6^ Two major mechanisms are thought to explain most aspects of 3D genome folding. First, affinity-based interactions between blocks of chromatin largely explain A/B compartmentalization, most E-P loops, Polycomb-associated contacts, and microcompartments.^7–12^ Second, cohesin-mediated loop extrusion explains the formation of structural CTCF-CTCF loops and topologically associating domains (TADs).^7,13–15^ However, despite much progress, it remains unclear how fine-scale 3D genome structure, including enhancer-promoter interactions and microcompartments, is rewired during cell differentiation; quantitatively linking distal enhancers to their cognate promoters also remains a challenge.

Cell differentiation provides an attractive platform to explore these questions because changes in 3D genome folding and looping can be related to changes in gene expression through the lens of both establishment and maintenance. Through deep Hi-C profiling, Bonev *et al*. demonstrated that TADs and CTCF loops are rewired during neuronal differentiation.^16^ Single-cell Hi-C has also revealed developmental 3D genome reorganization in embryonic-stage mouse germ cells.^17^ However, due to resolution limitations of Hi-C, it largely remains unclear how interactions below the scale of TADs including *cis*-regulatory elements (CREs) and microcompartments are rewired during differentiation. While Micro-C overcomes the resolution limitations of Hi-C,^18,19^ achieving sufficient depth genome-wide to resolve microcompartments remains out of reach. Region-capture Micro-C (RCMC) overcomes this limitation and achieves unprecedented resolution, but enriches only a limited number of selected genomic regions and thus cannot provide genome-wide coverage.^9^ Thus, while resolving 3D genome structure at RCMC-resolution is necessary for progress, it has remained out of reach technically.

Here, we overcome this challenge through a new approach that integrates deep Micro-C across germ-cell differentiation with a sequence-based machine learning model, Manta, that trains on Micro-C and accurately denoises genome-wide maps to RCMC-resolution. We generate genome-wide Micro-C maps containing >10 billion unique ligations per cell type and systematically quantify the epigenomic identity and developmental rewiring of fine-scale loops. To analyze microcompartment dynamics across differentiation, we develop Graph-based Election via Leiden Clustering And Degree Averaging (GELADA) to call microcompartments genome-wide in Manta-predicted maps. By integrating the ultra-high-resolution 3D genome maps with single-cell multiome profiling (RNA and ATAC) and extensive CRE deletions, we identify key developmental enhancers with functional effects on germ-cell differentiation and derive quantitative rules relating enhancer activity, spatial contact and promoter state to transcriptional output. Together, our study shows fine-scale 3D genome structure to be highly dynamic and cell-type-specific undergoing extensive reorganization during germ-cell development, identifies developmentally important CREs, and defines quantitative principles governing the effects of individual regulatory interactions.

## Results

### Ultra-deep Micro-C resolves fine-scale 3D genome reorganization during mouse germ-cell development *in vitro*

To study ultra-fine-scale 3D genome reorganization dynamics during differentiation, we established well-characterized, physiologically relevant, and scalable *in vitro* models that recapitulate key developmental and functional features of mouse male germ-cell development.^20–26^ The ESC-to-primordial germ cell (PGC)-like cell (PGCLC) reconstitution system captures early development from pluripotency through germ-cell specification and epigenetic reprogramming^21–26^ (Figure 1A). Separately, germline stem cells (GSCs), derived from postnatal spermatogonia, provide an *in vitro* counterpart of undifferentiated spermatogonia^20,27^ (Figure 1A). Together, these models recapitulate key transcriptomic, epigenomic, 3D genome, and functional properties of their corresponding *in vivo* counterparts. Importantly, PGCLCs derived from pluripotent stem cells and cultured GSCs can ultimately produce functional gametes that give rise to live, fertile mice.^20–27^ Critically, because the corresponding *in vivo* populations, including the early embryonic epiblast, PGCs, and undifferentiated spermatogonia, are scarce,^28–30^ these systems provide the scalability, reproducibility, and genome-editing compatibility required for ultra-deep 3D genome mapping and systematic *cis*-regulatory perturbation.

**Figure 1.**
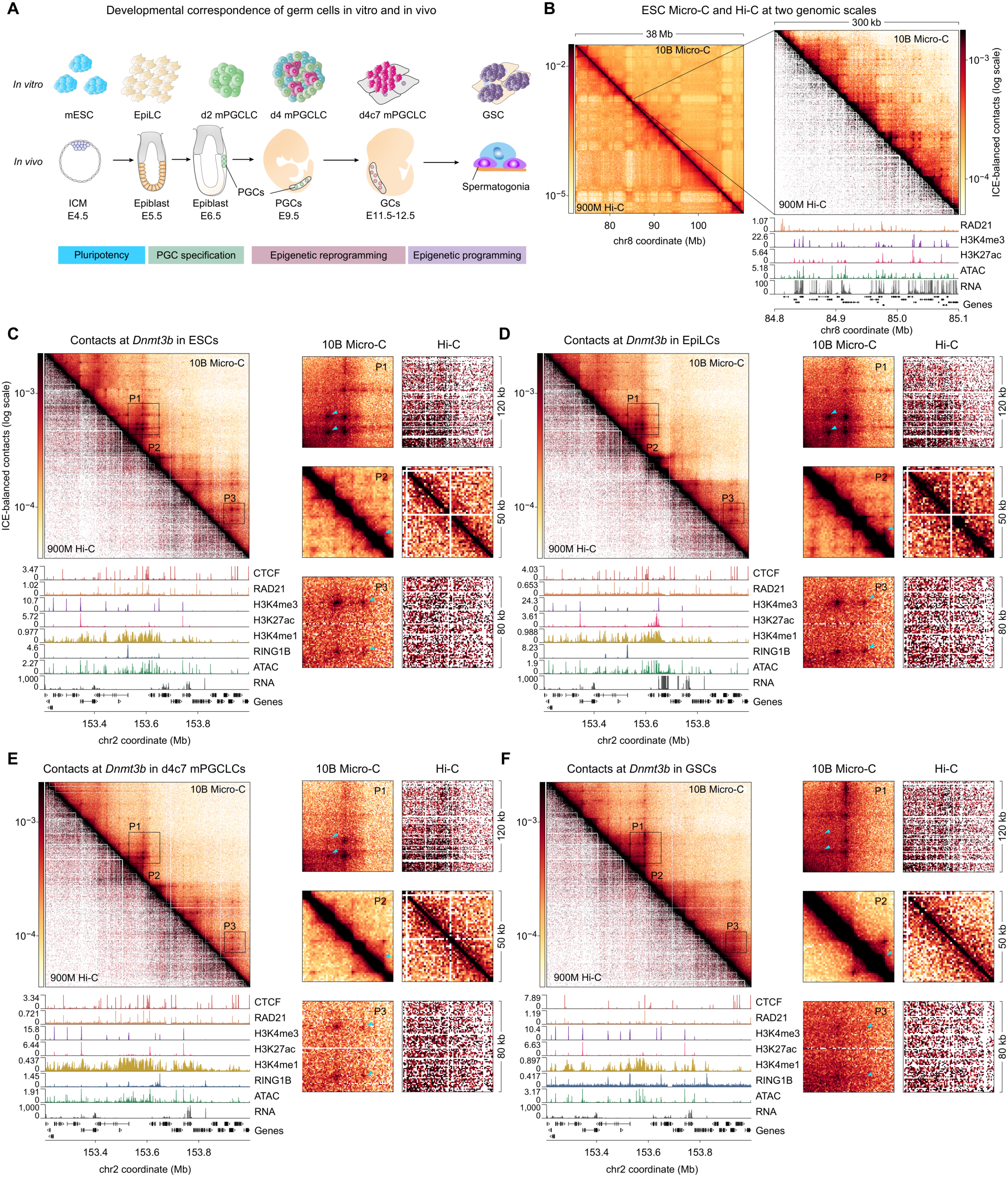
Ultra-deep Micro-C resolves fine-scale 3D genome organization across mouse germ-cell development. **(A)** Developmental correspondence between the *in vitro* germ-cell reconstitution system and representative stages of *in vivo* germline development. ESCs, EpiLCs, d2 and d4 mPGCLCs, d4c7 mPGCLCs, and GSCs are shown alongside their corresponding *in vivo* developmental stages (E4.5 epiblast, E5.5 epiblast, E7.5 PGCs, E9.5 PGCs, E11.5-E12.5 germ cells, and spermatogonia, respectively). Colored bars indicate the stages of pluripotency, PGC specification, epigenetic reprogramming, and epigenetic programming. m220 cells and mouse embryonic fibroblasts (MEFs) were used as feeder cells for d4c7 mPGCLC and GSC cultures, respectively. **(B)** Genome-scale comparison of ESC Micro-C and Hi-C contact maps. Combined maps show 10-billion-contact Micro-C in the upper-right triangle and 900-million-contact Hi-C in the lower-left triangle. The left map spans chr8:72.2–110.2 Mb (50-kb bins), and the right map shows a 300-kb interval at chr8:84.8–85.1 Mb (500-bp bins). ChIP-seq tracks for RAD21, H3K4me3 and H3K27ac, together with ATAC-seq and RNA-seq tracks, are shown below the maps. Contact maps show log10 ICE-balanced contacts. **(C-F)** Matched Micro-C and Hi-C maps of the *Dnmt3b* locus at chr2:153,206,784-153,998,336 in ESCs (C), EpiLCs (D), d4c7 mPGCLCs (E) and GSCs (F) at 1-kb resolution. The combined maps compare 10-billion-contact Micro-C (upper-right triangle) with 900-million-contact Hi-C (lower-left triangle). Boxes P1-P3 indicate zoom windows of approximately 120, 50 and 80 kb, respectively, shown for Micro-C and Hi-C. Tracks below each map show ChIP-seq signals for CTCF, RAD21, H3K4me3, H3K27ac, H3K4me1 and RING1B, together with ATAC-seq and RNA-seq signals. Color scales show log10 balancing-normalized contacts. Cyan arrowheads indicate focal interactions within the zoomed regions in ESCs.

We used genome-wide Micro-C to profile four representative cell types across germ-cell development: ESCs, EpiLCs, day-4 mPGCLCs cultured for an additional 7 days (d4c7 mPGCLCs) and GSCs, which correspond to the preimplantation epiblast, postimplantation epiblast, E11.5 mitotic prospermatogonia and undifferentiated spermatogonia, respectively (Figure 1A).^21,23–27^ We additionally profiled m220 feeder cells and mouse embryonic fibroblasts (MEFs) as somatic lineages. Our Micro-C maps reached a depth of 10.3-11.5 billion unique ligation pairs for each of these four cell types (Figure 1, Table S1) and thus represent the deepest 3D genome maps of a differentiation system reported to date to the best of our knowledge.

To validate our new Micro-C maps, we began by assessing their correspondence with previously reported Hi-C maps of the same differentiation system (∼900 million unique ligation products).^26^ At larger scales, Micro-C reproduced the A/B compartmentalization and TAD-scale patterns detected by Hi-C, indicating that the two assays captured the same large-scale developmental organization (Figures 1B and S1A). We next quantitatively compared the large-scale features obtained by Micro-C and Hi-C. Compartment-score profiles from the two assays were highly concordant within each matched cell type, with correlations of approximately 0.93-0.97, and principal component analysis grouped samples primarily by developmental identity rather than by assay (Figures S1B–S1D). Compartmentalization strength measured by saddle analysis was likewise preserved (Figure S1E). Insulation profiles showed somewhat lower, but still strong, within-cell-type concordance of approximately 0.86-0.95 (Figure S1F). Importantly, Micro-C recapitulated the previously identified increase in boundary number in d4c7 mPGCLCs and its subsequent reduction in GSCs (Figure S1G), consistent with previously reported augmented insulation after epigenetic reprogramming and insulation erasure during the development of undifferentiated spermatogonia.^26,27^

Having validated the correspondence between Micro-C and Hi-C at coarse resolution, we next zoomed into the resolution relevant to transcriptional regulation. Our ultra-deep Micro-C resolved numerous nested focal interactions and other fine-scale contact patterns that were largely invisible in the matched Hi-C maps (Figures 1B–1F and S2A–S2B). For example, at the *Dnmt3b* locus, which is highly expressed in EpiLCs, an EpiLC-specific enhancer-promoter interaction emerged at P2, accompanied by dynamic reorganization of surrounding CTCF-associated interactions at P1 and P3 during differentiation (Figures 1C–1F). Having confirmed the overall consistency of our Micro-C maps with published Hi-C data, we next explored how fine-scale chromatin interactions including E-P, P-P, CTCF-cohesin, and Polycomb-associated loops, together with microcompartments, are reorganized across germ-cell development.

### Chromatin loops undergo extensive rewiring according to shared and cell-type-specific epigenomic rules

We began by using our ultra-deep Micro-C maps to examine how individual loops change in strength and epigenomic identity across germ-cell differentiation. To compare matched interactions across cell types, we called loops from the merged Micro-C map using Mustache and retained a common reference set of 51,898 high-confidence loops.^31^ We quantified each loop separately in each cell type using AbLE, which measures focal contact enrichment after subtracting a genomic-distance-matched background (Figures 2A and S3A).^32^ Loop strengths were dominated by weak interactions, with reduced loop number and strength in d4c7 mPGCLCs (Figures 2A and S3B).

**Figure 2.**
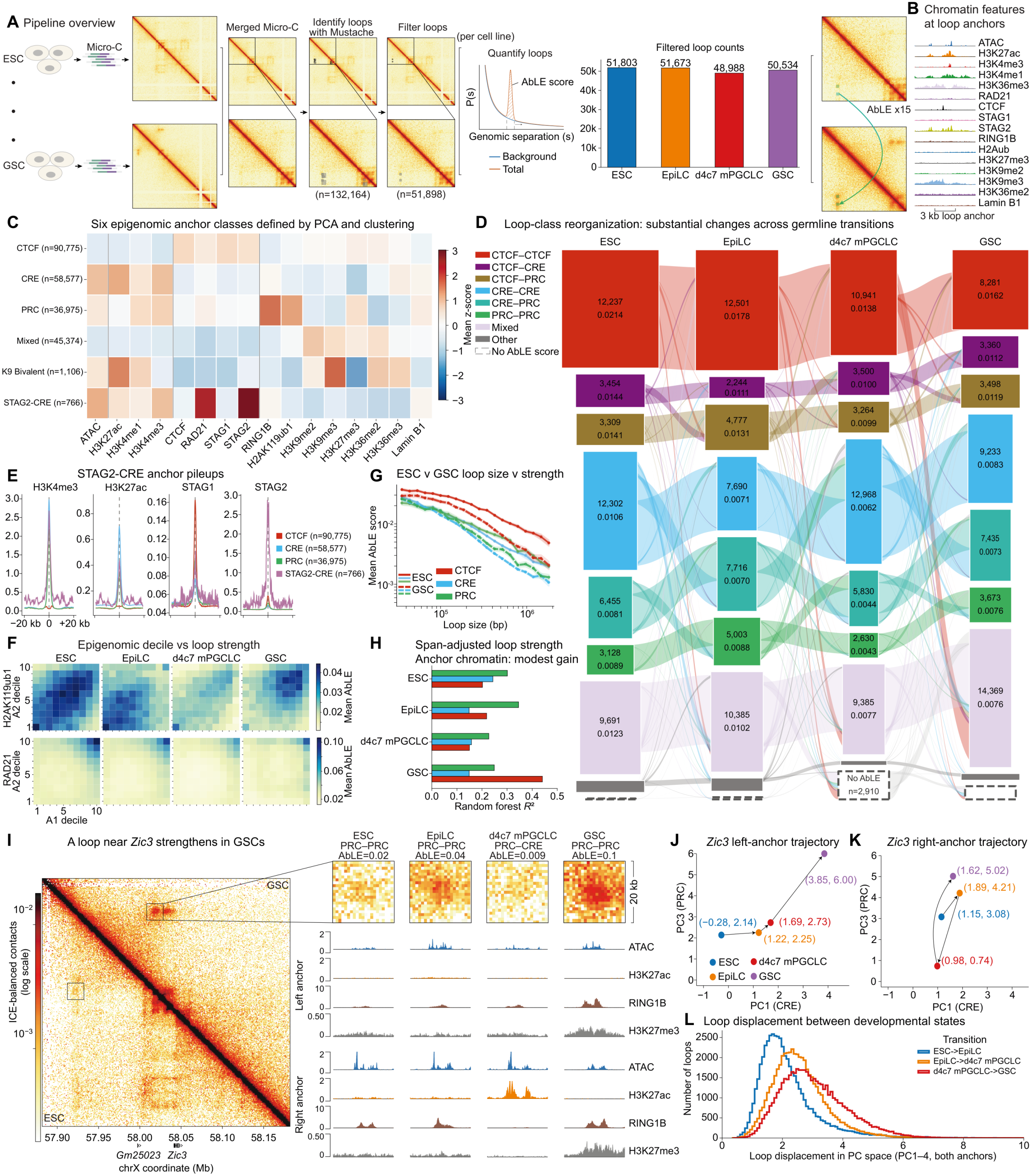
Epigenomic classification and extensive rewiring of chromatin loops during germ-cell development. **(A)** Overview of loop identification and quantification. Micro-C maps from the four germline states were merged, 132,164 candidate loops were called with Mustache, and filtering produced a shared set of 51,898 loops. Loops were quantified separately in each cell type using the AbLE score, which compares loop contact probability with a genomic-distance-matched background. Bars show the number of quantifiable loops in each cell type (51,803 in ESCs, 51,673 in EpiLCs, 48,988 in d4c7 mPGCLCs and 50,534 in GSCs). Right, schematic example of two loops differing 15-fold in AbLE score. **(B)** Extraction of epigenomic signals within 3-kb windows centered on loop anchors. 16 features were used: ATAC, H3K27ac, H3K4me3, H3K4me1, H3K36me3, RAD21, CTCF, STAG1, STAG2, RING1B, H2AK119ub1, H3K27me3, H3K9me2, H3K9me3, H3K36me2, and LaminB1. **(C)** Mean z-scored epigenomic profiles of the anchor classes defined by principal component analysis and Leiden clustering of the anchor-feature matrix. Numbers indicate anchors assigned to each class: CTCF (*n* = 90,775), CRE (*n* = 58,577), PRC (Polycomb; *n* = 36,975), mixed (*n* = 45,374), K9 bivalent (*n* = 1,106) and STAG2-CRE (*n* = 766). **(D)** Sankey diagram illustrating transitions between chromatin loop classes across ESCs, EpiLCs, d4c7 mPGCLCs and GSCs. Loop types are CTCF-CTCF, CTCF-CRE, CTCF-PRC, CRE-CRE, CRE-PRC, PRC-PRC, mixed and other; block height indicates loop count, and block width indicates mean AbLE. Numbers within blocks give loop count (top) and mean AbLE (bottom); dashed blocks indicate unavailable AbLE scores and have fixed widths. Ribbons track corresponding loops across developmental stages. **(E)** Aggregate H3K4me3, H3K27ac, STAG1 and STAG2 profiles (±20 kb) around anchors of the CTCF, CRE, PRC and STAG2-CRE loop classes. STAG2-CRE anchors show focal enrichment of H3K4me3 and STAG2. **(F)** Mean AbLE scores across pairwise combinations of signal deciles at the two loop anchors (A1 and A2) for H2AK119ub1 (top) and RAD21 (bottom), shown separately for each cell type. Heatmaps illustrate feature- and cell-type-dependent relationships between anchor signals and loop strength. Higher RAD21 enrichment is associated with stronger loops, whereas H2AK119ub1 shows no clear monotonic relationship. **(G)** Relationship between loop size and mean AbLE score for CTCF–CTCF, CRE–CRE and PRC–PRC loops in ESCs (solid lines) and GSCs (dashed lines). Shaded bands indicate mean ± s.e.m. across loops. **(H)** Performance (*R*^2^) of random forest (RF) models predicting loop strength within the CTCF, CRE and PRC loop classes in each cell type, after accounting for genomic separation. **(I)** Developmental rewiring at the *Gm25023*-*Zic3* region. The contact map (log10 ICE-balanced contacts, 1-kb bins) compares GSCs (upper-right triangle) and ESCs (lower-left triangle). The highlighted loop is shown across all four germline states, with loop-class assignments and AbLE scores above each pileup (ESC, PRC-PRC, 0.02; EpiLC, PRC-PRC, 0.04; d4c7 mPGCLC, PRC-CRE, 0.009; GSC, PRC-PRC, 0.1), together with ATAC, H3K27ac, RING1B and H3K27me3 profiles at the left and right anchors. **(J, K)** Trajectories of the left (J) and right (K) anchors of the example loop in (I) in PC1 (CRE)-PC3 (PRC) space across the four cell types. **(L)** Distribution of loop-anchor displacement, measured as the four-dimensional Euclidean distance in principal-component space (CTCF, CRE, PRC and laminar axes), for each consecutive developmental stage transition (ESC to EpiLC, EpiLC to d4c7 mPGCLC and d4c7 mPGCLC to GSC).

To characterize loop anchors, we quantified accessibility, histone marks and structural-protein occupancy within 3-kb windows using published epigenomic datasets.^26,27^ Principal component analysis and Leiden clustering resolved six interpretable anchor groups: CTCF-cohesin, CRE, Polycomb, mixed, K9-bivalent and STAG2-CRE, alongside small unclassified groups (Figures 2B and 2C).^33^ Marker-based annotations and aggregate epigenomic profiles supported these assignments (Figure S3C).

Pairing anchor assignments allowed us to track changes in loop class and strength across differentiation (Figure 2D). Among loops present throughout all four stages, only 41% remained unchanged. Prominent changes included a decline in CTCF-CTCF loops in GSCs and frequent transitions between Polycomb and CRE anchor states (Figure 2D). Less abundant anchor groups showed contrasting developmental behaviors: K9-bivalent anchors combined H3K9me2/3 and H3K36me2/3 with CRE-associated marks and frequently transitioned to or from CRE states, whereas STAG2-CRE anchors remained comparatively stable (Figures S3C, S4A and S4B). STAG2-CRE anchors were predominantly promoter-proximal and enriched for RAD21, STAG2 and active chromatin marks, with little CTCF or STAG1 (Figures 2C and 2E).

Epigenomic signals were informative for loop classification but less predictive of interaction strength. Higher RAD21 signal at loop anchors was associated with stronger loops despite a weak overall linear correlation, whereas H2AK119ub1 and H3K36me3 showed little correlation with loop strength (Figures 2F and S3D). CTCF-CTCF loops had the highest median AbLE scores, whereas Polycomb-Polycomb loops spanned the largest genomic distances (Figures S3E and S3F). Loop strength generally declined with increasing genomic separation, which was the strongest predictor among the features tested (Figures 2G and S3G). Random forest models explained approximately 63% of the variance in log-transformed AbLE scores when both epigenomic features and genomic separation were included, compared with 27% without genomic separation (Figures S3G and S3H). After accounting for genomic separation within each loop class and cell type, epigenomic features still explained 15–44% of the remaining variation in loop strength (Figure 2H). Ridge-regression coefficients highlighted the expected features for various loop classes, for example CRE-CRE loops in ESCs identified the importance of H3K27ac-associated features (Figure S3I).

The *Gm25023*-*Zic3* region highlights the epigenomic dynamics. Here, a weak Polycomb-Polycomb loop in ESCs and EpiLCs shifted to a CRE-Polycomb state in d4c7 mPGCLCs and became approximately 10-fold stronger in GSCs, where both anchors were again Polycomb-associated (Figure 2I). The anchor classified as CRE in d4c7 mPGCLCs showed increased H3K27me3 and reduced accessibility in GSCs, coinciding with reduced *Zic3* expression. Additional examples include strengthening of a CRE loop at *Higd1a* and loss of a CTCF-CTCF loop near *Kctd3* (Figures S4C and S4D). To globally analyze these dynamics, we quantified Euclidean distance displacements between adjacent cell types across the four-dimensional epigenomic feature space (Figures 2J–2L). We observed the smallest anchor displacements from ESCs to EpiLCs and the largest epigenomic anchor displacements from d4c7 mPGCLCs to GSCs (Figure 2L). Importantly, 4D epigenomic Euclidean distance captures changes in loop-anchor epigenomic identity beyond the discrete class transitions, revealing extensive remodeling of the chromatin environment at individual loop anchors.

Together, these analyses reveal extensive changes in loop strength and anchor epigenomic identity during germ-cell differentiation, uncover contrasting developmental stability among anchor classes, and establish genomic separation as the strongest predictor of interaction strength.

### Manta reproduces RCMC-like ultra-high-resolution contact maps genome-wide

Having analyzed looping dynamics in our raw ∼10B-contact Micro-C maps, we next sought to resolve finer-scale chromatin interactions genome-wide to investigate microcompartment reorganization during germ-cell differentiation. We achieved this using Manta, a machine-learning framework that learns to predict chromatin contact maps from genomic sequence using Micro-C data as training targets.^34^ Manta uses frozen sequence representations from MicroZoi, a pretrained Borzoi-like sequence encoder,^35^ with a contact-map prediction head trained on our ESC, EpiLC, PGCLC and GSC Micro-C datasets (Figures 3A and S5A). Once trained, the model predicts fine-scale contact maps at 1,024-bp resolution over genomic distances of up to ∼1 Mb, using sequence-derived representations and relative genomic position.

**Figure 3.**
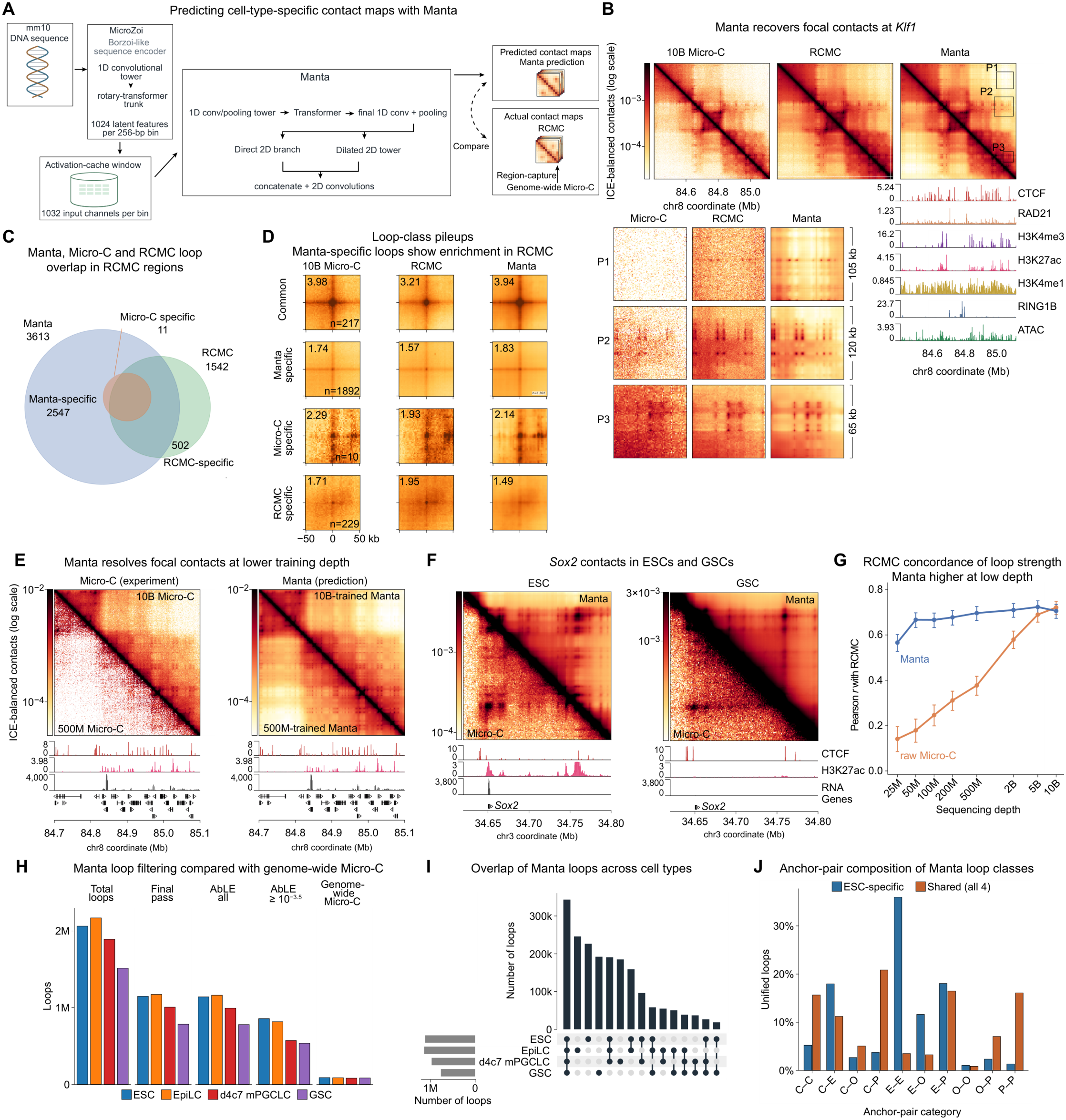
Manta reproduces RCMC-like ultra-high-resolution contact maps genome-wide. **(A)** Schematic of the Manta training and inference workflow. mm10 DNA sequence is encoded by MicroZoi, a Borzoi-like sequence encoder comprising a one-dimensional convolutional tower and a rotary-transformer trunk, yielding 1,024 latent features per 256-bp bin. Cached activations (1,032 input channels per bin) are supplied to the Manta contact-map head, which comprises a one-dimensional convolution/pooling tower, a transformer, and direct and dilated two-dimensional branches that are concatenated and passed through two-dimensional convolutions. The head is trained on observed Micro-C maps of ESCs, EpiLCs, d4c7 mPGCLCs and GSCs, and the resulting predicted contact maps are compared with RCMC and genome-wide Micro-C. **(B)** Contact maps of the *Klf1* region (chr8:84.40-85.12 Mb) generated from 10-billion-contact Micro-C, RCMC and Manta prediction, with ChIP-seq of CTCF, RAD21, H3K4me3, H3K27ac, H3K4me1, RING1B and ATAC-seq tracks. Boxes P1-P3 mark focal structures shown at higher magnification below for Micro-C, RCMC and Manta prediction. **(C)** Venn diagram of loops identified from Manta, raw Micro-C and RCMC in the benchmark region. 3,613 Manta loops, 1,542 RCMC loops, 2,547 Manta-specific loops, 502 RCMC-specific loops and 11 Micro-C-specific loops. **(D)** Observed-to-expected (O/E) pileups of common, Manta-specific, and Micro-C-specific loops defined by a pairwise comparison of Manta and genome-wide Micro-C, together with RCMC-specific loops defined by the three-way comparison in (C). Thus, the first three categories differ from the corresponding three-way categories in (C). Pileups include eligible loops spanning 100–900 kb, with n indicating the number of loops contributing to each pileup. Values at the top left indicate central enrichment. Manta-specific loops show focal enrichment in both genome-wide Micro-C and RCMC maps despite lacking a matched genome-wide Micro-C loop call; RCMC calling status was not used to define this category. **(E)** Manta denoising of lower-depth training input at the *Klf1* region (chr8:84.70-85.10 Mb). Left, measured Micro-C at 10 billion contacts (upper-right triangle) and 500 million contacts (lower-left triangle). Right, Manta predictions from models trained on 10-billion-contact (upper-right triangle) and 500-million-contact (lower-left triangle) inputs. CTCF, H3K27ac and RNA-seq tracks are shown below. Manta trained on 500 million contacts recapitulates fine-scale contact patterns comparable to those predicted using 10 billion contacts, despite a 20-fold reduction in training depth. **(F)** Cell-type-specific chromatin contacts at the *Sox2* locus (chr3:34.62-34.80 Mb) in ESCs and GSCs. Each composite map shows Manta predictions (upper-right triangle) and measured Micro-C (lower-left triangle), with CTCF, H3K27ac and RNA-seq tracks below. Manta recapitulates distinct contact patterns in ESCs and GSCs, with focal interactions more clearly resolved than in the corresponding experimental Micro-C maps. **(G)** Sequencing-depth dependence of loop-strength correlations with RCMC in ESCs. Pearson correlations were calculated for Manta-predicted (blue) and raw Micro-C (orange) loop strengths, quantified as summed observed/expected (O/E) signals and log_2_-transformed with a fixed pseudocount (c = 1.403). The same 1,606 loops were evaluated across all sequencing depths, retaining genuine zeros and excluding 47 ICE-invalid loops. Error bars indicate 95% confidence intervals from 10,000 region-stratified paired loop-bootstrap iterations across nine capture regions. Two-sided *P* values for the paired correlation differences were calculated using a null-centered bootstrap with Holm correction (adjusted *P* ≤ 8 × 10^−4^ for 25M-2B, *P* = 0.042 for 5B, and *P* = 0.252 for 10B). **(H)** Numbers of Manta loops retained through successive filtering stages (total loops, final pass, AbLE-quantified and AbLE ≥ 10^−3.5^) for each cell type, shown alongside loop counts called directly from the corresponding genome-wide raw Micro-C maps. **(I)** UpSet plot representation of shared and cell-type-specific Manta loop sets across ESCs, EpiLCs, d4c7 mPGCLCs and GSCs, revealing both conserved and cell-type-specific chromatin interactions. **(J)** Anchor-pair composition of a representative cell-type-specific loop set (ESC-specific loops) and loops shared by all four cell types, according to the classes of their two anchors (C, CTCF; E, enhancer; P, promoter; O, other). Values are percentages of unified loops. ESC-specific loops exhibit a higher proportion of enhancer-containing interactions than shared loops, suggesting preferential remodeling of regulatory contacts during germ-cell development.

To test the accuracy of Manta’s predictions, we compared to ground truth RCMC data (Table S2). At the *Klf1* locus in ESCs, Manta recovered focal loops that were clearly visible in RCMC but remained weak or unresolved even in the 10-billion-contact Micro-C map, recapitulating RCMC-like local structure from genome-wide data (Figure 3B). In the benchmark region, Manta recovered most loops called in raw Micro-C and resolved a substantially larger set of weak focal interactions (Figure 3C). Manta-specific loops showed center-enriched contact patterns in RCMC pileups and corresponding focal signals in zoomed RCMC maps, supporting the interpretation that improved resolution and signal-to-noise revealed loops that fell below detection in raw Micro-C rather than generating unsupported Manta-specific loops (Figures 3C and 3D).

To further validate Manta predictions using an independent dataset, we compared ESC loops identified by Manta with those from 54-billion-contact Micro-C, a pooled public mouse ESC Micro-C dataset containing approximately 54 billion contacts (Figure S6).^32^ Manta identified over 1M loops per cell type and recovered a substantial fraction of the loops identified in 54-billion-contact Micro-C (Figure S6A). Importantly, Manta-specific loops also showed focal enrichment in aggregate pileups of the 54-billion-contact Micro-C data, although weaker than shared loops (Figure S6B), suggesting that these interactions represent weak focal contacts that remain below conventional loop-calling thresholds even in ultra-deep Micro-C maps. Separately, Manta predictions showed stronger concordance with RCMC-derived ESC loop strengths than raw Micro-C at lower sequencing depth (Figure S6C). We next examined the composition of these loops and found that Manta-specific loops were enriched for enhancer-associated interactions, particularly E-P and E-other interactions, whereas shared loops contained a higher proportion of CTCF-CTCF and P-P interactions (Figure S6D). At individual Manta-specific loop positions, the 54-billion-contact Micro-C maps also showed greater focal enrichment than shifted controls (Figure S6E). Furthermore, Manta-specific loop anchors exhibited characteristic enrichment of epigenomic features corresponding to their promoter, enhancer and CTCF annotations, broadly resembling those of shared-loop anchors (Figure S6F). Together, these results provide independent support for the biological relevance of Manta-specific loops and suggest that Manta can recover weak regulatory interactions that escape detection by conventional loop calling, even in exceptionally deep Micro-C datasets.

To more quantitatively evaluate Manta’s predictions, we assessed its performance in two ways: (1) robustness to input sequencing depth and (2) preservation of cell-type-specific contacts (Figures 3E and 3F). For the depth comparison, we downsampled the 10B-contact Micro-C dataset to 5B, 2B, and 500M unique ligations and trained Manta independently on each dataset. We found that Manta trained on even 500M unique ligations still produced high-resolution maps comparable to those generated by Manta trained on the full 10B-contact dataset (Figure 3E; Figure S5A). Consistent with this, loop-strength correlations with RCMC remained consistently high for Manta, whereas correlations for the downsampled raw Micro-C data decreased in a depth-dependent manner (Figure 3G). Thus, by integrating Manta, as few as ∼500M unique Micro-C ligations are sufficient to reproduce genome-wide 3D maps with a high correlation (∼0.7) with deep RCMC data, thus democratizing ultra-deep 3D map generation by reducing the need for ultra-deep sequencing (Figures 3G and S6C). To assess whether Manta preserves cell-type-specific chromatin interactions, we compared predictions from models trained on the 10-billion-contact ESC and GSC Micro-C datasets. At the *Sox2* locus, Manta predictions recapitulated the distinct interaction patterns observed in each cell type, with focal contacts more clearly resolved than in the corresponding experimental Micro-C maps (Figure 3F). These results suggest that Manta captures cell-type-specific 3D genome organization learned from the training data, rather than indiscriminately predicting all potential interactions regardless of cell type.

Having validated the Manta-predicted maps, we next extended Mustache loop calling to EpiLCs, d4c7 mPGCLCs, and GSCs, identifying approximately an order of magnitude more loops than were called directly from the genome-wide Micro-C maps across the four germline cell types (Figure 3H). An intersection analysis identified broadly shared and cell-type-specific loop sets (Figure 3I), and loop composition differed between a representative cell-type-specific set (ESC-specific loops) and broadly shared loops, with a larger contribution of enhancer-containing classes in the cell-type-specific set (Figure 3J).

Thus, by integrating 3D genomics and machine learning we can reproduce the RCMC-resolution genome-wide 3D maps of cell differentiation for the first time, which now allows the study of microcompartment re-organization dynamics during differentiation.

### GELADA reveals dynamic microcompartment reorganization during germ-cell development

By achieving RCMC-resolution genome-wide, the Manta predicted maps provided an opportunity to analyze microcompartments systematically across cell differentiation for the first time. Microcompartments manifest as a “grid of dots” on contact maps (Figure 4A)^9,11,36,37^ and appear to form through affinity-mediated microcompartmentalization between CRE anchors, akin to block co-polymer microphase separation.^9,11^ However, because microcompartments are only fully resolvable at RCMC-resolution, it has remained unclear if microcompartments change during differentiation. Moreover, a computational method to call microcompartments has been lacking. We therefore developed Graph-based Election via Leiden Clustering and Degree Averaging (GELADA). GELADA converts loop anchors into graph nodes and pairs anchors connected by a loop with graph edges, partitions connected components by Leiden clustering^33^ and retains densely connected clusters according to their average degree (Figure 4A). This graph network representation captures the high connectivity of microcompartment anchors, which cannot be reduced to a single pairwise loop.

**Figure 4.**
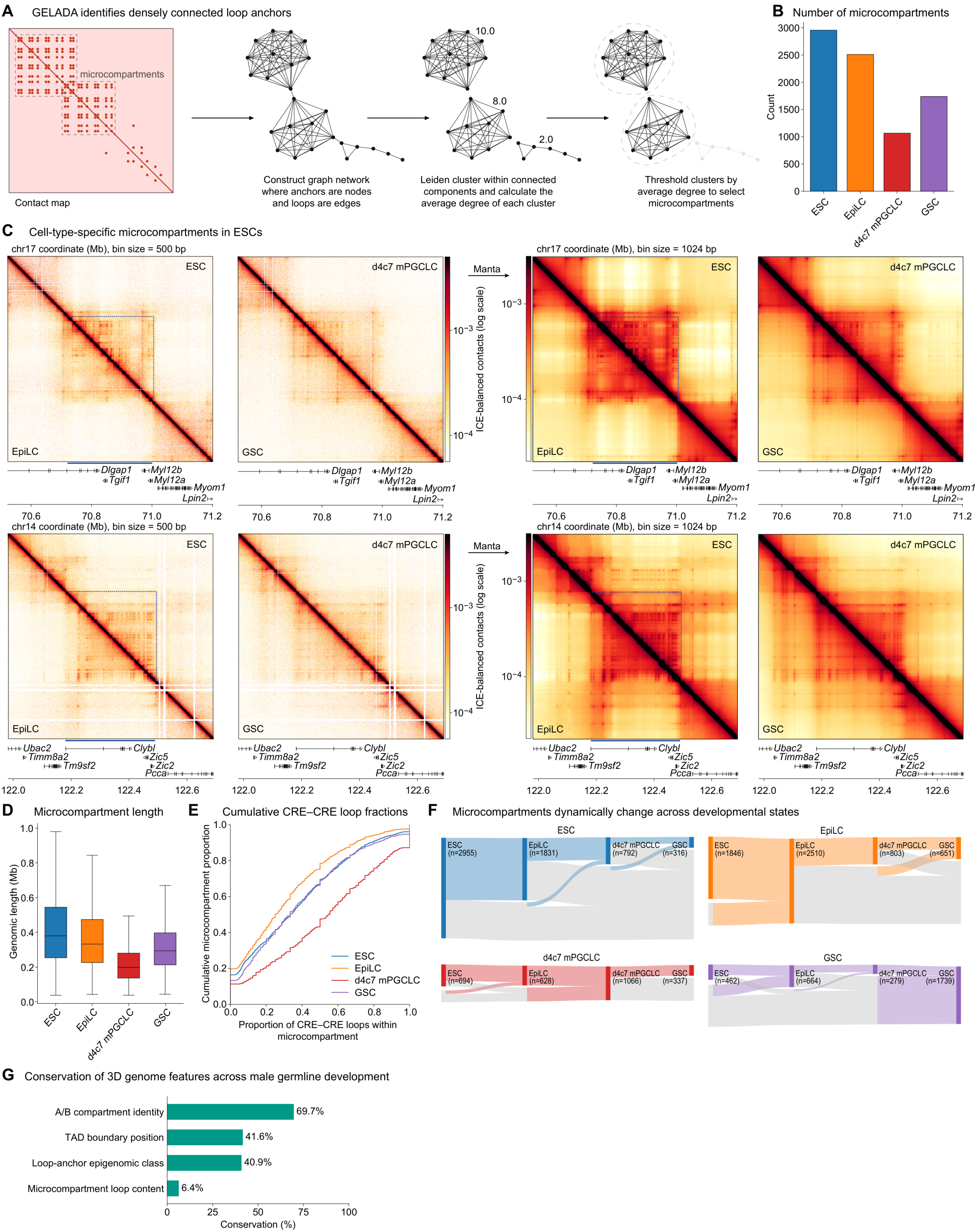
Dynamic remodeling of microcompartments during male germ-cell development. **(A)** Identification of microcompartments using Graph-based Election via Leiden Clustering And Degree Averaging (GELADA). Loop anchors are represented as nodes and loops as edges, Leiden clustering is applied within connected components, and densely connected clusters are retained as microcompartments according to their average degree. **(B)** Genome-wide number of microcompartments called by GELADA using Manta-map loops with AbLE scores >0.0035. Counts are 2,955 in ESCs, 2,510 in EpiLCs, 1,066 in d4c7 mPGCLCs and 1,739 in GSCs, revealing a marked reduction during epigenetic reprogramming followed by a partial increase in GSCs. **(C)** Examples of cell-type-specific microcompartments at the *Dlgap1*-*Tgif1*-*Myl12a/b* (chr17) and *Clybl*-*Zic5*-*Zic2* (chr14) loci. Combined maps show ESCs (upper-right triangle) and EpiLCs (lower-left triangle), or d4c7 mPGCLCs (upper-right) and GSCs (lower-left); raw ultra-deep Micro-C (500-bp bins, left) is compared with Manta-derived contact architecture (1,024-bp bins, right). **(D)** Distribution of microcompartment genomic lengths in each cell type. Microcompartments are largest in ESCs and EpiLCs, smallest in d4c7 mPGCLCs and intermediate in GSCs. **(E)** Cumulative distributions of the fraction of loops connecting two CRE anchors within each microcompartment. Despite having fewer and smaller microcompartments, d4c7 mPGCLCs exhibit the highest proportion of CRE-CRE interactions. **(F)** Sankey diagrams illustrating the developmental conservation of microcompartments. Each diagram tracks microcompartments identified in the indicated starting cell type and shows their conservation across the other germline states. Node counts indicate retention relative to the indicated reference cell type, whereas ribbons connect presence states between adjacent columns and do not represent cumulative retention. Conservation across all four states is summarized in (G). Microcompartments were considered shared when the Jaccard index of their constituent loop sets was ≥0.5, with loops considered overlapping when their anchors were within 4 kb. Only a small fraction of microcompartments are conserved from ESCs to GSCs, highlighting extensive cell-type-specific remodeling. **(G)** Conservation of A/B compartments (69.7%), TAD boundaries (41.6%), loop-anchor epigenomic classes (40.9%) and microcompartment loop content (6.4%) across the four germline cell types.

GELADA revealed microcompartments to be highly dynamic across differentiation (Figure 4B). For example, GELADA identified clear cell-type-specific microcompartments at the *Dlgap1*-*Tgif1*-*Myl12a/b* and *Clybl*-*Zic5*-*Zic2* loci, and the same developmental differences were apparent in both raw ultra-deep Micro-C and Manta-derived maps (Figure 4C). At the AbLE threshold used for the main analysis (>0.0035; Figures S7A–S7C) and an average degree threshold of greater than two (Figure S7D), GELADA identified 2,955 microcompartments in ESCs, 2,510 in EpiLCs, 1,066 in d4c7 mPGCLCs and 1,739 in GSCs (Figure 4B). Microcompartment span, defined as the distance between the outermost anchors, followed a similar pattern: d4c7 mPGCLCs contained the smallest microcompartments, ESCs and EpiLCs contained larger structures, and GSCs showed an intermediate distribution (Figure 4D; Figure S7C). The reduced number and span of microcompartments in d4c7 mPGCLCs may be associated with the strengthened insulation previously observed after epigenetic reprogramming.^26,27^ Despite their smaller number and size, d4c7 mPGCLC microcompartments showed the highest proportion of CRE-CRE loops (Figure 4E). This finding is consistent with the abundance of enhancer-like open sites and broad H3K4me1 domains in d4c7 mPGCLCs.^26^ Together, these observations suggest that microcompartment dynamics may reflect a balance between affinity-based coalescence of active regulatory elements and the constraints imposed by CTCF/cohesin-mediated insulation.

To analyze cell-type specificity of microcompartments, we defined microcompartments as shared between two cell types if the Jaccard index of contained loops was greater than or equal to 0.5, with loops considered intersecting if their anchors lie within 4 kb of each other on both sides. Using this criterion, only ∼11% of ESC microcompartments were retained in GSCs. Most microcompartments showed high cell-type specificity (Figure 4F). Their substantial re-expansion in GSCs with GSC-specific microcompartments coincides with insulation erasure and includes numerous GSC-specific structures, indicating that this increase is not simply a reversal of the d4c7 mPGCLC state (Figures 4F and S7E). Generally, the less lineage-restricted ESC and EpiLC states contained more microcompartments than the more developmentally restricted germ-cell states, potentially reflecting a broader repertoire of regulatory interactions and greater regulatory plasticity early in development. However, the substantial number of GSC-specific microcompartments indicates that differentiation does not simply eliminate microcompartments; it also generates cell-type-specific microcompartments composed of newly configured regulatory interactions. Finally, comparing microcompartments with other major 3D genome structures, including compartments, TADs, and loops, we note that microcompartments showed particularly extensive cell-type-specific rewiring: only 6.4% were retained across all four germline states (Figures 2D, 4F and 4G).

### Integrated single-cell and high-resolution 3D genomics identify developmental enhancers and reveal distinct regulatory functions within microcompartments

Building on our analysis of 3D genome dynamics, we next investigated how chromatin interactions and enhancer activity are associated with gene expression during germ-cell differentiation. Quantitatively connecting enhancers to target genes remains a major unsolved challenge in gene regulation.^38^ Achieving this is necessary to connect disease-associated genetic variants with target genes. Progress has come from the Activity-by-Contact (ABC) framework, which combines enhancer activity with spatial proximity,^39^ and more recent models such as ENCODE-rE2G have incorporated additional genomic and regulatory features to improve enhancer-gene prediction.^40^ In parallel, based on the core idea that cognate enhancer-promoter pairs are more likely to be simultaneously accessible in single cells, single-cell approaches have used variation in chromatin accessibility and gene expression to infer regulatory links, including Cicero, ArchR, SCENT and SCARlink.^41–44^ Most recently, scE2G integrated single-cell regulatory information with spatial proximity estimated from enhancer-promoter distance and achieved state-of-the-art enhancer-gene prediction.^45^

However, most enhancer-gene mapping approaches aim to identify which genes an enhancer regulates, rather than how strongly their expression depends on it. Some genes are highly dependent on individual enhancers, whereas others maintain relatively robust expression even after enhancer deletion. Moreover, even for the same gene, deleting different enhancers may reduce its expression by 10% or 90%, reflecting substantial variation in the contributions of individual enhancers. Thus, quantitatively predicting enhancer dependence remains particularly challenging. Most large-scale perturbation benchmarks rely on CRISPRi,^39,46^ which often produces partial and variable repression^47^ and is therefore less suitable for modeling the effects of complete enhancer loss, while systematic enhancer-knockout datasets remain limited.^48^ In addition, spatial information in current models is generally estimated from genomic distance or conventional Hi-C, whose local depth and resolution can be insufficient to resolve fine-scale enhancer-promoter contacts.

To address these challenges, we pursued four sequential steps: (1) establish and validate a single-cell multiome atlas (RNA and ATAC) of germ-cell development; (2) integrate our ultra-deep Micro-C maps with scE2G to incorporate measured enhancer-promoter contacts to overcome the limited resolution of conventional spatial contact; (3) nominate and genetically test regulatory elements through a systematic panel of complete CRISPR-mediated deletions, avoiding partial and variable CRISPRi-mediated repression; and (4) use the resulting perturbation collection for systematic quantitative modeling of regulatory-element dependence (Figure 5A).

**Figure 5.**
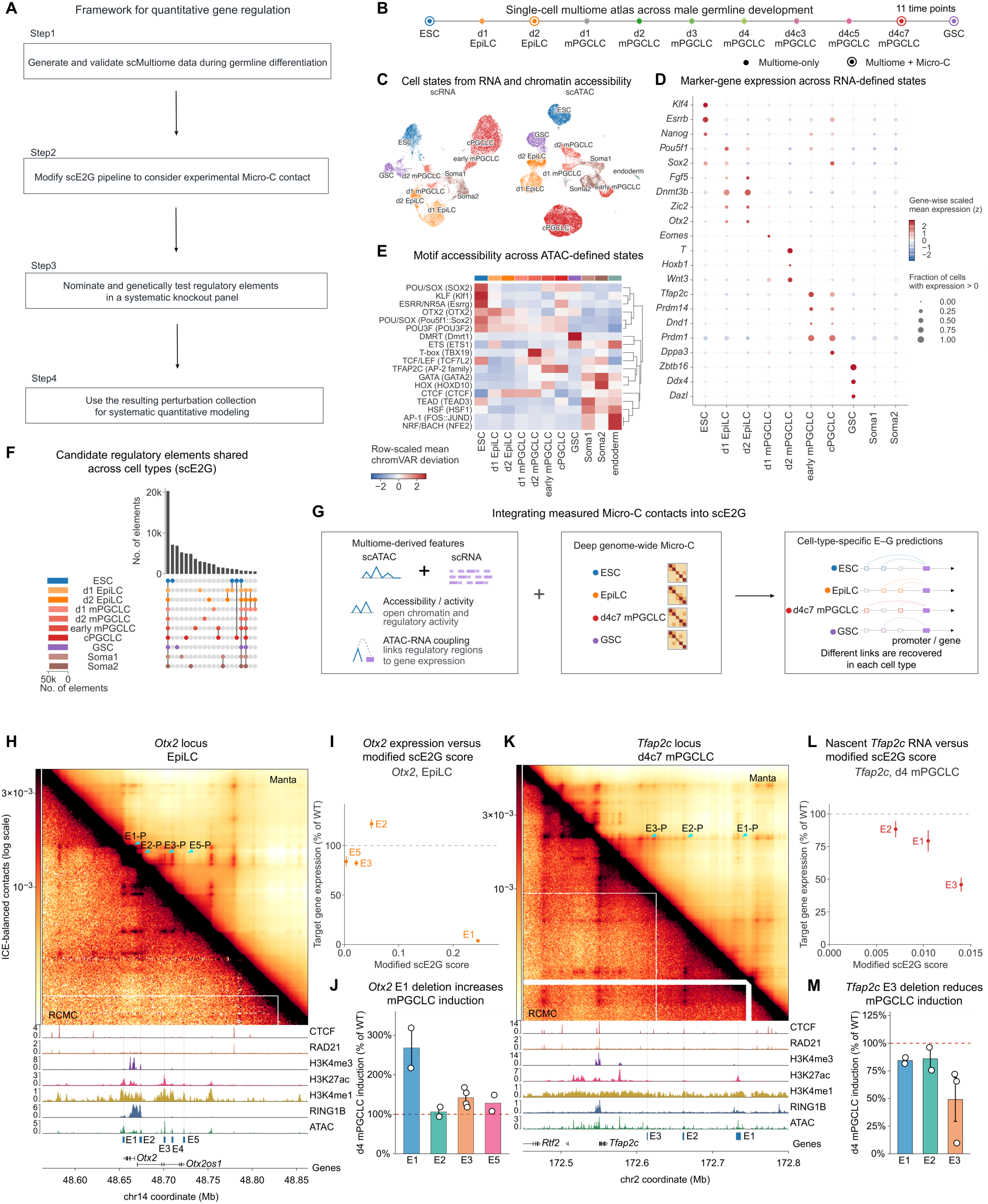
Single-cell multiome and ultra-high-resolution 3D contacts identify developmentally functional regulatory elements. **(A)** Four-step framework for quantitative analysis of gene regulation: (1) generation and validation of scMultiome data during germline differentiation; (2) modification of the scE2G pipeline to incorporate experimental Micro-C contacts; (3) nomination and genetic testing of regulatory elements in a systematic knockout panel; and (4) use of the resulting perturbation collection for systematic quantitative modeling. **(B)** Schematic overview of the experimental design for paired single-cell RNA-seq and ATAC-seq (scMultiome) profiling across 11 time points during germ-cell development, including ESCs, EpiLC induction (d1 and d2 EpiLCs), mPGCLC specification (d1-d4 mPGCLCs), extended mPGCLC culture (d4c3, d4c5 and d4c7 mPGCLCs) and GSCs. Symbols distinguish samples profiled by scMultiome alone from the four cell types with matched Micro-C contact maps. **(C)** UMAP representations of paired scRNA-seq and scATAC-seq profiles obtained by scMultiome, colored by annotated developmental cell type. Clustering also identified somatic-like (Soma1 and Soma2) and endoderm-like (ATAC-only) populations, which are not separate time points in B. **(D)** Expression of 21 representative marker genes across annotated scRNA-seq cell types. Color denotes gene-wise scaled mean expression (z-score) and dot size the fraction of cells with expression >0. **(E)** Mean chromVAR motif-deviation scores for selected transcription-factor motifs across annotated scATAC-seq cell types. For visualization, mean scores were z-scored across cell types separately for each motif (row-wise z-score). **(F)** UpSet plot showing shared and cell-type-specific candidate regulatory elements identified by conventional scE2G across the annotated scMultiome atlas. Vertical bars indicate the number of candidate elements in each intersection, with filled circles denoting the contributing cell types. Horizontal bars indicate the total number of candidate elements identified in each cell type. The 20 largest intersections among the ten displayed cell-type groups are shown. **(G)** Modified scE2G workflow integrating multiome-derived ATAC-RNA coupling with deep genome-wide Micro-C measured in the matching cell type for ESCs, EpiLCs, d4c7 mPGCLCs and GSCs. The resulting Micro-C-integrated framework generates cell-type-specific enhancer-gene predictions. **(H)** Manta-predicted (upper-right triangle) and RCMC (lower-left triangle) contact maps at the *Otx2* locus in EpiLCs. Cyan arrowheads highlight candidate enhancer-promoter (E-P) interactions between Otx2 and elements E1, E2, E3 and E5 tested functionally in I and J. E4, an ncRNA-promoter-associated candidate element, is also shown but was excluded from functional analyses because only a mixed deletion clone was obtained. Tracks below show CTCF, RAD21, H3K4me3, H3K27ac, H3K4me1, RING1B and ATAC-seq signals. **(I)** Relationship between Micro-C-integrated scE2G scores and *Otx2* expression following deletion of individual regulatory elements in EpiLCs, expressed as a percentage of wild type. Points represent means across biological replicates, with error bars indicating s.e.m. Higher-scoring elements generally show larger effects on *Otx2* expression, with E1 deletion reducing expression to approximately 4% of wild type. **(J)** mPGCLC induction efficiency on day 4 following deletion of *Otx2* regulatory elements E1, E2, E3 or E5, normalized to wild-type controls. Points represent individual measurements, bars indicate mean ± s.e.m., and the dashed line marks the wild-type level. E1 deletion increases mPGCLC induction to approximately 270% of wild type. **(K)** Manta-predicted (upper-right triangle) and RCMC (lower-left triangle) contact maps at the *Tfap2c* locus (chr2:172.4-172.8 Mb) in d4c7 mPGCLCs. Candidate regulatory elements E1, E2 and E3 selected for functional validation are indicated, together with matched epigenomic tracks. **(L)** Relationship between Micro-C-integrated scE2G scores and *Tfap2c* nascent transcription following deletion of individual regulatory elements in day-4 mPGCLCs, expressed as a percentage of wild type. Points represent means across two biological replicates per element (one per independent clone), with error bars indicating s.e.m. Higher-scoring elements generally show larger effects on *Tfap2c* transcription, with E3 deletion producing the largest reduction. Nascent *Tfap2c* RNA was measured in BV-positive day-4 mPGCLCs using intron-targeting RT-qPCR; predictor scores were derived from cultured-mPGCLC multiome profiles and the d4c7 mPGCLC Micro-C map. **(M)** mPGCLC induction efficiency on day 4 following deletion of *Tfap2c* regulatory elements E1, E2 or E3, normalized to wild-type controls. Points represent individual measurements, bars indicate mean ± s.e.m., and the dashed line marks the wild-type level. E3 deletion reduces mPGCLC induction to approximately 50% of wild type.

As a first step, we generated a single-cell multiome atlas of male germ-cell differentiation, jointly measuring gene expression and chromatin accessibility at 11 time points (Figure 5B). Multiple orthogonal analyses supported the quality and biological fidelity of the atlas (Figures 5C–5E and S8A–S8B). scRNA- and scATAC-based cell-type assignments were highly concordant, and marker expression recovered expected stage-specific programs, including *Dnmt3b* in EpiLCs, *Prdm1/Prdm14/Tfap2c* in PGCLCs and *Zbtb16/Dazl* in GSCs (Figures 5C, 5D and S8A). Chromatin accessibility profiles also showed cell-type-specific patterns (Figure S8B). Somatic-like lineages also separated clearly from the germ-cell trajectory (Figure 5C). Independently, chromVAR analysis^49^ recovered expected stage-specific transcription-factor programs, including ESRR/KLF in ESCs and OTX2 in EpiLCs,^50^ TFAP2C in PGCLCs,^51^ and DMRT in GSCs (Figure 5E).^52^ In addition, T-box and TCF/LEF motif-associated accessibility was elevated in day-2 mPGCLCs, consistent with the previously reported WNT–T (Brachyury) regulatory program during early germ-cell specification (Figure 5E).^53,54^ Using this validated atlas, we applied the conventional scE2G framework to predict enhancer-gene links and quantified the number of candidate enhancers identified in each cell type (Figure 5F).

As a second step, to incorporate measured rather than distance-estimated spatial proximity, we replaced the contact term with our corresponding ultra-deep genome-wide Micro-C maps in ESCs, EpiLCs, d4c7 mPGCLCs and GSCs, thereby generating a Micro-C-integrated regulatory score (modified scE2G score) (Figures 5A and 5G).

As a third step, we systematically tested nominated regulatory elements by complete CRISPR-mediated deletion (Figure 5A). Guided by modified scE2G scores, Manta and RCMC contact maps, and epigenomic profiles, we generated 19 regulatory-element deletions, yielding 42 independently derived knockout clones, and incorporated three previously published *Prdm14* deletion conditions, resulting in 22 deletion conditions for functional analysis (Table S3). We used this perturbation panel to address two complementary biological questions: (1) whether enhancers of key germ-cell regulators quantitatively control germ-cell specification, and (2) how regulatory elements within microcompartments contribute to gene expression.

We began by asking whether enhancers of key germ-cell regulators could quantitatively tune differentiation. We selected *Otx2* and *Tfap2c* as hypothesis-driven loci because their opposing roles in PGC specification allowed us to predict the direction of the differentiation phenotype following reduced expression: *Otx2* restricts PGC fate,^55^ whereas *Tfap2c* is critical for specification.^51^ At *Otx2*, deletion of E1 strongly reduced expression by ∼96% relative to WT in EpiLCs and increased PGCLC induction to approximately 270% of WT (Figures 5H–5J). At *Tfap2c*, deletion of E3 reduced nascent transcription in d4 mPGCLCs and PGCLC induction to approximately 50% of WT (Figures 5K–5M). At both loci, enhancers with higher modified scE2G scores generally showed larger reductions in target-gene expression upon deletion (Figures 5I and 5L), suggesting that Micro-C-integrated enhancer-gene predictions capture quantitative differences in enhancer dependence. These changes in gene expression were accompanied by corresponding changes in PGCLC induction, consistent with the opposing roles of *Otx2* and *Tfap2c* in germ-cell specification. Together, these experiments identify functionally important enhancers that regulate developmental gene expression and germ-cell differentiation.

Given the extensive reorganization of microcompartments during germ-cell differentiation, we next asked how regulatory elements within these structures contribute to gene expression and whether their effects differ between P-P- and E-P-dominant microcompartments.^9^ To this end, among the 22 regulatory-element deletions described above, we focused on those targeting the P-P-dominant *Klf1* and E-P-dominant *Tgif1* microcompartments and examined their effects on nearby gene expression (Figures S9A–S9E). In the *Klf1* region, deletions produced modest transcriptional effects that were weakly associated with modified scE2G scores (Figures S9A–S9C), suggesting that promoter anchors within this P-P-dominant microcompartment provide modest regulatory input to nearby genes. By contrast, the E-P-dominant *Tgif1* microcompartment was prominent in ESCs but attenuated in EpiLCs, and its regulatory elements showed correspondingly stronger effects in ESCs (Figures S9D and S9E). Taken together, this suggests that within CRE-rich microcompartments, perturbing enhancers may more strongly affect transcription than perturbing promoters.

Together, our Micro-C-integrated scE2G framework nominated developmentally important regulatory elements that were functionally validated by genetic perturbation. These perturbations showed that enhancer-mediated changes in key germline regulators can quantitatively tune germ-cell differentiation and revealed distinct regulatory properties of P-P- and E-P-dominant microcompartments.

### Quantitative enhancer dependence reflects relative enhancer contribution and promoter state

As a fourth and final step, we used the knockout collection described above, comprising 22 regulatory-element deletions and 98 regulatory-element-gene pairs (40 enhancer-gene and 58 promoter-gene pairs) involving 24 target genes, for a comprehensive quantitative analysis of regulatory-element dependence (Figure 6A; Table S3, S5). Rather than simply extending the modified scE2G framework, we systematically evaluated contact strength, regulatory-element activity, ABC-style per-gene normalization, and target-promoter state to improve quantitative prediction of deletion effects and identify additional factors underlying enhancer dependence (Figures S10A–S10D).

**Figure 6.**
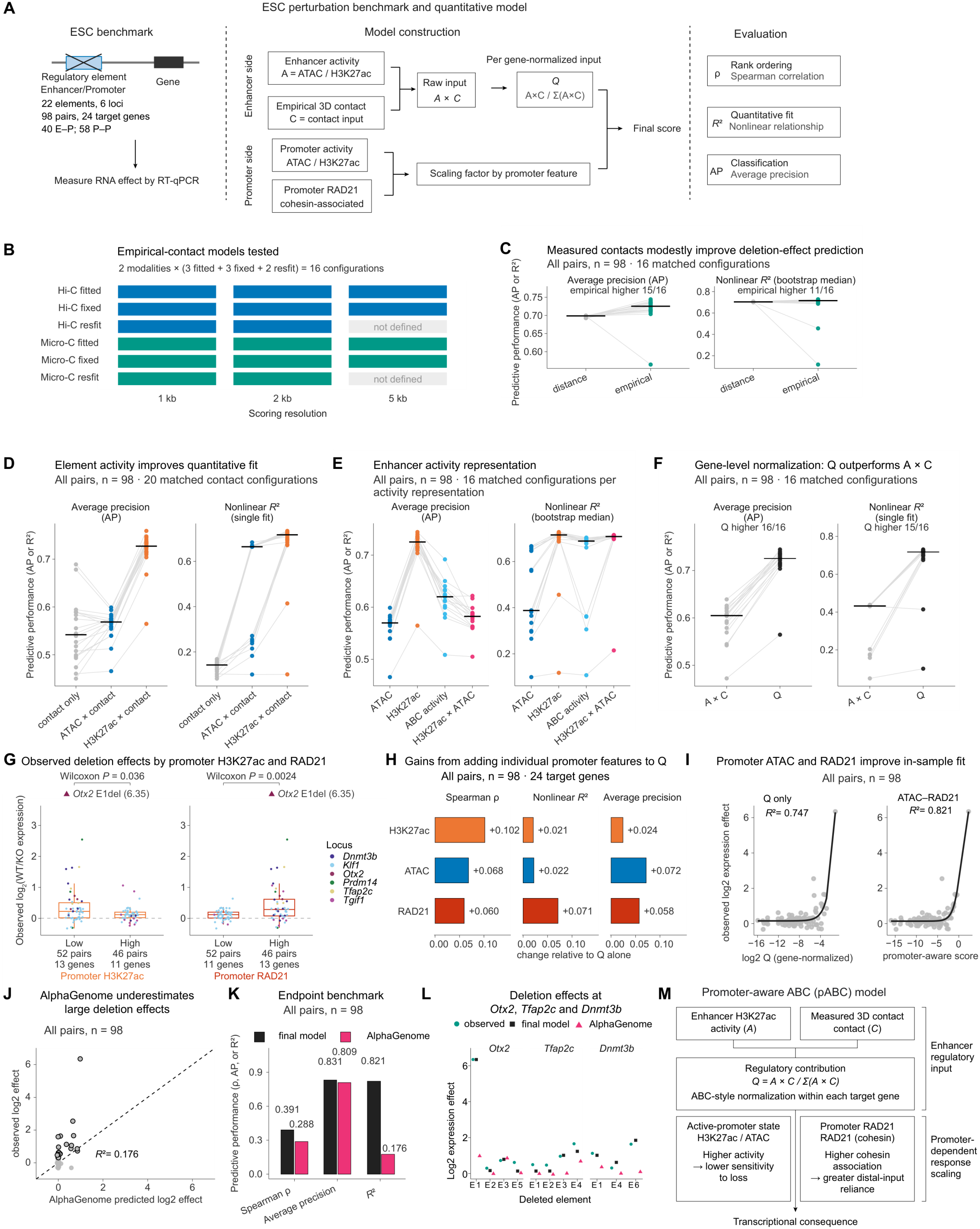
Promoter state and relative regulatory input predict enhancer dependence. **(A)** ESC perturbation benchmark and quantitative modeling framework. 22 regulatory-element deletion constructs across six loci yielded 98 perturbation-gene pairs involving 24 target genes, including 40 enhancer-element-gene pairs (E-P subset) and 58 promoter-element-gene pairs. Transcriptional effects were measured by RT-qPCR. The model combines regulatory-element activity (*A*) and empirical 3D contact (*C*) into an activity-by-contact score (*A × C*), which is normalized within each target gene to estimate the element’s relative regulatory contribution (*Q*). Promoter features provide an additional term to account for differences in regulatory-element dependence among target genes. Model performance was evaluated using Spearman correlation, nonlinear *R*^2^ and Average Precision, measuring ranking, quantitative fit and classification, respectively. **(B)** Empirical-contact configurations tested in the prediction framework. Sixteen predefined configurations combine Hi-C or Micro-C with fitted, fixed or resolution-specific (resfit) distance-decay representations at different resolutions, following ABC/ENCODE-rE2G-style normalization (Methods). Each tile represents one configuration. The greyed-out 5-kb resfit configuration was excluded because it is equivalent to fitted 5 kb. **(C)** Contribution of empirical 3D contact beyond genomic distance. Distance-based expected contact was compared with empirical contact across 16 matched configurations using all 98 perturbation-gene pairs. Empirical contact improved Average Precision in 15 of 16 configurations (median ΔAP = +0.029), Spearman correlation in 12 of 16 (median Δ*ρ* = +0.011), and nonlinear *R*^2^ in 11 of 16, indicating modest gains beyond distance alone. Each point represents one configuration, gray lines connect matched configurations and black bars indicate medians. Nonlinear *R*^2^ values are medians of bootstrap refits. **(D)** Contribution of regulatory-element activity beyond contact alone. Contact-only scores were compared with ATAC- or H3K27ac-weighted contact scores across 20 matched configurations, including the 16 configurations in Figure 6B and four additional configurations using directly measured contact values (mcool). Incorporating activity improved nonlinear *R*^2^, while H3K27ac-weighted contact also improved Average Precision, indicating that regulatory-element activity provides information beyond spatial contact alone. Points, lines and bars are as in (C). Nonlinear *R*^2^ is calculated from a single in-sample fit. **(E)** Comparison of regulatory-element activity measures. ATAC, H3K27ac, the ABC-style geometric mean √(H3K27ac × ATAC), and the untransformed H3K27ac × ATAC product were compared across 16 matched configurations per representation. H3K27ac provided the highest Average Precision and nonlinear *R*^2^ among the tested activity measures. Points, lines and bars are as in (C). Nonlinear *R*^2^ values are medians of bootstrap refits. **(F)** Relative regulatory contribution improves prediction of deletion effects. The unnormalized activity-by-contact input (A × C) was compared with the gene-normalized score Q, calculated by dividing each element’s input by the total input across the target gene’s full candidate-element set. Normalization improved both Average Precision and Spearman correlation in all 16 matched configurations (median ΔAP = +0.124 and median Δρ = +0.075), and nonlinear *R*^2^ in 15 of 16, showing that an element’s contribution relative to other regulatory inputs better explains its deletion effect than absolute activity-by-contact input alone. Points, lines and bars are as in (C). Nonlinear *R*^2^ is calculated from a single in-sample fit. **(G)** Observed log_2_(WT/KO expression) after regulatory-element deletion, grouped by low or high H3K27ac (left) or RAD21 (right) at target promoters. The numbers of perturbation-gene pairs and target genes are indicated below each group; Wilcoxon *P* values are shown above. The off-scale *Otx2* E1 deletion (6.35) is marked separately. **(H)** Contribution of target-promoter features beyond relative regulatory input. Bars show changes in Spearman *ρ*, nonlinear *R*^2^ and Average Precision relative to Q alone after incorporating promoter H3K27ac, ATAC or RAD21 (98 pairs across 24 target genes). H3K27ac produced the largest improvement in rank correlation (+0.102), ATAC in classification (+0.072 Average Precision), and RAD21 in quantitative fit (+0.071 nonlinear *R*^2^), indicating that different promoter features capture complementary aspects of regulatory-element dependence. **(I)** Improved quantitative fit after incorporating promoter state. The Q-only model was compared with the final promoter-aware model combining Q, promoter ATAC and promoter RAD21. Points represent individual perturbation-gene pairs, and black curves show the fitted relationships between model scores and observed log_2_ expression effects. Incorporating promoter features increased the in-sample *R*^2^ from 0.747 to 0.821. The two panels share the observed-effect axis but use different model-score axes. **(J)** Zero-shot prediction of regulatory-element deletion effects by AlphaGenome. AlphaGenome-predicted log_2_ expression effects, obtained without task-specific fine-tuning or recalibration, were compared directly with experimentally observed effects across all 98 perturbation-gene pairs (*R*^2^ = 0.176). Each point represents one perturbation-gene pair; black-outlined points mark the 25 perturbation–gene pairs in the highest quartile of observed effects, and the dashed line indicates the line of identity. AlphaGenome predictions show substantial compression toward zero, particularly for the largest observed effects. **(K)** Comparison of model performance across ranking, classification and quantitative effect-size prediction. Spearman *ρ*, Average Precision and *R*^2^ were compared between the final promoter-aware model (0.391, 0.831 and 0.821, respectively) and AlphaGenome (0.288, 0.809 and 0.176). The largest difference was in quantitative fit, highlighting the distinction between identifying functional regulatory interactions and predicting the magnitude of their transcriptional effects. The promoter-aware model was evaluated within the benchmark used for fitting, rather than on independent held-out genes. **(L)** Observed and predicted perturbation effects at representative loci. 11 perturbation-gene pairs involving *Otx2, Tfap2c* and *Dnmt3b* are shown. Points represent observed effects, predictions from the final promoter-aware model and AlphaGenome predictions on a shared y axis, with fixed horizontal offsets for visualization. The promoter-aware model more closely reproduced observed effect magnitudes, whereas AlphaGenome predictions remained compressed toward zero, particularly for the largest *Otx2* and *Dnmt3b* responses. **(M)** Conceptual promoter-aware ABC (pABC) model for quantitative regulatory-element dependence. Enhancer H3K27ac activity and measured 3D contact define an element’s relative regulatory contribution (Q) through ABC-style normalization within each target gene. Higher promoter activity, reflected by H3K27ac and chromatin accessibility, is associated with reduced sensitivity to loss of an individual regulatory element, whereas higher promoter RAD21 is associated with greater dependence on distal regulatory input. Together, relative regulatory input and promoter-dependent response scaling explain variation in transcriptional responses to regulatory-element loss. The final fitted model incorporates promoter ATAC and RAD21 as promoter-side features.

For the contact term, we compared 16 pre-specified Hi-C and Micro-C configurations spanning different resolutions and normalization schemes (Figure 6B). Relative to distance-estimated contact, measured contact generally improved classification and quantitative fit, but the gains were modest (Figure 6C). Differences across resolutions and normalization methods were also modest overall (Figures S10E-S10G). Comparisons of Hi-C, Micro-C, RCMC and Manta likewise showed no contact source universally outperforming across all metrics, though Micro-C and RCMC slightly outperformed Hi-C when averaging all the metrics (Figure S10H).

Weighting contact by regulatory-element activity improved both classification and quantitative fit, with H3K27ac performing best among the tested activity measures (Figures 6D and 6E). ABC-style gene normalization^39^ provided a larger gain: we divided each element’s ABC input by the total input from all candidate elements assigned to the same gene (Figure 6F). The resulting score, Q, represents the element’s predicted share of that gene’s regulatory input. The enhancer-promoter subset showed the same trends (Figures S10A–S10D). Thus, deletion effects were better explained by an element’s contribution relative to the gene’s other regulatory inputs than by its activity and contact alone.

Motivated by recent studies showing that promoter sequence and promoter-proximal regions influence responsiveness to distal enhancers^56–59^ and cohesin is particularly important for long-range enhancer-mediated transcription,^60^ we next hypothesized that promoter chromatin state and cohesin occupancy could improve quantitative prediction of transcriptional responses to regulatory-element deletion. Specifically, an implicit assumption of the ABC model is that a promoter’s expression is entirely attributable to distal enhancers, which we relaxed by assuming that some expression may be driven by the promoter itself. We therefore extended the ABC framework to incorporate target-promoter features, which we refer to as promoter-aware ABC (pABC) models. As hypothesized, incorporating promoter H3K27ac, ATAC accessibility, and RAD21 occupancy improved different aspects of model performance beyond Q (Figures 6G, 6H and S11A–S11C). In the fitted models, higher promoter H3K27ac or accessibility corresponded to smaller deletion effects, whereas higher promoter RAD21 corresponded to larger effects (Figure S11D). We interpret this pattern to mean that strongly active promoters can largely sustain transcription on their own and thus show limited dependence on distal enhancers. In contrast, promoters with low accessibility and H3K27ac appear more dependent on enhancers. Furthermore, promoters with more cohesin-enrichment also rely more heavily on distal enhancer input, consistent with previous findings that cohesin preferentially supports long-range enhancer-mediated transcription.^60–65^ Among the pABC models tested, RAD21 alone captured much of the improvement with fewer parameters, whereas the combination of promoter ATAC and RAD21 achieved the best overall in-sample performance (Figure S11C). We therefore used the ATAC-RAD21 combination as our final model for subsequent analyses, which increased the in-sample *R*^2^ from 0.75 to 0.82 and reduced prediction error for most target genes (Figures 6I and S11E). To assess predictive robustness, we performed an exploratory leave-one-gene-out analysis across 23 genes (94 perturbation-gene pairs), retaining *Otx2* in the training set for model calibration. In this analysis, incorporating promoter RAD21 improved prediction of deletion effects compared with Q alone (*R*^2^ = 0.154 to 0.429; mean absolute error (MAE) = 0.244 to 0.193), whereas adding promoter ATAC did not further improve performance. These results indicate that promoter RAD21 captures much of the predictive contribution of promoter state under this calibration scheme, while the combined ATAC-RAD21 model provides the best in-sample fit.

To benchmark the performance of pABC, we evaluated how well the sequence-based model AlphaGenome^66^ captured the measured deletion effects. AlphaGenome retained useful ranking and classification information but strongly underestimated effect sizes, particularly for the strongest responses, with an *R*^*2*^ of 0.176 (Figures 6J, 6K and S11F). At representative loci, the fitted ATAC-RAD21 pABC model more closely matched the observed effect magnitudes (Figure 6L). However, pABC was evaluated in-sample, whereas AlphaGenome was evaluated zero-shot without task-specific fine-tuning or recalibration. Thus, this comparison does not establish superior out-of-sample performance of pABC. AlphaGenome’s underestimation of effect sizes highlights that identifying functional regulatory elements and predicting the magnitude of their transcriptional effects are distinct tasks.

Together, our results suggest that highly active promoters are less dependent on individual enhancers because their intrinsic promoter activity may sustain transcription, whereas RAD21-rich promoters show greater enhancer dependence, potentially through loop-extrusion-mediated E-P interactions. Thus, the transcriptional effect of enhancer loss depends on both an enhancer’s relative regulatory contribution and the intrinsic activity and cohesin association of its target promoter. Our promoter-aware ABC (pABC) framework incorporates these promoter-dependent effects into the ABC model, improving quantitative prediction of regulatory-element deletion effects (Figure 6M). Although pABC explains substantial variation in effect sizes within our perturbation dataset, further validation across independent genes and cell types is needed to establish its generalizability for quantitative variant-to-function prediction.

## Discussion

We generated ultra-deep Micro-C maps across mouse germ-cell development and integrated them with Manta prediction, enabling us to explore 3D genome organization at unprecedented resolution genome-wide. Systematic graph-based analysis of microcompartments revealed that they undergo dynamic reorganization during germ-cell differentiation. Integrating these ultra-fine-resolution maps with single-cell multiome profiles and direct *cis*-regulatory perturbations revealed that responsiveness to enhancer perturbation depends on promoter state: strong promoters rely less on enhancers, whereas cohesin-associated promoters rely more on enhancers. Incorporating promoter states into the previously reported ABC model^39,40^ yielded the best-performing quantitative model of enhancer-mediated gene regulation in our perturbation datasets. Together, this study provides the first characterization of ultra-fine-scale developmental changes in 3D genome organization during cellular differentiation and identifies a principle underlying the quantitative contributions of individual regulatory elements to gene expression.

Since the establishment of Hi-C, numerous studies have characterized how 3D genome organization changes during differentiation.^16,26,67–70^ Previous studies reported dynamic compartment reorganization and some changes in TAD organization, while the locations of TAD boundaries remain relatively conserved during differentiation across several lineages, reflecting the sequence-based nature of CTCF binding sites. A previous high-resolution 3 billion contact Hi-C differentiation study identified a relationship between gene expression and chromatin looping.^16^ However, previous genome-wide studies have lacked the resolution needed to comprehensively characterize chromatin looping, especially E-P looping and microcompartments, for which ultra-deep 3D genomics approaches such as RCMC are required.^9,11,37^ Our genome-wide Micro-C maps with 10 billion contacts, together with Manta predictions validated using RCMC (Figure 3), overcame this barrier and enabled us to comprehensively characterize loops during cellular differentiation. In contrast to the relative conservation of TAD boundaries reported in previous studies,^16,67^ our high-resolution analysis revealed extensive remodeling of loop strength and anchor epigenomic identity during germ-cell differentiation (Figures 2A and 2D). Specifically, only 41% of loops retained the same anchor epigenomic class across all four differentiation stages, whereas 59% underwent at least one class transition (Figure 2D). These transitions frequently involved changes between CRE- and Polycomb-associated anchor states, revealing substantial epigenomic remodeling even at the same genomic loop positions. In addition to the major loop classes reflecting the expected CTCF-cohesin, active cis-regulatory, and Polycomb-associated classes, we identified previously unreported states, including K9-bivalent and STAG2-enriched CRE anchors (Figures 2C, 2E, S4A and S4B), revealing previously unrecognized chromatin loop configurations. Functional dissection of these newly identified, albeit less abundant, loop classes in developmental contexts will be a key step toward understanding how changes in 3D genome organization contribute to cellular functions. Extending these analyses to other lineages may reveal which loop classes are shared across developmental programs and uncover additional lineage-specific patterns of 3D genome folding.

While microcompartments have recently been identified and analyzed in several contexts, including cell-cycle progression and human cell lines,^11,36,37^ whether and how microcompartments reorganize during differentiation has remained unclear. The combination of Manta and GELADA enabled robust analysis of microcompartment dynamics during cellular differentiation. Importantly, we found that ESCs and EpiLCs, corresponding to epiblast stages *in vivo*, exhibit larger and more numerous microcompartments than post-epigenetic-reprogramming germ cells (Figures 4B–4D), despite the extensive open chromatin and abundant poised enhancers in the latter.^26^ This suggests that microcompartment formation is not simply determined by enhancer abundance but is also influenced by other factors, potentially including chromatin loop extrusion and chromatin density.^11,71^ This observation also raises the intriguing possibility that epiblast cells, which have yet to undergo lineage specification, maintain a broad repertoire of potential chromatin interactions to support diverse future cell fate choices. Microcompartment-associated interaction networks were particularly dynamic: only 6.4% of ESC microcompartments were retained across all four cell states, compared with 69.7% conservation of A/B compartment identity, 41.6% of TAD boundaries, and 40.9% of loop-anchor epigenomic classes (Figure 4G). Furthermore, we found that GSCs exhibit substantial cell-type-specific microcompartment organization (Figure 4F), suggesting that highly specialized cell types may establish unique microcompartment networks. Extending these comparisons across diverse developmental lineages and species, including established human germ-cell differentiation models^72^ will help determine whether these patterns reflect general principles of developmental genome organization or lineage- and species-specific features of microcompartment formation.

Given that enhancers can regulate genes in complex ways, including bypassing the nearest promoter, a central question in enhancer biology has been which genes are regulated by each enhancer and to what extent.^46,73^ While substantial progress has recently been made in enhancer-gene mapping,^39,40,43,45,46^ our quantitative understanding of how much each enhancer contributes to gene expression, and what determines promoter responsiveness to distal enhancers, remains limited. A major challenge has been the difficulty of performing extensive functional validation of enhancer-promoter interactions and precisely measuring their contact frequencies. We addressed these challenges by combining ultra-high-resolution 3D genome mapping with extensive CRISPR-mediated enhancer knockout experiments. While the ABC model implicitly assumes that promoter expression is entirely explained by distal enhancers, these approaches revealed that promoter state is a key predictor of enhancer responsiveness (Figures 6G and 6H). Promoters with higher chromatin accessibility or H3K27ac were less sensitive to enhancer knockout, whereas promoters with greater cohesin association showed higher enhancer dependence of gene expression. Incorporating these promoter features into the ABC model^39^ improved the quantitative prediction of enhancer contributions to gene expression (Figure 6I). Modeling of enhancer-promoter networks in early embryonic lineages also associated higher promoter activity with reduced predicted sensitivity to individual *in silico* enhancer perturbations.^74^ Consistent with these findings, other studies have also identified promoter properties as important determinants of enhancer responsiveness.^57–59,75,76^ A limitation of our quantitative model is that it has so far been evaluated on a relatively small number of regulatory element-gene pairs (∼100) and in a single cell type (Figure 6A). Recent developments in high-throughput cis-regulatory perturbation methods, such as Swap-seq, provide exciting opportunities to test and refine this model across larger numbers of regulatory elements and cell types.^48^ In parallel, while there has been substantial progress in sequence-to-function models, even the state-of-the-art AlphaGenome model performed poorly at predicting the quantitative effects of distal cis-regulatory elements on gene expression in our benchmark, explaining just 17.6% of the variance.^48,66^ Expanding experimental perturbation datasets across more regulatory element-gene pairs and cell types, together with further improvements in sequence-to-function models, will be important steps toward developing more generalizable quantitative models of enhancer-mediated gene regulation.

## Acknowledgement

We thank Sarah Nemsick, Miles Huseyin, and Luca Giorgetti for critical reading of the manuscript, James Jusuf for sharing data, and members of the Hansen laboratory for helpful discussions. We also thank Jesse Engreitz, and Rachel Savage and Rojesh Shrestha of the Buenrostro laboratory, for helpful discussions and advice. We thank the Koch Institute Flow Cytometry Core Facility for assistance with fluorescence-activated cell sorting (FACS), Alexei Stortchevoi and Stuart Levine at the MIT BioMicro Center for assistance with scMultiome library preparation, and the Broad Institute Genomics Platform Walk-up Sequencing group for sequencing support.

## Funding

A.S.H. acknowledges funding support from the National Institutes of Health (NIH) (grant nos. DP2GM140938, R33CA257878, UM1HG011536, R01CA300848, R03OD038390, R01HG014500), a National Science Foundation (NSF) CAREER award (grant no. 2337728), the Gene Regulation Observatory of the Broad Institute of MIT and Harvard, the Novo Nordisk Foundation (grant no. NNF21SA0072102), a Pew-Stewart Scholar for Cancer Research award, the Vallee Foundation, the G. Harold & Leila Y. Mathers Foundation and a Royal Society of Chemistry award from the MIT Westaway Fund. This work was supported by a Research Grant from HFSP (Ref.-No: RGP020/2025) with the award https://doi.org/10.52044/HFSP.RGP0202025.pc.gr.230130.

R.A. acknowledges support from the Novo Nordisk Foundation (grant nos. NNF21SA0072102 and NNF24OC0096127). M.N. acknowledges support from the Daiichi Sankyo Foundation of Life Science Fellowship and the Human Frontier Science Program (HFSP) Long-Term Fellowship (LT0022/2024-L). This work was also supported in part by the National Cancer Institute of the NIH under award P30-CA014051 through the Koch Institute core facilities.

## Declaration of Interests

The authors declare no competing interests.

## Author Contributions

M.N. and A.S.H. conceived and designed the study. M.N. performed cell culture, Micro-C, RCMC, and scMultiome experiments. M.N. and D.E. generated regulatory-element knockout ESC lines, extracted RNA, and performed RT-qPCR. S.J.S. performed Micro-C data analysis and epigenomic analysis of loop anchors and prepared the corresponding figure panels and sections of the main text, with input from M.N. and A.S.H. M.I. performed Manta predictions and provided input on Manta predictions performed by M.N. L.A.M. supervised Manta. D.C. and V.R. developed GELADA. M.N. and D.C. performed microcompartment analysis, and D.C. prepared the corresponding figure panels with input from M.N. and A.S.H. W.-L.Q. performed scE2G analysis of 10x Genomics scMultiome data with supervision from R.A. M.N. performed quantitative modeling of gene regulation with input from R.A. and W.-L.Q. K.T. prepared Collibri RNA-seq libraries, performed RNA sequencing, and analyzed the resulting data under the supervision of Y.M. M.N. and A.S.H. drafted the manuscript, with input from S.J.S. and D.C. and contributions to the Methods section from S.J.S., D.C., W.-L.Q., and M.I. M.N. and A.S.H. supervised the experiments and computational analyses. A.S.H. provided overall supervision of the project. All authors reviewed and edited the manuscript.

## Data availability

Sequencing data generated in this study, including genome-wide Micro-C, region-capture Micro-C (RCMC), and single-cell multiome (scMultiome) data, have been deposited in the NCBI Gene Expression Omnibus (GEO) under SuperSeries accession GSE352738. Previously published Hi-C, ChIP-seq and ATAC-seq data re-analysed here are available under accession GSE183828^26^ and accession GSE243962.^27^

## Code availability

Custom software and analysis code developed for this study are available on GitHub: Manta (https://github.com/mimakaev/manta-hic), GELADA (https://github.com/ahansenlab/gelada), and loop analysis scripts (https://github.com/steven-solar/loop_analyses). Published software used in this study is cited in the corresponding Methods subsections.

## AI Disclosure

During the preparation of this work, the authors used ChatGPT (OpenAI) and Claude (Anthropic) to assist with manuscript proofreading, language editing, code generation and debugging for selected computational analyses, and figure preparation and consistency checks. These applications included aspects of Manta-related analyses and quantitative modeling. The scientific questions, analytical approaches, and interpretation of results were determined by the authors. All AI-assisted text, code, and figure modifications were reviewed by the authors, who take full responsibility for the content of this work.

## Materials and Methods

Materials and methods can be found in the Supplementary Information.

## Notes

### Competing Interest Statement

The authors have declared no competing interest.

