## Supplementary Information for "Fine-scale 3D genome rewiring and quantitative enhancer dependence in mouse germline development"

Masahiro Nagano (mnagano@mit.edu) or Anders S. Hansen (ashansen@mit.edu)


#### Contents


- Supplementary Figures & Figure Legends
- Materials and Methods
- Supplementary Tables
- References for Supplementary Information

### FigureS1

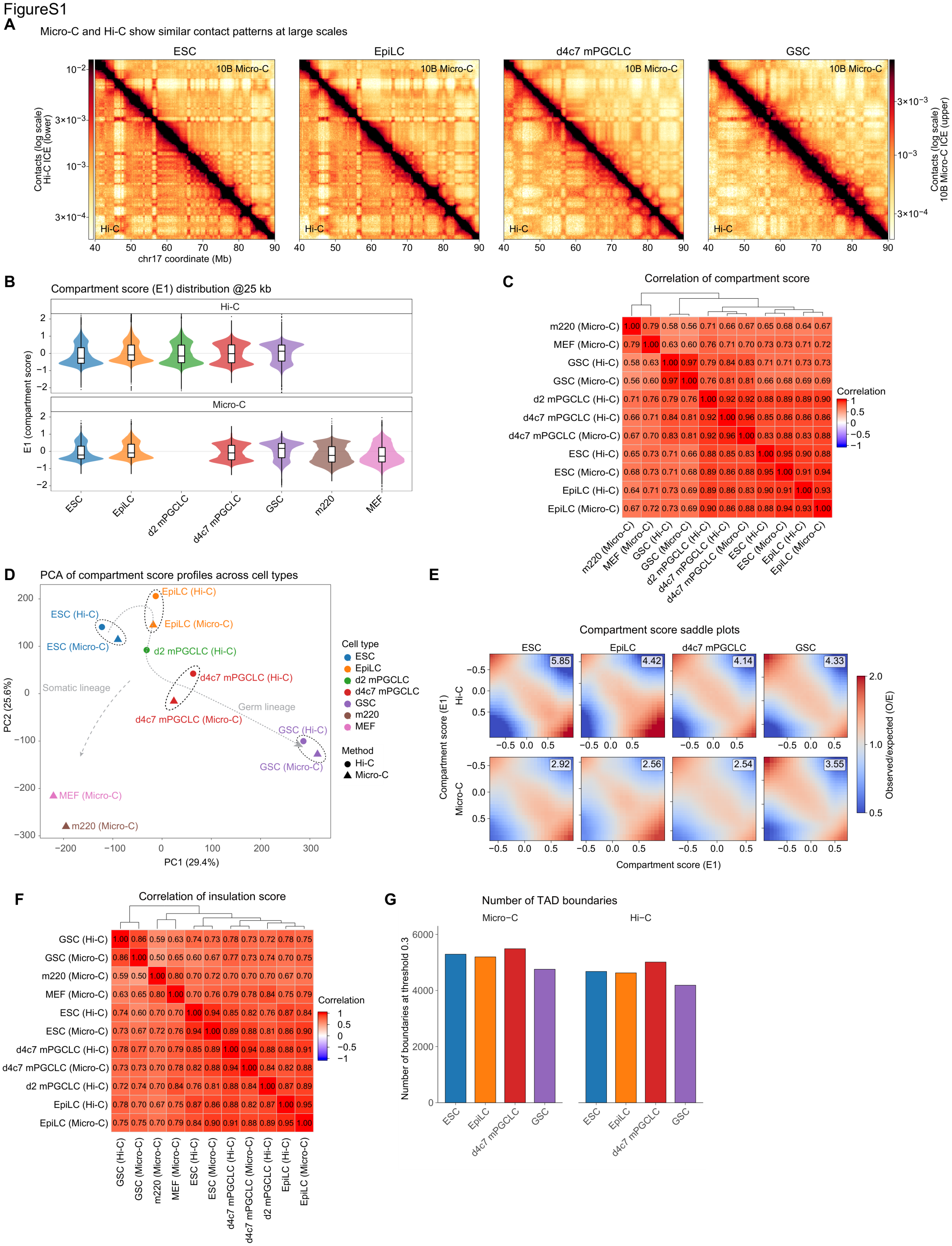

A
Micro-C and Hi-C show similar contact patterns at large scales
ESC
EpiLC
d4c7 mPGCLC
GSC
10B Micro-C
Hi-C
10B Micro-C
Hi-C
10B Micro-C
Hi-C
10B Micro-C
Hi-C
Contacts (log scale)
Hi-C ICE (lower)
$10^{-2}$
$3×10^{-3}$
$10^{-3}$
$3×10^{-4}$
40 50 60 70 80 90
chr17 coordinate (Mb)
40 50 60 70 80 90
40 50 60 70 80 90
40 50 60 70 80 90
$3×10^{-3}$
$10^{-3}$
$3×10^{-4}$
Contacts (log scale)
10B Micro-C ICE (upper)

B
Compartment score (E1) distribution @25 kb
E1 (compartment score)
Hi-C
2 1 0 −1 −2
Micro-C
2 1 0 −1 −2
ESC
EpiLC
d2 mPGCLC
d4c7 mPGCLC
GSC
m220
MEF

C
Correlation of compartment score
m220 (Micro-C) 1.00 0.79 0.58 0.56 0.71 0.66 0.67 0.65 0.68 0.64 0.67
MEF (Micro-C) 0.79 1.00 0.63 0.60 0.76 0.71 0.70 0.73 0.73 0.71 0.72
GSC (Hi-C) 0.58 0.63 1.00 0.97 0.79 0.84 0.83 0.71 0.71 0.73 0.73
GSC (Micro-C) 0.56 0.60 0.97 1.00 0.76 0.81 0.81 0.66 0.68 0.69 0.69
d2 mPGCLC (Hi-C) 0.71 0.76 0.79 0.76 1.00 0.92 0.92 0.88 0.89 0.89 0.90
d4c7 mPGCLC (Hi-C) 0.66 0.71 0.84 0.81 0.92 1.00 0.96 0.85 0.86 0.86 0.86
d4c7 mPGCLC (Micro-C) 0.67 0.70 0.83 0.81 0.92 0.96 1.00 0.83 0.88 0.83 0.88
ESC (Hi-C) 0.65 0.73 0.71 0.66 0.88 0.85 0.83 1.00 0.95 0.90 0.88
ESC (Micro-C) 0.68 0.73 0.71 0.68 0.89 0.86 0.88 0.95 1.00 0.91 0.94
EpiLC (Hi-C) 0.64 0.71 0.73 0.69 0.89 0.86 0.83 0.90 0.91 1.00 0.93
EpiLC (Micro-C) 0.67 0.72 0.73 0.69 0.90 0.86 0.88 0.88 0.94 0.93 1.00
m220 (Micro-C)
MEF (Micro-C)
GSC (Hi-C)
GSC (Micro-C)
d2 mPGCLC (Hi-C)
d4c7 mPGCLC (Hi-C)
d4c7 mPGCLC (Micro-C)
ESC (Hi-C)
ESC (Micro-C)
EpiLC (Hi-C)
EpiLC (Micro-C)
Correlation
1 0.5 0 −0.5 −1

D
PCA of compartment score profiles across cell types
PC2 (25.6%)
200 100 0 −100 −200 −300
PC1 (29.4%)
−200 −100 0 100 200 300
EpiLC (Hi-C)
ESC (Hi-C)
EpiLC (Micro-C)
ESC (Micro-C)
d2 mPGCLC (Hi-C)
d4c7 mPGCLC (Hi-C)
Somatic lineage
Germ lineage
d4c7 mPGCLC (Micro-C)
GSC (Hi-C)
GSC (Micro-C)
MEF (Micro-C)
m220 (Micro-C)
Cell type
ESC
EpiLC
d2 mPGCLC
d4c7 mPGCLC
GSC
m220
MEF
Method
Hi-C
Micro-C

E
Compartment score saddle plots
ESC
EpiLC
d4c7 mPGCLC
GSC
Compartment score (E1)
Hi-C
−0.5 0.0 0.5
5.85
4.42
4.14
4.33
−0.5 0.0 0.5
−0.5 0.0 0.5
−0.5 0.0 0.5
−0.5 0.0 0.5
Micro-C
−0.5 0.0 0.5
2.92
2.56
2.54
3.55
−0.5 0.0 0.5
−0.5 0.0 0.5
−0.5 0.0 0.5
−0.5 0.0 0.5
Compartment score (E1)
2.0 1.0 0.5
Observed/expected (O/E)

F
Correlation of insulation score
GSC (Hi-C) 1.00 0.86 0.59 0.63 0.74 0.73 0.78 0.73 0.72 0.78 0.75
GSC (Micro-C) 0.86 1.00 0.50 0.65 0.60 0.67 0.77 0.73 0.74 0.70 0.75
m220 (Micro-C) 0.59 0.50 1.00 0.80 0.70 0.72 0.70 0.70 0.70 0.67 0.70
MEF (Micro-C) 0.63 0.65 0.80 1.00 0.70 0.76 0.79 0.78 0.84 0.75 0.79
ESC (Hi-C) 0.74 0.60 0.70 0.70 1.00 0.94 0.85 0.82 0.76 0.87 0.84
ESC (Micro-C) 0.73 0.67 0.72 0.76 0.94 1.00 0.89 0.88 0.81 0.86 0.90
d4c7 mPGCLC (Hi-C) 0.78 0.77 0.70 0.79 0.85 0.89 1.00 0.94 0.88 0.88 0.91
d4c7 mPGCLC (Micro-C) 0.73 0.73 0.70 0.78 0.82 0.88 0.94 1.00 0.84 0.82 0.88
d2 mPGCLC (Hi-C) 0.72 0.74 0.70 0.84 0.76 0.81 0.88 0.84 1.00 0.87 0.89
EpiLC (Hi-C) 0.78 0.70 0.67 0.75 0.87 0.86 0.88 0.82 0.87 1.00 0.95
EpiLC (Micro-C) 0.75 0.75 0.70 0.79 0.84 0.90 0.91 0.88 0.89 0.95 1.00
GSC (Hi-C)
GSC (Micro-C)
m220 (Micro-C)
MEF (Micro-C)
ESC (Hi-C)
ESC (Micro-C)
d4c7 mPGCLC (Hi-C)
d4c7 mPGCLC (Micro-C)
d2 mPGCLC (Hi-C)
EpiLC (Hi-C)
EpiLC (Micro-C)
Correlation
1 0.5 0 −0.5 −1

G
Number of TAD boundaries
Number of boundaries at threshold 0.3
6000 4000 2000 0
Micro−C
ESC
EpiLC
d4c7 mPGCLC
GSC
Hi−C
ESC
EpiLC
d4c7 mPGCLC
GSC

**Figure S1. Genome-wide concordance of Micro-C and Hi-C in large-scale 3D genome organization. Related to Figure 1.**

**(A)** Micro-C (upper-right triangle) and Hi-C (lower-left triangle) maps across chr17:40–90 Mb in ESCs, EpiLCs, d4c7 mPGCLCs and GSCs.

**(B)** Distributions of E1 compartment scores at 25-kb resolution derived from Hi-C (ESCs, EpiLCs, d2 mPGCLCs, d4c7 mPGCLCs and GSCs) and Micro-C (ESCs, EpiLCs, d4c7 mPGCLCs, GSCs, m220 cells and MEFs).

**(C)** Pairwise Pearson correlations of E1 compartment-score profiles, with hierarchical clustering. Matched Hi-C and Micro-C maps show correlations of 0.95 in ESCs, 0.93 in EpiLCs, 0.96 in d4c7 mPGCLCs and 0.97 in GSCs, confirming cross-assay agreement.

**(D)** Principal component analysis of E1 compartment-score profiles from Hi-C (circles) and Micro-C (triangles). PC1 and PC2 explain 29.4% and 25.6% of the variance, respectively; arrows indicate germline and somatic differentiation trajectories. Samples group primarily by developmental identity rather than by assay.

**(E)** Saddle plots comparing compartmentalization strength in matched Hi-C (top) and Micro-C (bottom) maps, shown as observed/expected (O/E) contact frequency. Boxed values indicate compartmentalization strength, calculated as (AA + BB)/(AB + BA). Compartmentalization patterns are broadly similar.

**(F)** Pairwise correlations of insulation-score profiles, with hierarchical clustering. Correlations of approximately 0.86–0.95 between matched Hi-C and Micro-C datasets indicate broadly concordant insulation profiles.

**(G)** Number of chromatin boundaries identified from insulation scores calculated using cooltools[1] in each Micro-C and Hi-C dataset. Boundaries were called using a minimum boundary-strength threshold of 0.3. Both assays capture the increase in boundary number in d4c7 mPGCLCs and its subsequent reduction in GSCs.

FigureS2

**A** Fine-scale contacts at *Tgif1* across cell types

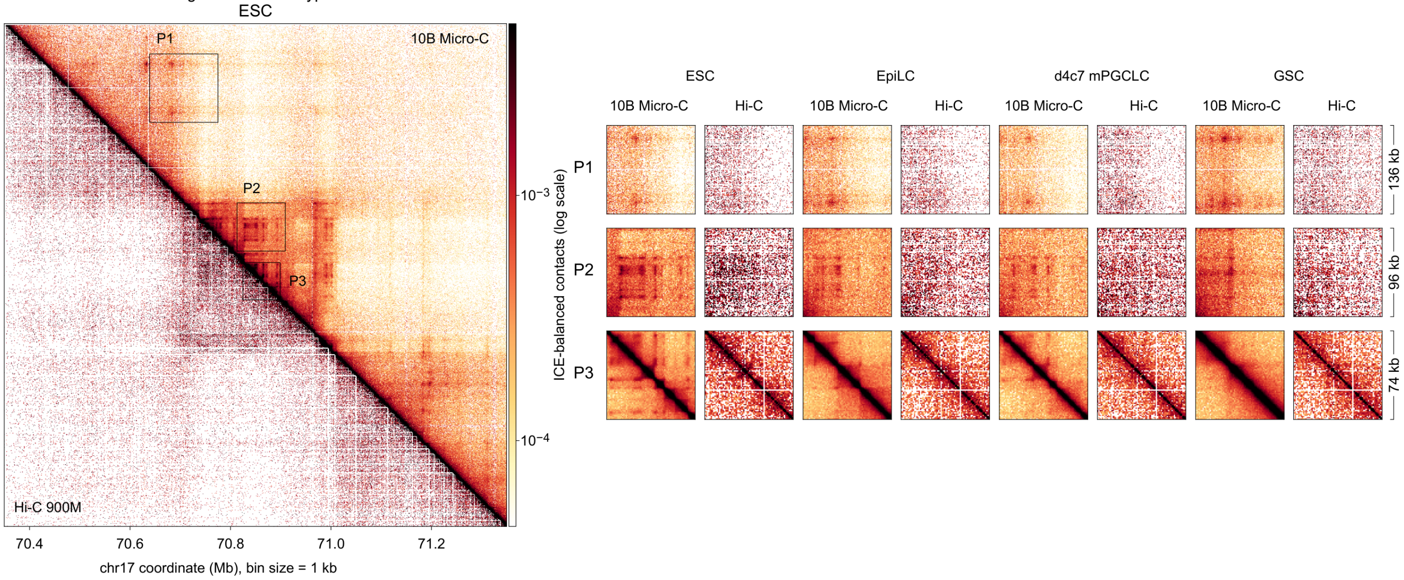


**B** Fine-scale contacts at *Klf1* across cell types

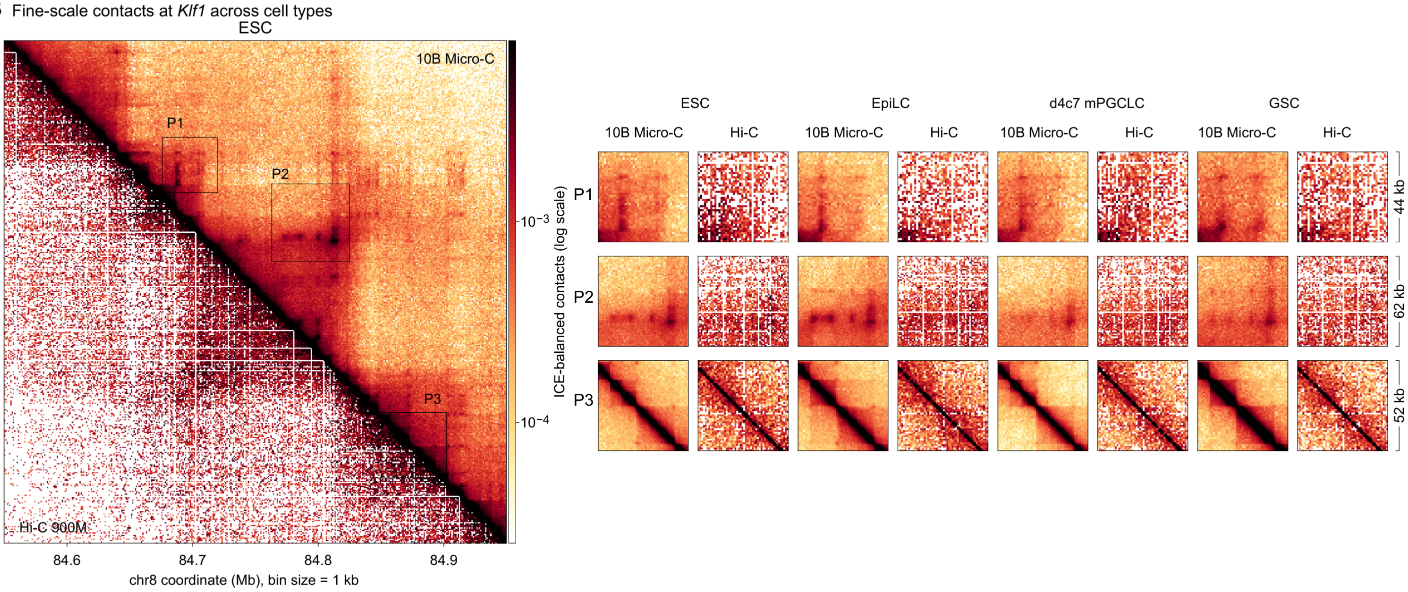


**Figure S2. Additional high-resolution example loci comparing 10-billion-contact Micro-C and Hi-C. Related to Figure 1.**

**(A)** Overview of the *Tgif1* locus on chromosome 17 (chr17:70.35-71.35 Mb), shown as a combined contact map with 10-billion-contact Micro-C in the upper-right triangle and 900-million-contact Hi-C in the lower-left triangle. Boxes P1-P3 indicate representative regions shown at higher magnification to the right. For each region, matched 10-billion-contact Micro-C and 900-million-contact Hi-C maps are shown in ESCs, EpiLCs, d4c7 mPGCLCs and GSCs. Micro-C resolves focal interactions and developmental changes that are less apparent in the matched Hi-C maps.

**(B)** As in (A), for the *Klf1* locus on chromosome 8 (chr8:84.55-84.95 Mb). Contact values are shown as log10-transformed, balancing-normalized contact values. Color scales are indicated beside the corresponding maps. All maps and zoom-in tiles use 1-kb bins.

### FigureS3

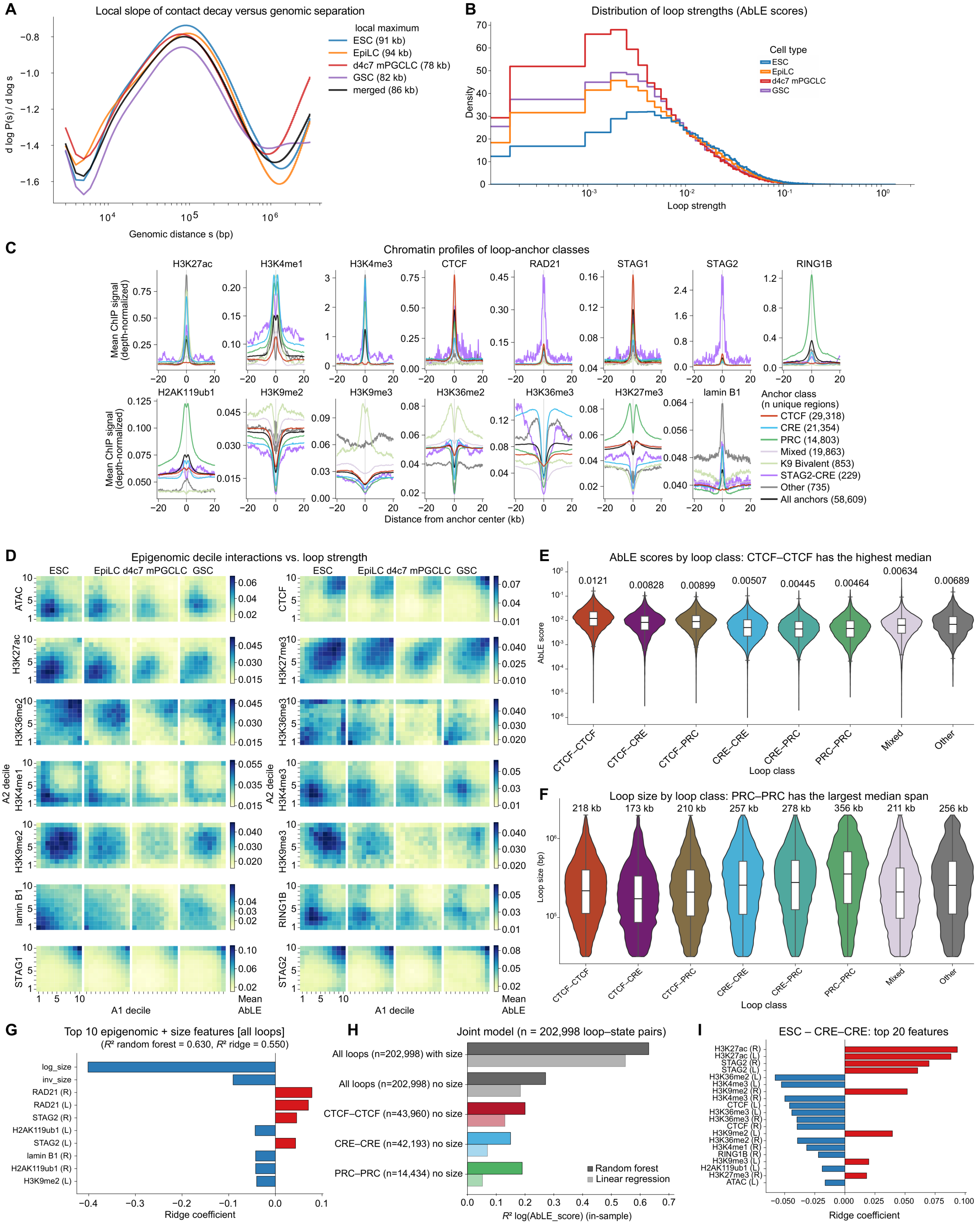


A
Local slope of contact decay versus genomic separation
d log P(s) / d log s
−0.8
−1.0
−1.2
−1.4
−1.6
$10^4$
$10^5$
$10^6$
Genomic distance s (bp)
local maximum
ESC (91 kb)
EpiLC (94 kb)
d4c7 mPGCLC (78 kb)
GSC (82 kb)
merged (86 kb)

B
Distribution of loop strengths (AbLE scores)
Density
70
60
50
40
30
20
10
0
$10^{-3}$
$10^{-2}$
$10^{-1}$
$10^0$
Loop strength
Cell type
ESC
EpiLC
d4c7 mPGCLC
GSC

C
Chromatin profiles of loop-anchor classes
Mean ChIP signal (depth-normalized)
H3K27ac
0.75
0.50
0.25
H3K4me1
0.20
0.15
0.10
H3K4me3
3
2
1
0
CTCF
0.75
0.50
0.25
0.00
RAD21
0.45
0.30
0.15
STAG1
0.16
0.12
0.08
0.04
STAG2
2.4
1.6
0.8
0.0
RING1B
1.2
0.8
0.4
0.0
−20 0 20
Mean ChIP signal (depth-normalized)
H2AK119ub1
0.125
0.100
0.075
0.050
H3K9me2
0.045
0.030
0.015
H3K9me3
0.09
0.06
0.03
0.00
H3K36me2
0.08
0.06
0.04
0.02
H3K36me3
0.12
0.08
0.04
H3K27me3
0.08
0.06
0.04
0.02
lamin B1
0.064
0.056
0.048
0.040
−20 0 20
Distance from anchor center (kb)
Anchor class (n unique regions)
CTCF (29,318)
CRE (21,354)
PRC (14,803)
Mixed (19,863)
K9 Bivalent (853)
STAG2-CRE (229)
Other (735)
All anchors (58,609)

D
Epigenomic decile interactions vs. loop strength
ESC
EpiLC
d4c7 mPGCLC
GSC
ESC
EpiLC
d4c7 mPGCLC
GSC
A2 decile
10
5
1
ATAC
0.06
0.04
0.02
CTCF
0.07
0.04
0.01
H3K27ac
0.045
0.030
0.015
H3K27me3
0.040
0.025
0.010
H3K36me2
0.045
0.030
0.015
H3K36me3
0.040
0.030
0.020
H3K4me1
0.055
0.035
0.015
A2 decile
H3K4me3
0.05
0.03
0.01
H3K9me2
0.040
0.030
0.020
H3K9me3
0.040
0.030
0.020
lamin B1
0.04
0.03
0.02
RING1B
0.05
0.03
0.01
STAG1
0.10
0.06
0.02
STAG2
0.08
0.05
0.02
1 5 10
A1 decile
Mean AbLE
1 5 10
A1 decile
Mean AbLE

E
AbLE scores by loop class: CTCF–CTCF has the highest median
AbLE score
$10^0$
$10^{-1}$
$10^{-2}$
$10^{-3}$
$10^{-4}$
$10^{-5}$
$10^{-6}$
0.0121
0.00828
0.00899
0.00507
0.00445
0.00464
0.00634
0.00689
CTCF–CTCF
CTCF–CRE
CTCF–PRC
CRE–CRE
CRE–PRC
PRC–PRC
Mixed
Other
Loop class

F
Loop size by loop class: PRC–PRC has the largest median span
Loop size (bp)
$10^6$
$10^5$
218 kb
173 kb
210 kb
257 kb
278 kb
356 kb
211 kb
256 kb
CTCF–CTCF
CTCF–CRE
CTCF–PRC
CRE–CRE
CRE–PRC
PRC–PRC
Mixed
Other
Loop class

G
Top 10 epigenomic + size features [all loops]
($R^2$ random forest = 0.630, $R^2$ ridge = 0.550)
log_size
inv_size
RAD21 (R)
RAD21 (L)
STAG2 (R)
H2AK119ub1 (L)
STAG2 (L)
lamin B1 (R)
H2AK119ub1 (R)
H3K9me2 (L)
−0.4
−0.3
−0.2
−0.1
0.0
0.1
Ridge coefficient

H
Joint model (n = 202,998 loop–state pairs)
All loops (n=202,998) with size
All loops (n=202,998) no size
CTCF–CTCF (n=43,960) no size
CRE–CRE (n=42,193) no size
PRC–PRC (n=14,434) no size
Random forest
Linear regression
0.0
0.1
0.2
0.3
0.4
0.5
0.6
0.7
$R^2$ log(AbLE_score) (in-sample)

I
ESC – CRE–CRE: top 20 features
H3K27ac (R)
H3K27ac (L)
STAG2 (R)
STAG2 (L)
H3K36me2 (L)
H3K4me3 (L)
H3K9me2 (R)
H3K4me3 (R)
CTCF (L)
H3K36me3 (L)
H3K36me3 (R)
CTCF (R)
H3K9me2 (L)
H3K36me2 (R)
H3K4me1 (R)
RING1B (R)
H3K9me3 (L)
H2AK119ub1 (L)
H3K27me3 (R)
ATAC (L)
−0.050
−0.025
0.000
0.025
0.050
0.075
0.100
Ridge coefficient

**Figure S3. Contact decay, loop strength, anchor classes and loop-strength models in the four germline cell types. Related to Figure 2.**

**(A)** Local slopes of the contact-decay curves, $d \log P(\mathrm{s})/\mathrm{d} \log \mathrm{s}$, for each cell type and the merged Micro-C map, showing how the rate of contact decay varies with genomic separation. Values in the plot key indicate the genomic separation at the local maximum of each curve (91 kb in ESCs, 94 kb in EpiLCs, 78 kb in d4c7 mPGCLCs, 82 kb in GSCs and 86 kb in the merged map).

**(B)** Distributions of loop strengths (AbLE scores) in each cell type, shown on a logarithmic scale. Most loops are weak, with a long tail of stronger interactions; d4c7 mPGCLCs show reduced loop strength.

**(C)** Aggregate profiles (mean depth-normalized signal, ±20 kb) of the 15 ChIP-seq features around genomic regions in each loop-anchor class. The class counts shown in the plot key refer to unique genomic regions, rather than anchor assignments pooled across cell states. The profiles support the epigenomic identities assigned to each anchor class.

**(D)** Heatmaps of mean AbLE scores for each combination of signal deciles at the two loop anchors (A1 and A2), shown separately for each cell type and for the epigenomic features not shown in Figure 2F.

**(E)** Violin and box plots showing the distribution of AbLE scores across loop classes on a logarithmic scale. In the box plots, the center line denotes the median, the lower and upper hinges denote the first and third quartiles, respectively, and the whiskers extend to the smallest and largest values within 1.5 × the interquartile range below and above these hinges, respectively. Values above each violin indicate the median AbLE score. CTCF-CTCF loops have the highest median AbLE scores.

**(F)** Violin and box plots showing the distribution of loop sizes (genomic separation between anchors) across loop classes on a logarithmic scale. Box-plot definitions are as in (E). Values above each violin indicate the median loop size. PRC-PRC loops span the largest genomic distances.

**(G)** Top ten ridge-regression coefficients for modeling log-transformed AbLE scores from loop-anchor epigenomic features and loop size. Across all loops, models using these inputs yielded in-sample $R^2$ values of 0.630 for random forest and 0.550 for ridge regression. Loop size was the strongest predictor of loop strength.

**(H)** In-sample $R^2$ values for random-forest and linear-regression models of log-transformed AbLE scores using epigenomic features at loop anchors. Models were evaluated for all loops ($n$ = 202,998), with and without loop size as a predictor, and separately for CTCF-CTCF ($n$ = 43,960), CRE-CRE ($n$ = 42,193) and PRC-PRC ($n$ = 14,434) loops without loop size as a predictor. Removing loop size reduced the random-forest $R^2$ for the pooled loop set from approximately 0.63 to 0.27.

**(I)** Top 20 ridge-regression coefficients from a model relating loop-anchor epigenomic features to loop strength for CRE-CRE loops in ESCs.

### FigureS4

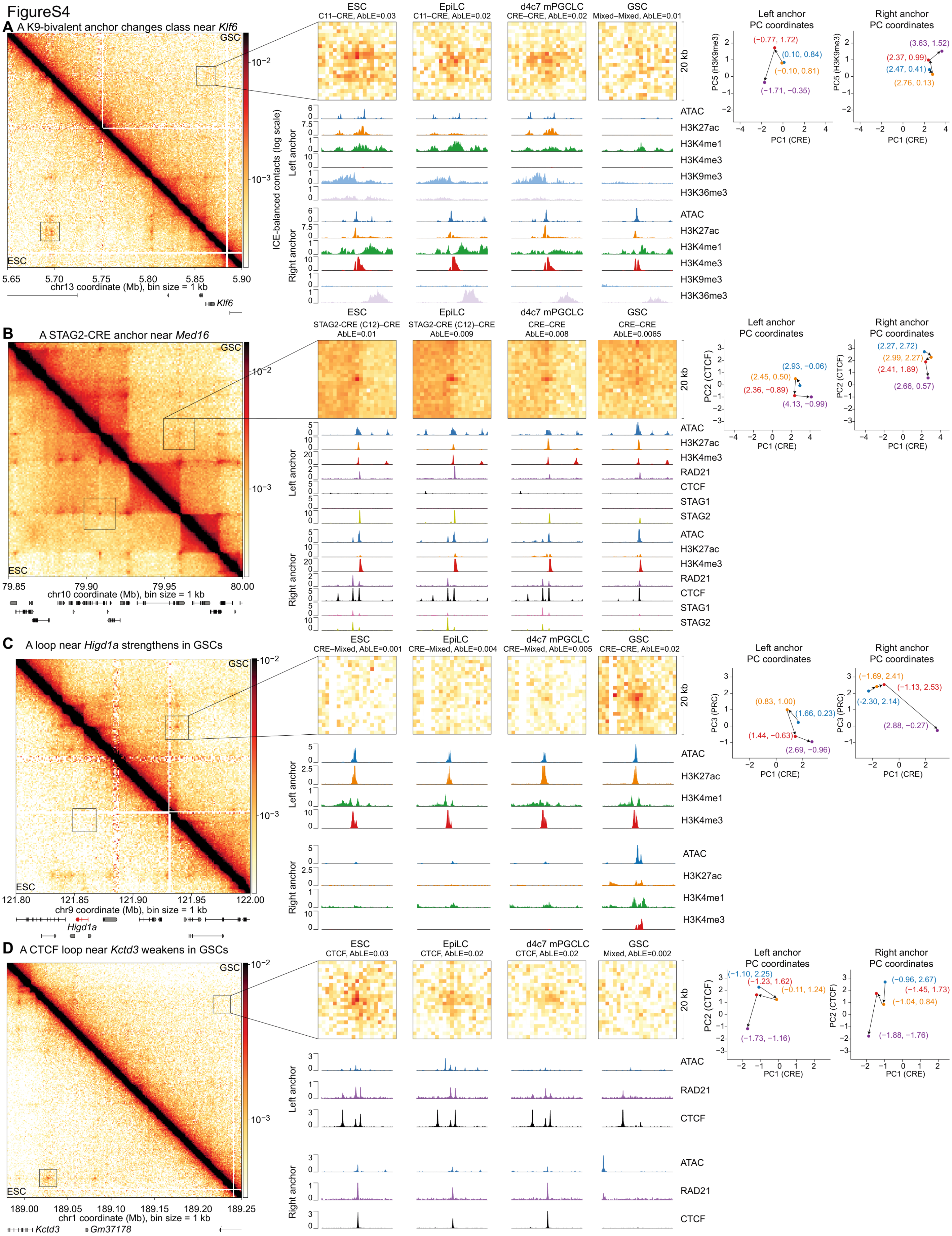


**A** A K9-bivalent anchor changes class near *Klf6*
GSC
ESC
$10^{-2}$
$10^{-3}$
ICE-balanced contacts (log scale)
5.65 5.70 5.75 5.80 5.85 5.90
chr13 coordinate (Mb), bin size = 1 kb
*Klf6*
ESC
C11–CRE, AbLE=0.03
EpiLC
C11–CRE, AbLE=0.02
d4c7 mPGCLC
CRE–CRE, AbLE=0.02
GSC
Mixed–Mixed, AbLE=0.01
20 kb
Left anchor
ATAC 6 0
H3K27ac 7.5 0
H3K4me1 1 0
H3K4me3 10 0
H3K9me3 1 0
H3K36me3 1 0
Right anchor
ATAC 6 0
H3K27ac 7.5 0
H3K4me1 1 0
H3K4me3 10 0
H3K9me3 1 0
H3K36me3 1 0
Left anchor PC coordinates
PC5 (H3K9me3)
2 1 0 −1 −2
(−0.77, 1.72)
(0.10, 0.84)
(−0.10, 0.81)
(−1.71, −0.35)
−4 −2 0 2 4
PC1 (CRE)
Right anchor PC coordinates
PC5 (H3K9me3)
2 1 0 −1 −2
(3.63, 1.52)
(2.37, 0.99)
(2.47, 0.41)
(2.76, 0.13)
−4 −2 0 2 4
PC1 (CRE)
**B** A STAG2-CRE anchor near *Med16*
GSC
ESC
$10^{-2}$
$10^{-3}$
79.85 79.90 79.95 80.00
chr10 coordinate (Mb), bin size = 1 kb
ESC
STAG2-CRE (C12)–CRE
AbLE=0.01
EpiLC
STAG2-CRE (C12)–CRE
AbLE=0.009
d4c7 mPGCLC
CRE–CRE
AbLE=0.008
GSC
CRE–CRE
AbLE=0.0065
20 kb
Left anchor
ATAC 5 0
H3K27ac 10 0
H3K4me3 20 0
RAD21 2 0
CTCF 5 0
STAG1 5 0
STAG2 10 0
Right anchor
ATAC 5 0
H3K27ac 10 0
H3K4me3 20 0
RAD21 2 0
CTCF 5 0
STAG1 5 0
STAG2 10 0
Left anchor PC coordinates
PC2 (CTCF)
3 2 1 0 −1 −2 −3
(2.93, −0.06)
(2.45, 0.50)
(2.36, −0.89)
(4.13, −0.99)
−4 −2 0 2 4
PC1 (CRE)
Right anchor PC coordinates
PC2 (CTCF)
3 2 1 0 −1 −2 −3
(2.27, 2.72)
(2.99, 2.27)
(2.41, 1.89)
(2.66, 0.57)
−4 −2 0 2 4
PC1 (CRE)
**C** A loop near *Higd1a* strengthens in GSCs
GSC
ESC
$10^{-2}$
$10^{-3}$
121.80 121.85 121.90 121.95 122.00
chr9 coordinate (Mb), bin size = 1 kb
*Higd1a*
ESC
CRE–Mixed, AbLE=0.001
EpiLC
CRE–Mixed, AbLE=0.004
d4c7 mPGCLC
CRE–Mixed, AbLE=0.005
GSC
CRE–CRE, AbLE=0.02
20 kb
Left anchor
ATAC 5 0
H3K27ac 2.5 0
H3K4me1 1 0
H3K4me3 10 0
Right anchor
ATAC 5 0
H3K27ac 2.5 0
H3K4me1 1 0
H3K4me3 10 0
Left anchor PC coordinates
PC3 (PRC)
3 2 1 0 −1
(0.83, 1.00)
(1.66, 0.23)
(1.44, −0.63)
(2.69, −0.96)
−2 0 2
PC1 (CRE)
Right anchor PC coordinates
PC3 (PRC)
3 2 1 0 −1
(−1.69, 2.41)
(−1.13, 2.53)
(-2.30, 2.14)
(2.88, −0.27)
−2 0 2
PC1 (CRE)
**D** A CTCF loop near *Kctd3* weakens in GSCs
GSC
ESC
$10^{-2}$
$10^{-3}$
189.00 189.05 189.10 189.15 189.20 189.25
chr1 coordinate (Mb), bin size = 1 kb
*Kctd3*
*Gm37178*
ESC
CTCF, AbLE=0.03
EpiLC
CTCF, AbLE=0.02
d4c7 mPGCLC
CTCF, AbLE=0.02
GSC
Mixed, AbLE=0.002
20 kb
Left anchor
ATAC 3 0
RAD21 1 0
CTCF 3 0
Right anchor
ATAC 3 0
RAD21 1 0
CTCF 3 0
Left anchor PC coordinates
PC2 (CTCF)
3 2 1 0 −1 −2 −3
(−1.10, 2.25)
(−1.23, 1.62)
(−0.11, 1.24)
(−1.73, −1.16)
−2 −1 0 1 2
PC1 (CRE)
Right anchor PC coordinates
PC2 (CTCF)
3 2 1 0 −1 −2 −3
(−0.96, 2.67)
(−1.45, 1.73)
(−1.04, 0.84)
(−1.88, −1.76)
−2 −1 0 1 2
PC1 (CRE)

**Figure S4. Developmental changes in loop identity and strength. Related to Figure 2.**

**(A)** Example loop at the *Klf6* locus (chr13) connecting a C11 (K9-bivalent) anchor and a CRE anchor. The composite contact map (log10 ICE-balanced contacts, 1-kb bins) shows GSCs in the upper-right triangle and ESCs in the lower-left triangle. Magnified views of the highlighted loop (±10 kb) are shown for all four cell types, with loop-class assignments and AbLE scores above and ATAC-seq, H3K27ac, H3K4me1, H3K4me3, H3K9me3 and H3K36me3 tracks at the two anchors below. Plots on the right show changes in PC1 and PC5 for each anchor during differentiation. This example highlights the mixed chromatin signature and developmental variability of K9-bivalent anchors.

**(B)** Example loop at the *Med16* locus (chr10) involving a C12 (STAG2-CRE) anchor. Maps and magnified views (±10 kb) are arranged as in (A), with ATAC-seq, H3K27ac, H3K4me3, RAD21, CTCF, STAG1 and STAG2 tracks at the two anchors. Plots on the right show changes in PC1 and PC2 for each anchor during differentiation. The profiles illustrate STAG2 enrichment together with active chromatin marks and little CTCF or STAG1 at STAG2-CRE anchors.

**(C)** Developmental strengthening of a CRE loop at the *Higd1a* locus (chr9). Maps and magnified views (±10 kb) are arranged as in (A), with the *Higd1a* gene annotation in red and ATAC-seq, H3K27ac, H3K4me1 and H3K4me3 tracks at the two anchors. Plots on the right show changes in PC1 and PC3 for each anchor during differentiation. The loop becomes approximately fourfold stronger in GSCs, accompanied by increased *Higd1a* expression and active chromatin marks.

**(D)** Developmental weakening of a CTCF-CTCF loop near *Kctd3*. Maps and magnified views (±10 kb) are arranged as in (A), with ATAC-seq, RAD21 and CTCF tracks at the two anchors. Plots on the right show changes in PC1 and PC2 for each anchor during differentiation. Reduced CTCF and RAD21 enrichment in GSCs accompanies an approximately tenfold decrease in AbLE score.

FigureS5

**A**

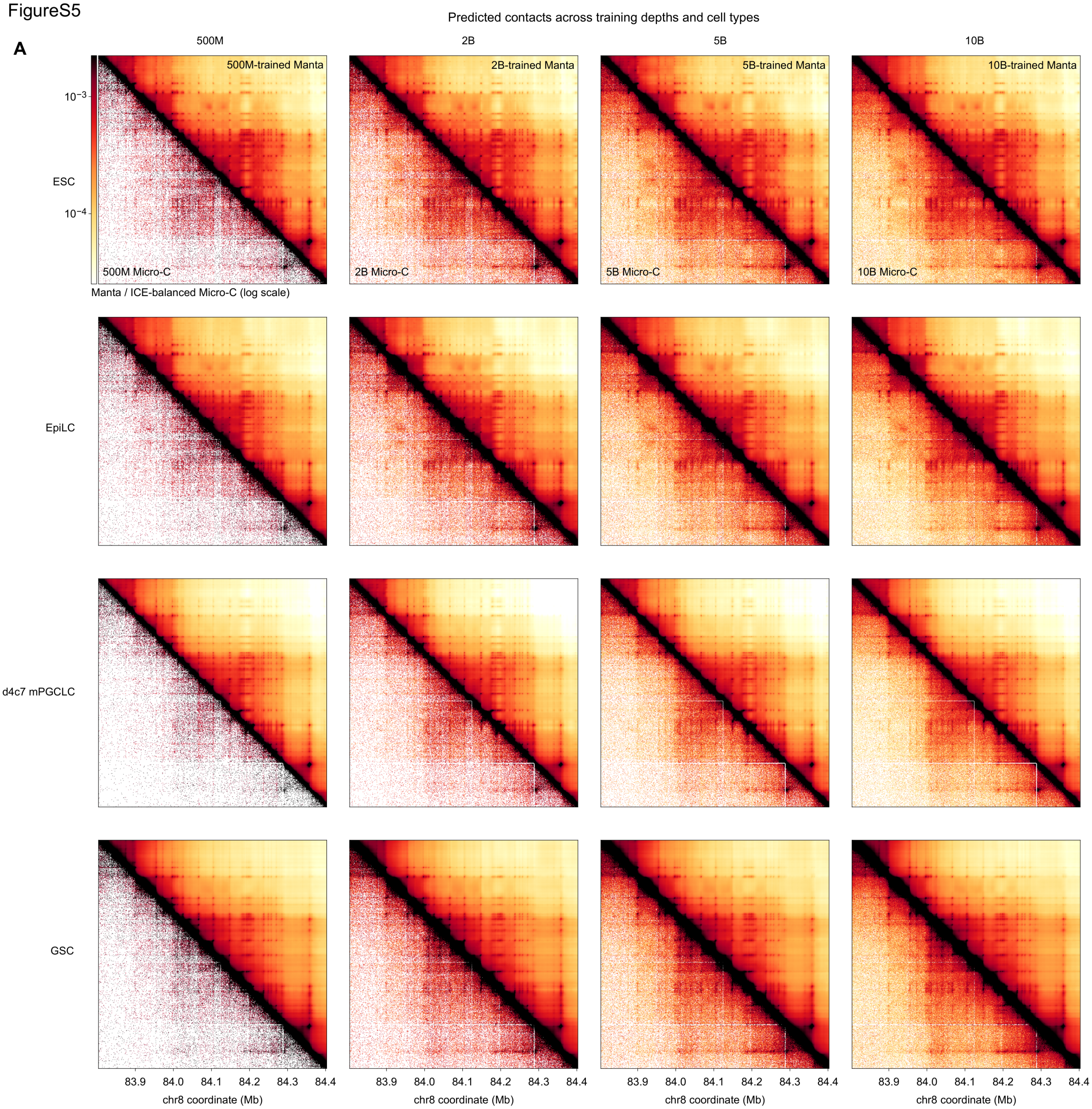


**Figure S5. Manta predictions across Micro-C training depths. Related to Figure 3.**

**(A)** Contact maps of the chr8:83.80–84.40 Mb region (1,024-bp bins) in ESCs, EpiLCs, d4c7 mPGCLCs and GSCs. Manta models were trained separately on the full 10-billion-contact Micro-C datasets or datasets downsampled to 500 million, 2 billion or 5 billion contacts. Each composite map shows the Manta prediction in the upper-right triangle and the corresponding measured Micro-C map in the lower-left triangle, using a common log10 color scale. Fine-scale contact patterns remain apparent in Manta predictions even at reduced training depth.

### FigureS6

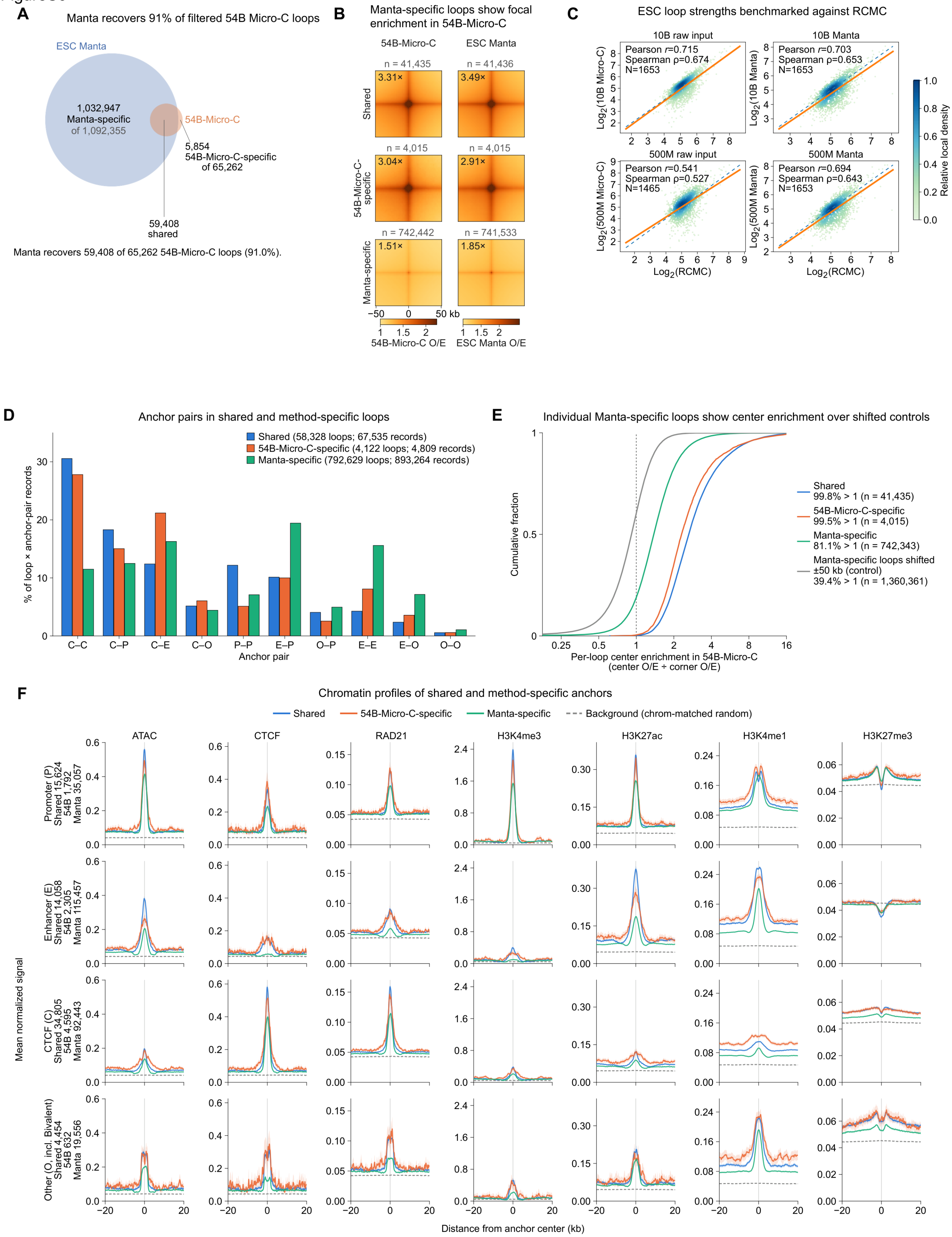

A
Manta recovers 91% of filtered 54B Micro-C loops
ESC Manta
1,032,947
Manta-specific
of 1,092,355
54B-Micro-C
5,854
54B-Micro-C-specific
of 65,262
59,408
shared
Manta recovers 59,408 of 65,262 54B-Micro-C loops (91.0%).

B
Manta-specific loops show focal enrichment in 54B-Micro-C
54B-Micro-C
ESC Manta
Shared
n = 41,435
3.31×
n = 41,436
3.49×
54B-Micro-C-specific
n = 4,015
3.04×
n = 4,015
2.91×
Manta-specific
n = 742,442
1.51×
n = 741,533
1.85×
−50 0 50 kb
1 1.5 2
54B-Micro-C O/E
1 1.5 2
ESC Manta O/E

C
ESC loop strengths benchmarked against RCMC
10B raw input
Pearson *r*=0.715
Spearman ρ=0.674
N=1653
$Log_2$(10B Micro-C)
2 3 4 5 6 7 8
2 3 4 5 6 7 8
10B Manta
Pearson *r*=0.703
Spearman ρ=0.653
N=1653
$Log_2$(10B Manta)
3 4 5 6 7 8
3 4 5 6 7 8
500M raw input
Pearson *r*=0.541
Spearman ρ=0.527
N=1465
$Log_2$(500M Micro-C)
2 3 4 5 6 7 8 9
2 3 4 5 6 7 8 9
$Log_2$(RCMC)
500M Manta
Pearson *r*=0.694
Spearman ρ=0.643
N=1653
$Log_2$(500M Manta)
2 3 4 5 6 7 8
3 4 5 6 7 8
$Log_2$(RCMC)
Relative local density
0.0 0.2 0.4 0.6 0.8 1.0

D
Anchor pairs in shared and method-specific loops
Shared (58,328 loops; 67,535 records)
54B-Micro-C-specific (4,122 loops; 4,809 records)
Manta-specific (792,629 loops; 893,264 records)
% of loop × anchor-pair records
0 10 20 30
C–C C–P C–E C–O P–P E–P O–P E–E E–O O–O
Anchor pair

E
Individual Manta-specific loops show center enrichment over shifted controls
Cumulative fraction
0 0.5 1
0.25 0.5 1 2 4 8 16
Per-loop center enrichment in 54B-Micro-C
(center O/E ÷ corner O/E)
Shared
99.8% > 1 (n = 41,435)
54B-Micro-C-specific
99.5% > 1 (n = 4,015)
Manta-specific
81.1% > 1 (n = 742,343)
Manta-specific loops shifted ±50 kb (control)
39.4% > 1 (n = 1,360,361)

F
Chromatin profiles of shared and method-specific anchors
Shared
54B-Micro-C-specific
Manta-specific
Background (chrom-matched random)
ATAC
CTCF
RAD21
H3K4me3
H3K27ac
H3K4me1
H3K27me3
Mean normalized signal
Promoter (P)
Shared 15,624
54B 1,792
Manta 35,057
Enhancer (E)
Shared 14,058
54B 2,305
Manta 115,457
CTCF (C)
Shared 34,805
54B 4,595
Manta 92,443
Other (O, incl. Bivalent)
Shared 4,454
54B 632
Manta 19,556
0.0 0.2 0.4 0.6
0.0 0.2 0.4 0.6
0.00 0.05 0.10 0.15
0.0 0.8 1.6 2.4
0.00 0.15 0.30
0.00 0.08 0.16 0.24
0.00 0.02 0.04 0.06
−20 0 20
Distance from anchor center (kb)

**Figure S6. Comparison of Manta loops with an independent pooled mouse ESC Micro-C dataset (54-billion-contact Micro-C) and RCMC. Related to Figure 3.**

**(A)** Venn diagram comparing ESC loops identified in Manta maps and pooled public mouse ESC Micro-C data (54-billion-contact Micro-C). Numbers indicate 1,092,355 Manta loops, 65,262 filtered 54-billion-contact Micro-C loops, 59,408 shared loops, 1,032,947 Manta-specific loops and 5,854 54-billion-contact Micro-C-specific loops. Manta recovered 91.0% of the filtered reference loops.

**(B)** Observed-to-expected (O/E) pileups of shared, 54-billion-contact Micro-C-specific and Manta-specific loops in 54-billion-contact Micro-C data and Manta-predicted maps. Values at the upper left indicate central enrichment . Pileups include evaluable loops spanning 100–900 kb, with n reported separately for each contact map. Manta-specific loops show focal enrichment in the independent 54-billion-contact Micro-C data, although weaker than shared loops, providing aggregate experimental support for these predicted interactions.

**(C)** Comparison of ESC loop-strength estimates ($\log_2$ observed/expected) in RCMC with those in measured Micro-C or Manta-predicted maps from 10-billion- and 500-million-contact Micro-C datasets. Pearson r, Spearman $\rho$ and the number of loops (N) are shown in each panel. Color indicates relative local point density, the orange line shows the fitted linear relationship and the dashed line indicates equality between the two estimates. At 500 million contacts, Manta predictions retain stronger agreement with RCMC than raw Micro-C. Correlations were calculated using loops with positive, finite strength values in both maps. At 500M depth, 188 loops with zero raw Micro-C signal were excluded, leaving 1,465 evaluable loops. The separate common-loop analysis in Figure 3G retains zero values using a pseudocount.

**(D)** Anchor-pair composition of shared, 54-billion-contact Micro-C-specific and Manta-specific loops. Anchors are classified as CTCF (C), promoter (P), enhancer (E) or other (O). Percentages are calculated over classified loop-anchor-pair annotation records (loop × anchor-code rows). Manta-specific loops have higher proportions of enhancer-associated interactions, particularly enhancer-promoter and enhancer-other interactions, whereas shared loops contain higher proportions of CTCF-CTCF and promoter-promoter interactions.

**(E)** Cumulative distributions of focal enrichment at Manta-specific loop positions and control positions shifted by ±50 kb in the independent 54-billion-contact Micro-C map. Focal enrichment was defined as the central observed/expected (O/E) signal divided by the corner background. Enrichment exceeded 1 for 81.1% of evaluable Manta-specific loops, compared with 39.4% of shifted control positions, providing experimental support for the presence of focal contacts at Manta-specific loop positions.

**(F)** Aggregate ATAC-seq, CTCF, RAD21, H3K4me3, H3K27ac, H3K4me1 and H3K27me3 profiles (±20 kb) at promoter (P), enhancer (E), CTCF (C) and other (O) anchors of shared, 54-billion-contact Micro-C-specific and Manta-specific loops, together with a random background. The number of anchors in each category is indicated on the left. Manta-specific anchors show epigenomic signatures consistent with their annotations and broadly similar to those of shared-loop anchors.

### FigureS7

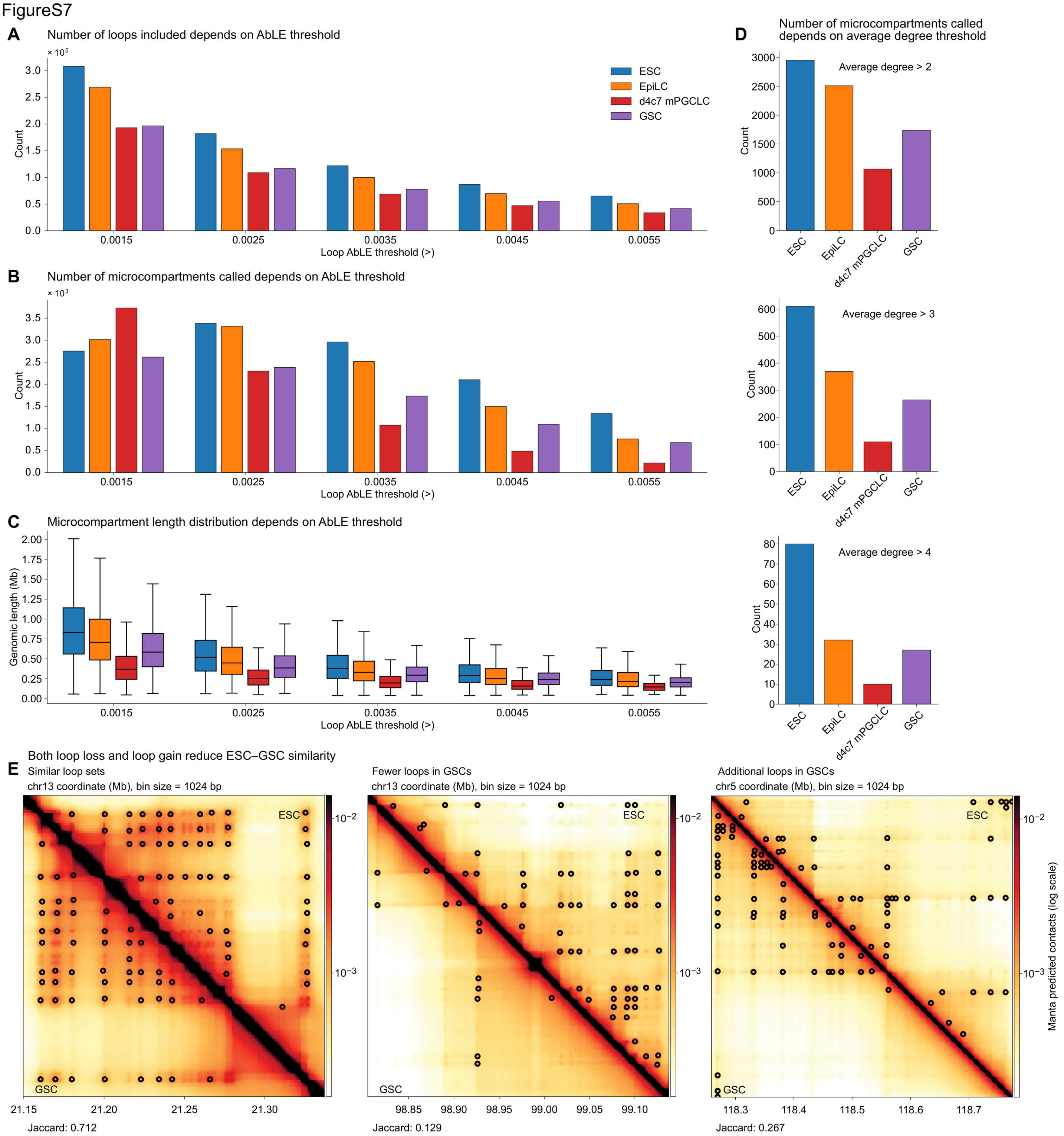


A
Number of loops included depends on AbLE threshold
× $10^5$
Count
3.0
2.5
2.0
1.5
1.0
0.5
0.0
0.0015
0.0025
0.0035
0.0045
0.0055
Loop AbLE threshold (>)
ESC
EpiLC
d4c7 mPGCLC
GSC
B
Number of microcompartments called depends on AbLE threshold
× $10^3$
Count
3.5
3.0
2.5
2.0
1.5
1.0
0.5
0.0
0.0015
0.0025
0.0035
0.0045
0.0055
Loop AbLE threshold (>)
C
Microcompartment length distribution depends on AbLE threshold
Genomic length (Mb)
2.00
1.75
1.50
1.25
1.00
0.75
0.50
0.25
0.00
0.0015
0.0025
0.0035
0.0045
0.0055
Loop AbLE threshold (>)
D
Number of microcompartments called depends on average degree threshold
Average degree > 2
Count
3000
2500
2000
1500
1000
500
0
ESC
EpiLC
d4c7 mPGCLC
GSC
Average degree > 3
Count
600
500
400
300
200
100
0
ESC
EpiLC
d4c7 mPGCLC
GSC
Average degree > 4
Count
80
70
60
50
40
30
20
10
0
ESC
EpiLC
d4c7 mPGCLC
GSC
E
Both loop loss and loop gain reduce ESC–GSC similarity
Similar loop sets
chr13 coordinate (Mb), bin size = 1024 bp
ESC
GSC
21.15
21.20
21.25
21.30
$10^{-2}$
$10^{-3}$
Jaccard: 0.712
Fewer loops in GSCs
chr13 coordinate (Mb), bin size = 1024 bp
ESC
GSC
98.85
98.90
98.95
99.00
99.05
99.10
$10^{-2}$
$10^{-3}$
Jaccard: 0.129
Additional loops in GSCs
chr5 coordinate (Mb), bin size = 1024 bp
ESC
GSC
118.3
118.4
118.5
118.6
118.7
$10^{-2}$
$10^{-3}$
Manta predicted contacts (log scale)
Jaccard: 0.267

**Figure S7. GELADA microcompartment calls across AbLE and average-degree thresholds. Related to Figure 4.**

**(A)** Number of Manta-predicted loops retained at AbLE thresholds >0.0015, >0.0025, >0.0035, >0.0045 and >0.0055 in each germline cell type. Higher thresholds restrict the analysis to stronger loops.

**(B)** Number of microcompartments identified by GELADA using the loop sets retained at each AbLE threshold in (A), assessing the sensitivity of microcompartment detection to the loop-strength cutoff.

**(C)** Distributions of microcompartment genomic spans across AbLE thresholds and cell types. At the threshold used for the main analysis (>0.0035), microcompartments are larger in ESCs and EpiLCs, smallest in d4c7 mPGCLCs and intermediate in GSCs.

**(D)** Number of microcompartments identified by GELADA at average-degree thresholds of >2, >3 and >4. Average degree is the mean number of loop connections per anchor within a cluster; higher thresholds require more densely connected clusters. The main-text analysis uses an average-degree threshold >2.

**(E)** Representative ESC-defined microcompartment regions compared between ESCs and GSCs using Manta contact maps, with called loops marked by dots. ESC maps are shown in the upper-right triangle and GSC maps in the lower-left triangle. From left to right, examples show similar loop content (Jaccard index 0.712), loss of loops in GSCs (0.129), and additional loops in GSCs (0.267). Each region is shown with 10-kb flanking sequence.

FigureS8

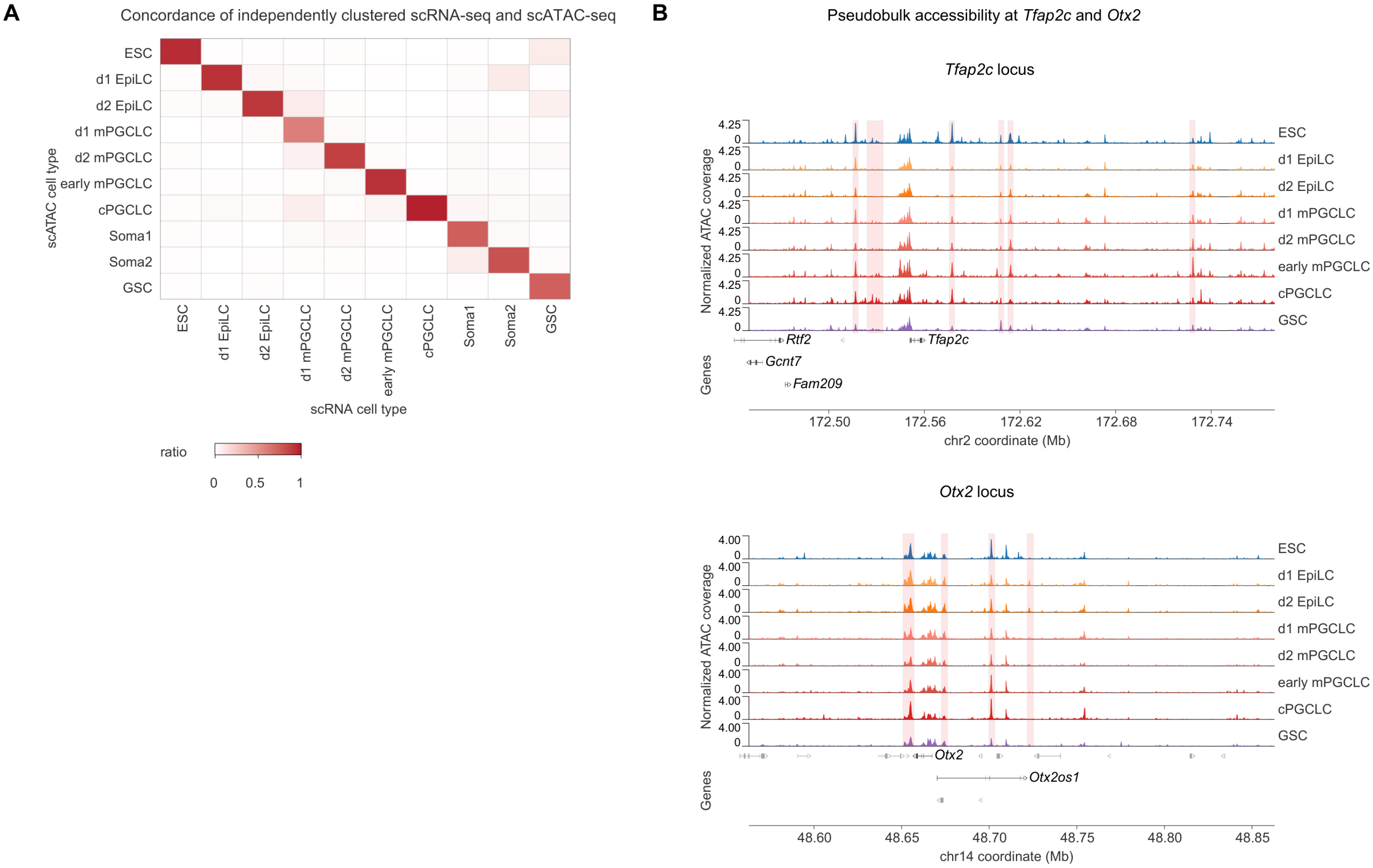



**Figure S8. Quality control and annotation of the single-cell multiome atlas. Related to Figure 5.**

**(A)** Cross-modality agreement between scATAC-seq and scRNA-seq cell-type annotations. Each entry shows the fraction of cells bearing a given scRNA-seq annotation that received the indicated scATAC-seq annotation. The strong near-diagonal pattern indicates high agreement between the two modalities.

**(B)** Normalized pseudobulk scATAC-seq coverage at the *Tfap2c* and *Otx2* loci across the developmental series. Profiles aggregate single-cell accessibility data and illustrate cell-state-dependent chromatin accessibility at these germ-cell regulatory loci. Shaded regions highlight peaks showing dynamic accessibility across cell states.

### FigureS9

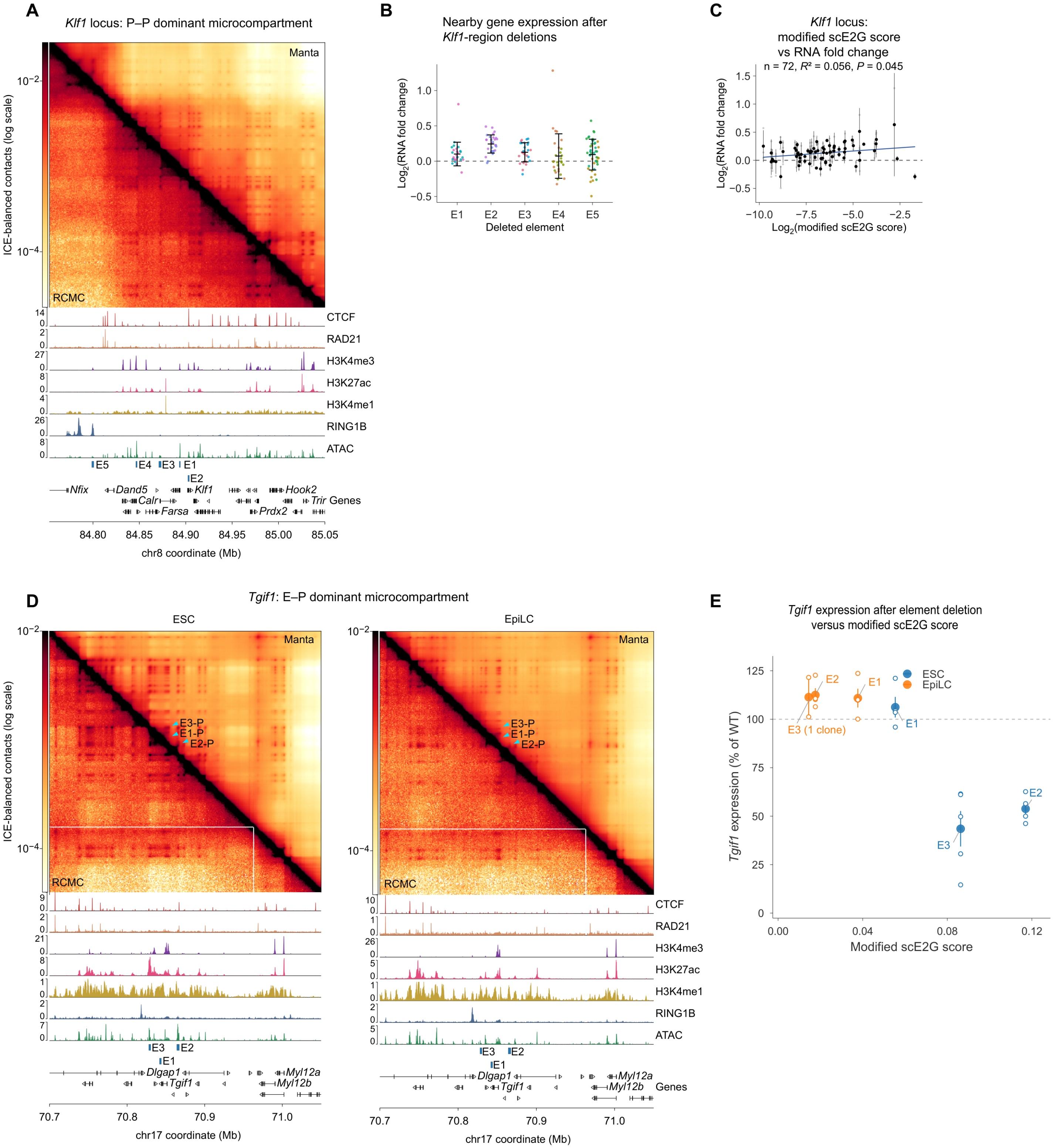


A
*Klf1* locus: P–P dominant microcompartment
ICE-balanced contacts (log scale)
$10^{-2}$
$10^{-4}$
Manta
RCMC
14 0 CTCF
2 0 RAD21
27 0 H3K4me3
8 0 H3K27ac
4 0 H3K4me1
26 0 RING1B
8 0 ATAC
E5 E4 E3 E1
E2
*Nfix* *Dand5* *Klf1* *Hook2*
*Calr* *Trir* Genes
*Farsa* *Prdx2*
84.80 84.85 84.90 84.95 85.00 85.05
chr8 coordinate (Mb)
B
Nearby gene expression after *Klf1*-region deletions
$Log_2$(RNA fold change)
1.0
0.5
0.0
−0.5
E1 E2 E3 E4 E5
Deleted element
C
*Klf1* locus: modified scE2G score vs RNA fold change
n = 72, $R^2$ = 0.056, $P$ = 0.045
$Log_2$(RNA fold change)
1.5
1.0
0.5
0.0
−0.5
−10.0 −7.5 −5.0 −2.5
$Log_2$(modified scE2G score)
D
*Tgif1*: E–P dominant microcompartment
ESC
ICE-balanced contacts (log scale)
$10^{-2}$
$10^{-4}$
Manta
E3-P
E1-P
E2-P
RCMC
9 0
2 0
21 0
8 0
1 0
2 0
7 0
E3 E2
E1
*Dlgap1* *Myl12a*
*Tgif1* *Myl12b*
70.7 70.8 70.9 71.0
chr17 coordinate (Mb)
EpiLC
$10^{-2}$
$10^{-4}$
Manta
E3-P
E1-P
E2-P
RCMC
10 0 CTCF
1 0 RAD21
26 0 H3K4me3
5 0 H3K27ac
1 0 H3K4me1
2 0 RING1B
5 0 ATAC
E3 E2
E1
*Dlgap1* *Myl12a*
*Tgif1* *Myl12b* Genes
70.7 70.8 70.9 71.0
chr17 coordinate (Mb)
E
*Tgif1* expression after element deletion versus modified scE2G score
*Tgif1* expression (% of WT)
125
100
75
50
25
0
ESC
EpiLC
E2
E1
E3 (1 clone)
E1
E2
E3
0.00 0.04 0.08 0.12
Modified scE2G score

**Figure S9. Additional regulatory-element perturbations at the *Klf1* and *Tgif1* loci. Related to Figure 5.**

**(A)** Manta-predicted (upper-right triangle) and RCMC (lower-left triangle) contact maps of the *Klf1* promoter-promoter-dominant microcompartment in ESCs. Deleted elements E1-E5 are indicated, with CTCF, RAD21, H3K4me3, H3K27ac, H3K4me1, RING1B and ATAC-seq tracks shown below.

**(B)** Per-clone transcriptional responses to deletion of five *Klf1*-region regulatory elements spanning promoter-proximal sites and enhancers (E1-E5). Points represent clone-target-gene measurements; bars show the mean ± s.d. for each deletion. RNA effects are shown as $\log_2$(WT/KO expression), so positive values indicate reduced expression after deletion. The deletions generally produce modest changes in nearby gene expression.

**(C)** Relationship between $\log_2$-transformed Micro-C-integrated scE2G scores and RNA expression effects, expressed as $\log_2$(WT/KO), for Klf1-region perturbation pairs ($n = 72$). The fitted linear relationship, $R^2$ (0.056) and $P$ value (0.045) are shown. The scores show only a weak association with transcriptional responses.

**(D)** Manta-predicted (upper-right triangle) and RCMC (lower-left triangle) contact maps of the *Tgif1* enhancer-promoter-dominant microcompartment in ESCs and EpiLCs, with deleted elements E1-E3 and matched epigenomic tracks. The microcompartment is prominent in ESCs but attenuated in EpiLCs.

**(E)** *Tgif1* expression (% of wild type) following deletion of E1–E3, plotted against the modified scE2G score in ESCs and EpiLCs. Small open points represent individual biological replicates, whereas large filled points indicate their mean, with error bars showing s.e.m. The EpiLC E3 condition was assessed using one independent clone, as indicated. The dashed line marks the wild-type level. Deletions generally have stronger effects in ESCs, consistent with the more prominent microcompartment in ESCs.

### FigureS10

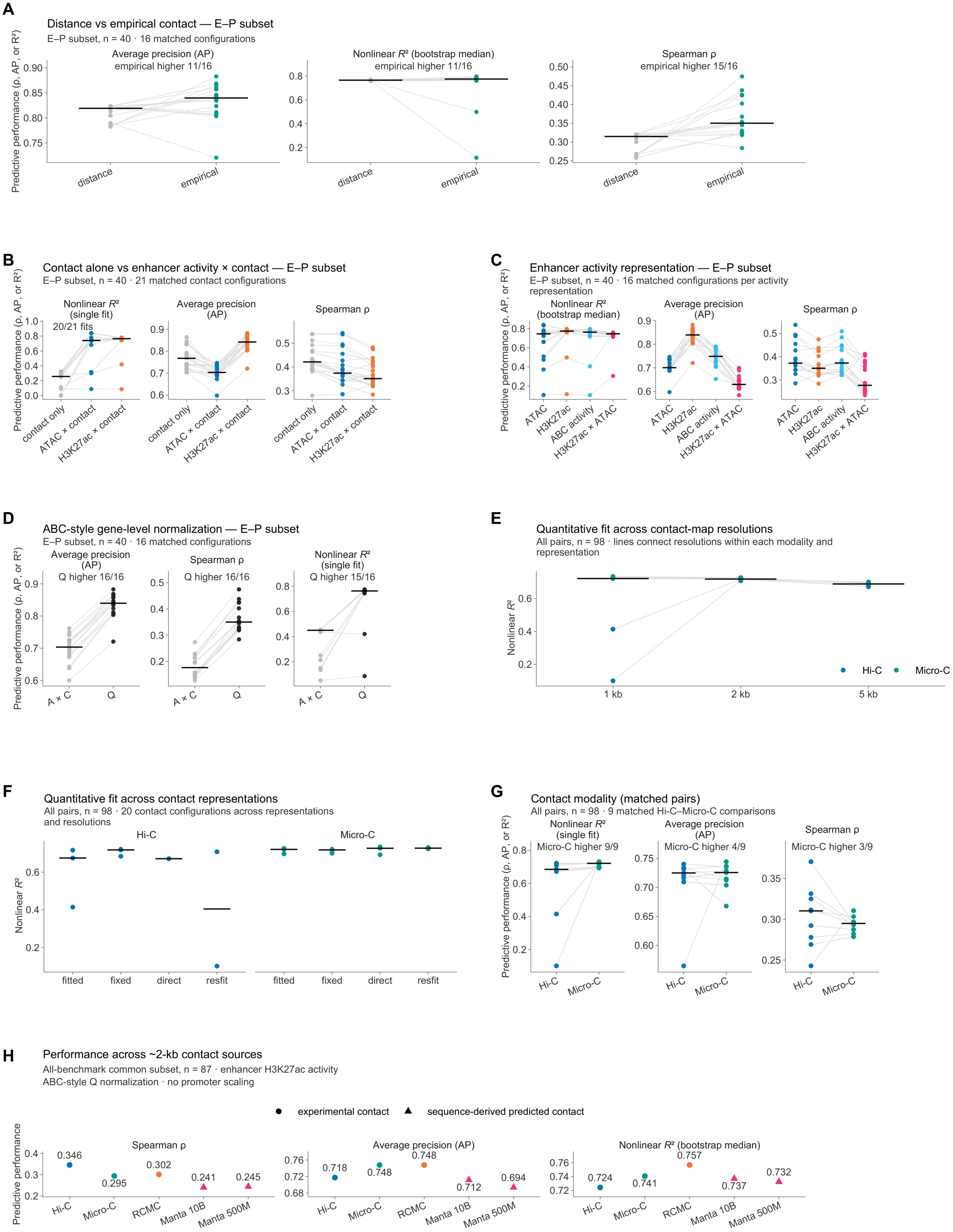

A
Distance vs empirical contact — E–P subset
E–P subset, n = 40 · 16 matched configurations
Predictive performance (ρ, AP, or $R^2$)
Average precision (AP)
empirical higher 11/16
0.90
0.85
0.80
0.75
distance
empirical
Nonlinear $R^2$ (bootstrap median)
empirical higher 11/16
0.8
0.6
0.4
0.2
distance
empirical
Spearman ρ
empirical higher 15/16
0.50
0.45
0.40
0.35
0.30
0.25
distance
empirical

B
Contact alone vs enhancer activity × contact — E–P subset
E–P subset, n = 40 · 21 matched contact configurations
Predictive performance (ρ, AP, or $R^2$)
Nonlinear $R^2$ (single fit)
20/21 fits
1.0
0.8
0.6
0.4
0.2
0.0
contact only
ATAC × contact
H3K27ac × contact
Average precision (AP)
0.9
0.8
0.7
0.6
contact only
ATAC × contact
H3K27ac × contact
Spearman ρ
0.5
0.4
0.3
contact only
ATAC × contact
H3K27ac × contact

C
Enhancer activity representation — E–P subset
E–P subset, n = 40 · 16 matched configurations per activity representation
Predictive performance (ρ, AP, or $R^2$)
Nonlinear $R^2$ (bootstrap median)
0.8
0.6
0.4
0.2
ATAC
H3K27ac
ABC activity
H3K27ac × ATAC
Average precision (AP)
0.9
0.8
0.7
0.6
ATAC
H3K27ac
ABC activity
H3K27ac × ATAC
Spearman ρ
0.5
0.4
0.3
ATAC
H3K27ac
ABC activity
H3K27ac × ATAC

D
ABC-style gene-level normalization — E–P subset
E–P subset, n = 40 · 16 matched configurations
Predictive performance (ρ, AP, or $R^2$)
Average precision (AP)
Q higher 16/16
0.9
0.8
0.7
0.6
A × C
Q
Spearman ρ
Q higher 16/16
0.5
0.4
0.3
0.2
A × C
Q
Nonlinear $R^2$ (single fit)
Q higher 15/16
0.8
0.6
0.4
0.2
A × C
Q

E
Quantitative fit across contact-map resolutions
All pairs, n = 98 · lines connect resolutions within each modality and representation
Nonlinear $R^2$
0.6
0.4
0.2
1 kb
2 kb
5 kb
Hi-C
Micro-C

F
Quantitative fit across contact representations
All pairs, n = 98 · 20 contact configurations across representations and resolutions
Nonlinear $R^2$
0.6
0.4
0.2
Hi-C
fitted
fixed
direct
resfit
Micro-C
fitted
fixed
direct
resfit

G
Contact modality (matched pairs)
All pairs, n = 98 · 9 matched Hi-C–Micro-C comparisons
Predictive performance (ρ, AP, or $R^2$)
Nonlinear $R^2$ (single fit)
Micro-C higher 9/9
0.8
0.6
0.4
0.2
Hi-C
Micro-C
Average precision (AP)
Micro-C higher 4/9
0.75
0.70
0.65
0.60
Hi-C
Micro-C
Spearman ρ
Micro-C higher 3/9
0.35
0.30
0.25
Hi-C
Micro-C

H
Performance across ~2-kb contact sources
All-benchmark common subset, n = 87 · enhancer H3K27ac activity
ABC-style Q normalization · no promoter scaling
experimental contact
sequence-derived predicted contact
Predictive performance
Spearman ρ
0.4
0.3
0.2
0.346
0.295
0.302
0.241
0.245
Hi-C
Micro-C
RCMC
Manta 10B
Manta 500M
Average precision (AP)
0.76
0.72
0.68
0.718
0.748
0.748
0.712
0.694
Hi-C
Micro-C
RCMC
Manta 10B
Manta 500M
Nonlinear $R^2$ (bootstrap median)
0.76
0.74
0.72
0.724
0.741
0.757
0.737
0.732
Hi-C
Micro-C
RCMC
Manta 10B
Manta 500M

**Figure S10. Robustness of regulatory-element dependence models across perturbation subsets and 3D contact representations. Related to Figure 6.**

**(A)** Contribution of empirical contact in the enhancer-element-gene (E-P) subset. Distance-based expected contact and empirical contact were compared across 16 matched configurations using 40 E-P pairs, extending Figure 6C to enhancer-element perturbations alone. Empirical contact improved Average Precision in 11 of 16 configurations (median $\Delta\mathrm{AP} = +0.028$), Spearman correlation in 15 of 16 (median $\Delta\rho = +0.049$), and nonlinear $R^2$ in 11 of 16. Points, connecting lines and median bars are as in Figure 6C.

**(B)** Effect of enhancer-activity weighting in the E-P subset ($n = 40$; 21 matched contact configurations). Contact-only scores were compared with ATAC- and H3K27ac-weighted contact scores. Compared with Figure 6D, the E-P subset included one additional configuration (2-kb Hi-C), which was evaluable for all 40 E-P pairs but not all 98 pairs in the full benchmark. Activity weighting improved nonlinear $R^2$, and H3K27ac-weighted contact improved Average Precision, whereas Spearman correlation did not improve consistently. Thus, activity weighting primarily enhanced quantitative fit and classification rather than rank ordering.

**(C)** Comparison of enhancer-activity representations in the E-P subset ($n = 40$; 16 matched configurations per representation). ATAC, H3K27ac, the ABC-style geometric mean $\sqrt{(\mathrm{H3K27ac} \times \mathrm{ATAC})}$ and the H3K27ac × ATAC product were evaluated using nonlinear $R^2$, Average Precision and Spearman $\rho$. H3K27ac provided the strongest quantitative fit and classification performance, consistent with the full-benchmark analysis in Figure 6E.

**(D)** Contribution of gene-level normalization in the E-P subset. The unnormalized activity-by-contact score (A × C) was compared with the gene-normalized contribution Q across 16 matched configurations ($n = 40$ E-P pairs). Normalization improved both Average Precision and Spearman correlation in all 16 configurations (median $\Delta\mathrm{AP} = +0.123$ and median $\Delta\rho = +0.183$), and nonlinear $R^2$ in 15 of 16. These results extend the benefit of relative regulatory-input normalization observed in Figure 6F to enhancer-element perturbations alone.

**(E)** Effect of contact-map resolution on quantitative fit. Nonlinear $R^2$ was evaluated across 20 contact configurations using all 98 perturbation-gene pairs. Each point represents one configuration, with lines connecting different resolutions of the same contact modality and representation. Black bars indicate medians. The 2-kb resolution outperformed 5 kb in all five matched comparisons, but showed no consistent advantage over 1 kb.

**(F)** Effect of contact representation on quantitative fit. Nonlinear $R^2$ was compared across 20 configurations using all 98 perturbation-gene pairs, comprising the 16 fitted, fixed and resfit configurations in Figure 6B plus four configurations using directly measured contact values (six fitted, six fixed, four resfit and four direct). Performance was generally similar across representations, with the lowest-performing configurations confined to Hi-C, particularly resolution-specific refitting. The 5-kb resfit configuration was omitted because it is equivalent to fitted 5 kb.

**(G)** Matched comparison of Hi-C and Micro-C contact information. Hi-C and Micro-C were compared at the same representation and resolution across nine matched configurations using all 98 perturbation-gene pairs. Micro-C yielded higher nonlinear $R^2$ in all nine comparisons (sign-flip $P = 0.0039$), but higher Average Precision in only four and higher Spearman $\rho$ in only three. Thus, the advantage of Micro-C in quantitative fit did not consistently extend to classification or rank ordering.

**(H)** Comparison of prediction performance across measured and Manta-predicted contact sources. Five approximately 2-kb contact sources were evaluated on the same 87 perturbation-gene pairs, as direct 2-kb Hi-C yielded positive, evaluable scores for only 87 of the original 98 pairs. This common subset was used for all five sources to ensure a matched comparison. Enhancer H3K27ac activity and ABC-style Q normalization were used without promoter-feature terms. Circles represent measured Hi-C, Micro-C and RCMC at 2-kb resolution, whereas triangles represent Manta predictions at 2,048-bp resolution from models trained on 10-billion-contact or 500-million-contact Micro-C datasets. Hi-C gave the highest Spearman correlation (0.346), Micro-C and RCMC gave equally high Average Precision (0.748), and RCMC gave the highest nonlinear $R^2$ (0.757). Differences were modest and depended on the evaluation metric, with no single contact source performing best across all endpoints.

### FigureS11

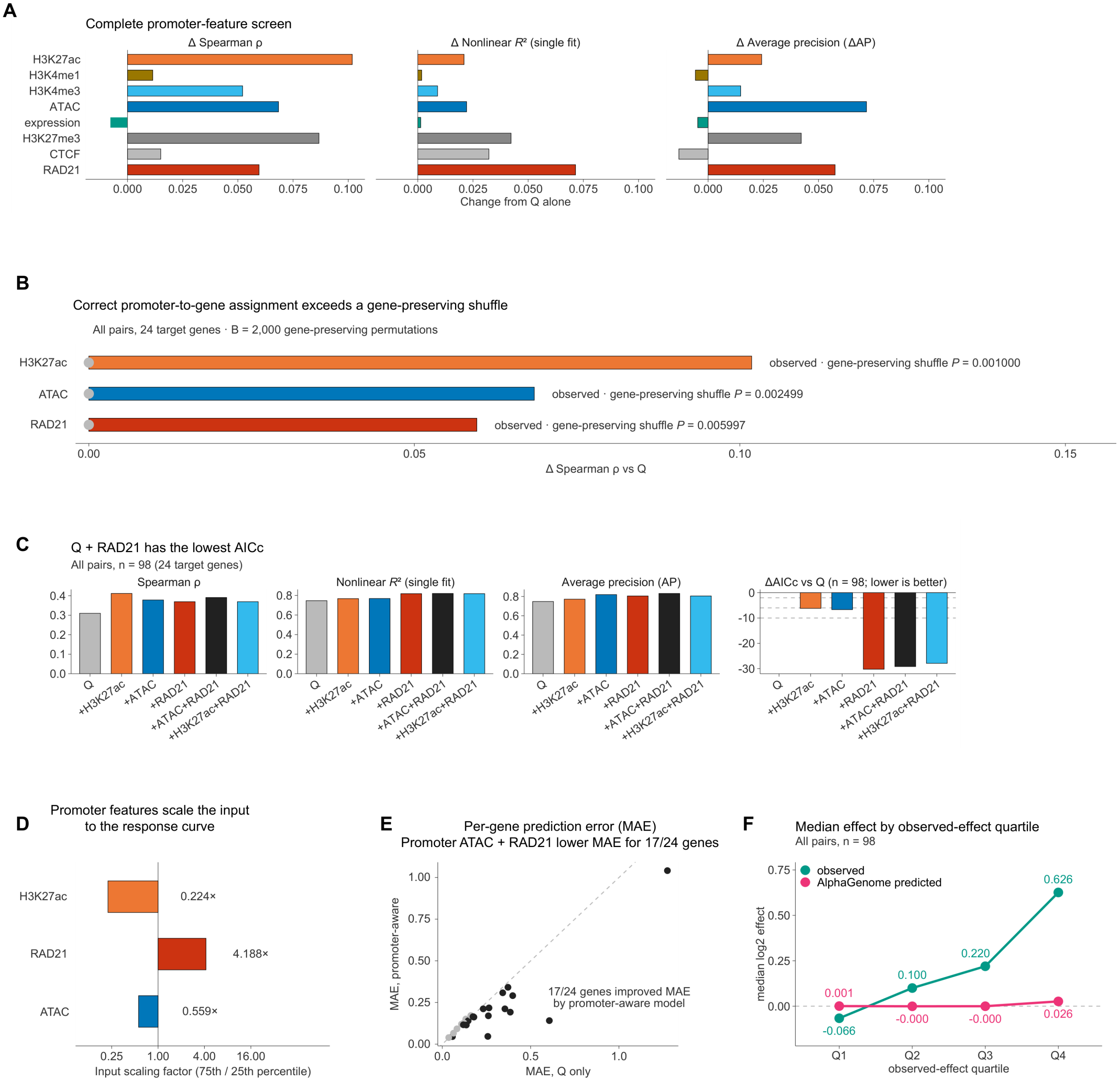


A
Complete promoter-feature screen
Δ Spearman ρ
Δ Nonlinear $R^2$ (single fit)
Δ Average precision (ΔAP)
H3K27ac
H3K4me1
H3K4me3
ATAC
expression
H3K27me3
CTCF
RAD21
0.000 0.025 0.050 0.075 0.100
0.000 0.025 0.050 0.075 0.100
0.000 0.025 0.050 0.075 0.100
Change from Q alone

B
Correct promoter-to-gene assignment exceeds a gene-preserving shuffle
All pairs, 24 target genes · B = 2,000 gene-preserving permutations
H3K27ac
observed · gene-preserving shuffle $P$ = 0.001000
ATAC
observed · gene-preserving shuffle $P$ = 0.002499
RAD21
observed · gene-preserving shuffle $P$ = 0.005997
0.00 0.05 0.10 0.15
Δ Spearman ρ vs Q

C
Q + RAD21 has the lowest AICc
All pairs, n = 98 (24 target genes)
Spearman ρ
0.4 0.3 0.2 0.1 0.0
Q
+H3K27ac
+ATAC
+RAD21
+ATAC+RAD21
+H3K27ac+RAD21
Nonlinear $R^2$ (single fit)
0.8 0.6 0.4 0.2 0.0
Q
+H3K27ac
+ATAC
+RAD21
+ATAC+RAD21
+H3K27ac+RAD21
Average precision (AP)
0.8 0.6 0.4 0.2 0.0
Q
+H3K27ac
+ATAC
+RAD21
+ATAC+RAD21
+H3K27ac+RAD21
ΔAICc vs Q (n = 98; lower is better)
0 -10 -20 -30
Q
+H3K27ac
+ATAC
+RAD21
+ATAC+RAD21
+H3K27ac+RAD21

D
Promoter features scale the input to the response curve
H3K27ac
0.224×
RAD21
4.188×
ATAC
0.559×
0.25 1.00 4.00 16.00
Input scaling factor (75th / 25th percentile)

E
Per-gene prediction error (MAE)
Promoter ATAC + RAD21 lower MAE for 17/24 genes
MAE, promoter-aware
1.00 0.75 0.50 0.25 0.00
17/24 genes improved MAE by promoter-aware model
0.0 0.5 1.0
MAE, Q only

F
Median effect by observed-effect quartile
All pairs, n = 98
observed
AlphaGenome predicted
median log2 effect
0.75 0.50 0.25 0.00
-0.066
0.100
0.220
0.626
0.001
-0.000
-0.000
0.026
Q1 Q2 Q3 Q4
observed-effect quartile

**Figure S11. Promoter-feature contributions, model robustness and AlphaGenome effect-size prediction. Related to Figure 6.**

**(A)** Systematic evaluation of promoter features beyond gene-normalized regulatory input. Eight promoter-associated features were individually incorporated into the Q-based model using all 98 perturbation-gene pairs across 24 target genes. Bars show changes in Spearman $\rho$, nonlinear $R^2$ and Average Precision relative to Q alone. Promoter H3K27ac provided the largest improvement in rank correlation, ATAC in classification and RAD21 in quantitative fit, identifying complementary aspects of promoter state associated with regulatory-element dependence.

**(B)** Gene-level permutation analysis of promoter-feature contributions. Promoter-feature values were shuffled among the 24 target genes across 2,000 permutations, with all perturbations of a given gene receiving the same shuffled value. Bars show the observed improvement in Spearman $\rho$ relative to Q alone, and gray points indicate the permutation-null reference ($\Delta\rho = 0$). Improvements with the correct assignments exceeded those obtained by shuffling for H3K27ac ($P = 0.001000$), ATAC ($P = 0.002499$) and RAD21 ($P = 0.005997$; one-sided empirical permutation tests). These results support the contribution of gene-specific promoter information beyond relative regulatory input.

**(C)** In-sample model performance and support after accounting for additional parameters. Spearman $\rho$, nonlinear $R^2$, Average Precision, and the change in the corrected Akaike information criterion (ΔAICc) relative to Q alone were compared across promoter-aware models using all 98 perturbation-gene pairs from 24 target genes. AICc was calculated using n = 98 pairs and was interpreted as a descriptive in-sample measure because multiple pairs shared the same target gene.

**(D)** Model-derived scaling of regulatory input by individual promoter features. For each single-feature promoter-aware model (Q + H3K27ac, Q + ATAC, or Q + RAD21), the multiplicative change in the linear-scale model predictor was calculated between the 25th and 75th percentiles of the corresponding promoter feature across 24 target genes, holding Q constant. The resulting input scaling factors were 0.224 for H3K27ac, 0.559 for ATAC, and 4.188 for RAD21. Values below or above one indicate reduced or increased model input, respectively, rather than fold changes in predicted transcriptional responses.

**(E)** In-sample prediction error across target genes. Per-gene mean absolute error (MAE) was compared between the Q-only and final promoter-aware models across 24 target genes. Each point represents one target gene, and the dashed identity line indicates equal error between models. Incorporating promoter ATAC and RAD21 reduced MAE for 17 of 24 genes, showing that improved quantitative fit within the fitting dataset extended across most target genes.

**(F)** Zero-shot AlphaGenome predictions across the experimentally observed effect-size range. All 98 perturbation-gene pairs were grouped into quartiles according to their measured $\log_2$ expression effects, and median observed and predicted effects were calculated within each quartile. Lines connect the quartile medians for each series. AlphaGenome predictions remained close to zero across the observed-effect range; even in the highest quartile, the median predicted effect was 0.026 compared with a median observed effect of 0.626. Predictions were obtained without task-specific fine-tuning or recalibration, as in Figure 6J.

### METHODS

#### Cell lines

Mouse embryonic stem cells (mESCs) were BVSC BDF1-2-1 cells,[2] which carry the *Blimp1*-mVenus and *Stella*-ECFP reporter transgenes[3] in a DBA/2 × C57BL/6 (BDF1) background; this line is referred to as BDF121. Germline stem cells (GSCs) were AAG GSC2 cell line,[4] which carry the *Acrosin*-EGFP and *Actb*-EGFP transgenes[5] in a 129Sv × C57BL/6 background and were originally derived from P7 spermatogonia; this line is referred to as AAG. m220-5 feeder cells, a mitomycin C-resistant subclone[6] of the m220 stromal line that expresses a membrane-bound form of stem cell factor (SCF),[7] and mouse embryonic fibroblasts (MEFs) prepared from E12.5 ICR fetuses were used both as feeder layers and, after mitomycin C treatment, as somatic reference cell types for Micro-C.

#### Culture of mESCs

mESCs were maintained in feeder-free conditions in N2B27 medium supplemented with PD0325901 (0.4 µM; Stemgent, cat. no. 04-0006), CHIR99021 (3 µM; BioVision, cat. no. 4423) and LIF (1,000 U/mL; Merck Millipore, cat. no. ESG1107) ("2i/LIF") on 12-well plates coated with poly-L-ornithine (0.01%; Sigma-Aldrich, cat. no. P3655) and laminin (Corning, cat. no. 354232), at 37 °C and 5% CO2, as described previously.[2,8,9,10]

#### Induction of EpiLCs and mPGCLCs

Epiblast-like cells (EpiLCs) were induced by plating mESCs on plates coated with human plasma fibronectin (16.7 µg/mL; Merck Millipore, cat. no. FC010) in N2B27 containing activin A (20 ng/mL; PeproTech, cat. no. 120-14), bFGF (12 ng/mL; Invitrogen, cat. no. 13256029) and KnockOut Serum Replacement (KSR, 1%; Gibco, cat. no. 10828028) with $8 \times 10^4$ cells seeded per well, as described.[8,9] Primordial germ cell-like cells (mPGCLCs) were induced from day-2 EpiLCs with $4 \times 10^3$ cells seeded per well in floating culture in Nunclon Sphera 96-well U-bottom microplates (Nunc, cat. no. 174925) in GMEM (Thermo Fisher Scientific, cat. no. 11710035) supplemented with 15% KSR, 0.1 mM non-essential amino acids (Thermo Fisher Scientific, cat. no. 11140-050), 1 mM sodium pyruvate (Thermo Fisher Scientific, cat. no. 11360-070), 0.1 mM 2-mercaptoethanol, penicillin-streptomycin, 2 mM L-glutamine, BMP4 (500 ng/mL; R&D Systems, cat. no. 314BP01M), LIF (1,000 U/mL), SCF (100 ng/mL; R&D Systems, cat. no. 455MC) and EGF (50 ng/mL; R&D Systems, cat. no. 2028EG). Cytokines were reconstituted as single-use aliquots in protein low-binding tubes (Eppendorf, cat. no. 0030108442). mPGCLC induction efficiency was measured by flow cytometry of day-4 aggregates and expressed as the percentage of mPGCLCs among aggregate cells; for each deletion the value was divided by the wild-type value obtained in the same induction batch, and t he resulting ratios were summarized as mean ± s.e.m. across induction measurements, with individual measurements shown as points. Some clones were assessed in more than one induction batch.

#### Expansion culture of mPGCLCs

Day-4 mPGCLC aggregates were dissociated with TrypLE Express (Gibco, cat. no. 12604-021) for 10 min at 37 °C with vigorous pipetting, and *Blimp1*-mVenus-positive (BV+) cells were isolated by fluorescence-activated cell sorting (FACS) Aria4 (BD). Sorted mPGCLCs were expanded for 7 days (d4c7 mPGCLCs) on mitomycin C-treated m220-5 feeders in GMEM containing 10% KSR, non-essential amino acids, sodium pyruvate, 2-mercaptoethanol, penicillin-streptomycin, L-glutamine, 2.5% FBS (HyClone, cat. no. SH30910.03), SCF (100 ng/mL), forskolin (10 µM; Sigma-Aldrich, cat. no. F3917), rolipram (10 µM; Abcam, cat. no. AB120029) and cyclosporin A (5 µM; Sigma-Aldrich, cat. no. 30024), with half-medium changes every 2 days, as described.[2,6,10]

#### Culture of GSCs

GSCs were cultured on MEF feeders in 6-well plates in StemPro-34 SFM with StemPro supplement (Gibco, cat. no. 10639011) containing 0.1 mM 2-mercaptoethanol, 1% FBS, 1× MEM vitamin solution (Thermo Fisher Scientific, cat. no. 11120052), AlbuMAX I (5 mg/mL; Gibco, cat. no. 11020062), 0.1 mM non-essential amino acids, 1 mM sodium pyruvate, penicillin-streptomycin, 2 mM L-glutamine, 1× ITS-G (Gibco, cat. no. 41400045), bFGF (10 ng/mL), GDNF (20 ng/mL; R&D Systems, cat. no. 512GF), EGF (20 ng/mL) and LIF (1,000 U/mL), with half-medium changes every 2-3 days, as described.[4,9,10]

#### Generation and genotyping of regulatory-element deletion clones

Paired single-guide RNAs (sgRNAs) flanking each candidate element were designed with CRISPOR (http://crispor.tefor.net/) using the Doench 2016 efficiency score and the cutting frequency determination (CFD) specificity score.[11,12] Guide RNA (gRNA) expression plasmids were constructed as previously described.[13,14] Plasmids were transformed into chemically competent cells prepared in house from XL10-Gold (Zymo Research Mix & Go kit, cat. no. T3002) and verified by Sanger sequencing of the U6-sgRNA region or by whole-plasmid long-read sequencing.

For each deletion, 500 ng of each of the two sgRNA plasmids (1 µg of DNA in total) was complexed with Lipofectamine 2000 (2 µL per µg DNA) in Opti-MEM and used to transfect $8 \times 10^4$ mESCs in suspension; cells were plated onto a 15-cm dish for clone isolation and onto a 10-cm dish, which was harvested 5-6 days after transfection for bulk genomic DNA to compare editing efficiencies between sgRNA pairs. Where selection was applied, puromycin (1 µg/mL) was added 24 h after transfection and removed after a further 24 h. Colonies were picked into 96-well plates, split into a feeder-coated culture plate and a gelatin-coated plate for genotyping, and frozen in STEM-CELLBANKER (Nippon Zenyaku, cat. no. CB047).

Genomic DNA for screening was prepared in squishing buffer (10 mM Tris-HCl pH 8.0, 1 mM EDTA, 25 mM NaCl) containing freshly added proteinase K (200 µg/mL), with incubation at 55 °C for 1 h followed by 95 °C for 20 min. Each element was genotyped with two primer pairs: an "out-out" pair flanking the element, which yields a shortened product from the deleted allele, and an "in-in" pair internal to the element, which fails to amplify from the deleted allele. PCRs used Phusion (2 µL of lysate per 25 µL reaction) or KOD One (1.5 µL per 20 µL reaction). Deletion junctions were confirmed by long-read sequencing of the out-out amplicon (Plasmidsaurus). Clones in which two distinct deletion alleles were detected were subcloned and re-sequenced. Allele dosage was determined by quantitative PCR (qPCR) using genomic DNA and an out-out primer pair, with a *Hoxa1* amplicon as the reference, using KAPA SYBR FAST 2× Master Mix. Selected clones exhibiting the expected allele dosage but ambiguous deletion-allele patterns were further characterized by whole-genome sequencing (WGS). Sequencing libraries were prepared from 500 ng of genomic DNA using a KAPA library HyperPrep kit, with 25 min of DNA fragmentation and five cycles of PCR amplification. Libraries were indexed using NEBNext Multiplex Oligos for Illumina (Dual Index Primers Set 1; NEB, cat. no. E7600S) to detect copy-number changes. A panel of 22 regulatory-element deletion constructs across six loci (*Tfap2c*, *Prdm14*, *Otx2*, *Dnmt3b*, *Klf1* and *Tgif1*) was used for the quantitative analyses in Figure 6, yielding 98 perturbation-gene pairs involving 24 target genes. The benchmark included previously published *Prdm14* perturbation measurements. Deletions generated in this study were typically represented by at least two independently derived clones. Deleted intervals, sgRNA protospacers, genotyping primers and clone identifiers for the newly generated deletions are provided in Table S3 and S6.

#### RT-qPCR

Total RNA was extracted from each sample using the RNeasy Micro Kit (QIAGEN, cat. no. 74004) and converted and quantified in one step using the Luna Universal One-Step RT-qPCR Kit (New England Biolabs, cat. no. E3005) on a LightCycler 96 (Roche) with SYBR Green I detection. Reactions were 20 µL and contained 10 µL of 2× Luna reaction mix, 1 µL of 20× WarmStart RT enzyme mix, 0.8 µL of a 10 µM primer mixture (0.4 µM each primer final) and template RNA.

Each RNA × primer-pair combination was measured in duplicate wells. *Arbp* (*Rplp0*) was used as reference gene. Cq values for *Arbp* were averaged over the technical replicates of each sample; ΔCq was calculated for each target well as Cq(target) − mean Cq(*Arbp*); ΔΔCq was calculated relative to the mean ΔCq of wild-type samples of the same cell type measured with the same primer pair on the same plate; and expression relative to wild type was reported as $2^{-\Delta\Delta Cq} \times 100$ (%). For Figures 5I, 5L and S9E, technical duplicate wells were averaged within each biological replicate, and expression levels were summarized as mean ± s.e.m. across biological replicates. For Figure 5L, Blimp1-mVenus(BV)-positive day-4 (d4) mPGCLCs were isolated by FACS. Primer identifiers are given in Table S6.

#### Collibri RNA-seq library preparation and sequencing

Strand-specific total RNA-seq libraries were prepared from ESCs, EpiLCs, d4c7 mPGCLCs and GSCs in duplicate using the Collibri Stranded RNA Library Prep Kit for Illumina Systems with the Human/Mouse/Rat rRNA Depletion Kit (Thermo Fisher Scientific, cat. no. A39005096), from 500 ng of total RNA, with RNase III fragmentation (30 °C for 3 min) to a target insert size of approximately 300 bp, reverse transcription with SuperScript IV and 9-10 cycles of indexing PCR. Sequencing was performed in paired-end mode on a NovaSeq instrument.

Reads were trimmed with BBDuk, aligned to GRCm38 with STAR v2.7.10a (--outFilterMultimapNmax 500)[15] and quantified with RSEM.[16] For the genome-browser tracks shown in Figure 1, coverage was computed per replicate with deepTools v3.5.6[17] bamCoverage (--normalizeUsing RPKM -bs 10) and the replicates of each cell type were averaged with bigwigCompare --operation mean -bs 10.

#### Micro-C library preparation

For Micro-C, d4c7 mPGCLCs and GSCs were collected without prior depletion of their respective feeder cells (m220-5 and MEFs). Based on cell counts at collection, feeder cells accounted for approximately 12% of the d4c7 mPGCLC samples and less than 9% of the GSC samples. Micro-C libraries were prepared essentially as described for Micro-C and region-capture Micro-C (RCMC).[18,19] Cells were harvested by trypsinization, counted, washed with PBS and resuspended at 1 ×

$10^6$ cells/mL. For cultures grown in medium containing 10% or less serum or KSR, cells were resuspended in PBS containing 0.2% BSA (Thermo Scientific, cat. no. 15260037) and adjusted with PBS containing 0.1% BSA; for cultures grown in medium containing more than 10% serum or KSR, PBS alone was used. Cells were first crosslinked with disuccinimidyl glutarate (3 mM; Thermo Fisher Scientific, cat. no. 20593, diluted 1:100 from a 300 mM stock in DMSO) for 35 min at room temperature with gentle mixing, then with formaldehyde (1% final, added dropwise from a 16% stock; Thermo Fisher Scientific, cat. no. 28906) for 10 min at room temperature. Crosslinking was quenched with Tris pH 7.5 (0.375 M final) for 5 min, cold BSA/PBS was added, and cells were pelleted (950g, 7 min, 4 °C), washed once in cold 0.5% BSA/PBS, counted, aliquoted at $5 \times 10^6$ cells per tube, pelleted again, snap-frozen in liquid nitrogen and stored at −80 °C.

Nuclei were released in MB#1 (50 mM NaCl, 10 mM Tris pH 7.5, 5 mM MgCl2, 1 mM CaCl2, 0.2% NP-40 Alternative (Millipore Sigma, cat. no. 492018) and 1× EDTA-free protease inhibitor cocktail) at $1 \times 10^6$ nuclei per 100 µL for 20 min on ice, pelleted (1,750g, 5 min, 4 °C) and washed once in MB#1. Chromatin was digested with micrococcal nuclease (MNase; Worthington Biochemical, cat. no. LS004798) for 20 min at 37 °C with shaking at 850-1,000 r.p.m. The amount of MNase was titrated for every fixation batch to achieve 80-90% mononucleosomal and 10-20% dinucleosomal DNA, and 18-40 U per $5 \times 10^6$ cells was used for the libraries. Digestion was stopped with EGTA (4 mM) and incubation at 65 °C for 10 min.

Nucleosomal ends were repaired in NEBuffer 2.1 containing 2 mM ATP and 5 mM DTT with T4 polynucleotide kinase (NEB, cat. no. M0201) for 15 min at 37 °C followed by Klenow fragment (NEB, cat. no. M0210) for 15 min at 37 °C, and labelled by fill-in with biotin-14-dATP and biotin-11-dCTP (Jena Bioscience, cat. nos. NU-835-BIO14 and NU-809-BIOX; 66 µM each) together with dTTP and dGTP (Jena Bioscience, cat. nos. NU-1004 and NU-1003) for 45 min at 25 °C with intermittent mixing; the reaction was quenched with EDTA (30 mM) and incubation at 65 °C for 20 min. Proximity ligation was performed in 500 µL with 10,000 U of T4 DNA ligase (NEB, cat. no. M0202) for at least 2.5 h (usually overnight) at 25 °C with slow nutation. Unligated ends were removed with exonuclease III (NEB, cat. no. M0206; 1,000 U) for 15 min at 37 °C. Crosslinks were reversed with proteinase K (2 mg/mL; Viagen Biotech, cat. no. 501-PK), 1% SDS, 250 mM NaCl and RNase A (0.1 mg/mL; Thermo Fisher Scientific, cat. no. EN0531) overnight at 65 °C, and DNA was purified with the DNA Clean & Concentrator-25 kit (Zymo Research, cat. no. D4034); 5-13 µg of DNA was typically recovered per $5 \times 10^{6\text{-cell}}$ pellet. Dinucleosome-sized DNA was size-selected on a 1% agarose gel (120 V, 60 min; band excised between approximately 250 and 400 bp) and recovered with the Gel DNA Recovery kit (Zymo Research, cat. no. D4008), yielding 0.4-2.0 µg.

Biotinylated ligation products were captured on Dynabeads MyOne Streptavidin T1 (Invitrogen, cat. no. 65601; 30-50 µL per sample) in 2× binding and washing buffer. Libraries were constructed on the beads with the NEBNext Ultra II DNA Library Prep kit (NEB, cat. no. E7645): end repair and A-tailing (20 °C for 30 min, 65 °C for 30 min), adaptor ligation (20 °C for 30 min) and USER digestion (37 °C for 15 min). The final libraries were amplified in 50 µL for 6-9 cycles with Q5 High-Fidelity 2× master mix (NEB, cat. no. M0491) and NEBNext Multiplex Oligos unique dual index primers (NEB, cat. no. E7600S; earlier libraries used cat. no. E7335S), purified with 0.9× AMPure XP beads (Beckman Coulter, cat. no. A63880) twice and quantified by Qubit, KAPA library quantification qPCR. Libraries were pooled in equimolar amounts and sequenced in paired-end mode (2 × 60 bp, dual 8-bp indexes) on a NovaSeq X Plus instrument.

#### Region-capture Micro-C (RCMC)

For RCMC, Micro-C libraries of the six cell types were pooled and enriched with a custom double-stranded DNA capture panel (Twist Bioscience, cat. no. 101001; design TE-98821360) designed against nine approximately 1-Mb mm10 regions containing *Tfap2c*, *Morc1*, *Otx2*, *Dnmt3b*, *Klf1*, *Tgif1*, *Fgf5*, *Prdm14* and *T* (coordinates in Table S2). The design comprises 93,229 80-nucleotide probes at medium repeat-filter stringency and covers 7,458,273 bp, or 80.35%, of the 9,281,928-bp target. Hybridization capture followed the Twist target enrichment protocol for standard hybridization with two modifications: the amplification cycle number was determined by a test PCR, and the human blocker solution was replaced with mouse Cot-1 DNA (Invitrogen, cat. no. 18440016). Capture reagents were the Twist Standard Hyb and Wash Kit v2, Universal Blockers, Binding and Purification Beads and Equinox Library Amplification Mix. Two independent capture reactions were performed on 8 µg of pooled library and amplified for 8 cycles after capture, and the captured pool was sequenced on the same platform as the genome-wide libraries.

#### Published Hi-C, ChIP-seq and ATAC-seq datasets

In situ Hi-C data for ESCs, EpiLCs, day-2 mPGCLCs, d4c7 mPGCLCs and GSCs were taken from Nagano et al.[9] (Gene Expression Omnibus accession GSE183828) and reprocessed from raw reads as described in “Micro-C, Hi-C and RCMC data processing” section. ChIP-seq (CTCF, RAD21, RING1B, H3K4me1, H3K4me3, H3K27ac, H3K9me2, H3K9me3,

H3K27me3, H3K36me2, H3K36me3, H2AK119ub1 and Lamin B1) and ATAC-seq data for the same cell types were taken from the same study, and ChIP-seq data for STAG1, STAG2 from Nagano et al.[20] (accession GSE243962).

ChIP-seq and ATAC-seq reads were processed as previously described[9]: adaptor and quality trimming with trim_galore (-q 20),[21] alignment to GRCm38 with bowtie2 (--very-sensitive, -X 1000 for paired-end libraries),[22] retention of chr1–19, X and Y, duplicate removal with Picard MarkDuplicates, and coverage tracks with deepTools bamCoverage (--normalizeUsing CPM -bs 25) excluding blacklisted regions.[23] Replicates of each cell type and mark were pooled into a single track.

#### Micro-C, Hi-C and RCMC data processing

Genome-wide Micro-C reads were aligned to mm10 with bwa-mem2 v2.2.1 (mem -SP),[24] and ligation pairs were extracted with pairtools v1.1.0 parse2 (--add-columns mapq --expand --min-mapq 30 --drop-sam --max-insert-size 150 --report-position outer),[25] sorted, and deduplicated with pairtools dedup --max-mismatch 1 --mark-dups. Matrices were generated with cooler v0.10.2[26] (cload pairs at 50- or 500-bp bin size, followed by zoomify --balance, which applies iterative correction[27] with default parameters). Deduplication was performed per library and sequencing run, and the per-cell-type pools were merged without a further deduplication step. Where a library had been sequenced twice, the two runs of that library were merged with deduplication before pooling.

The merged maps contained 10,308,304,079 (ESC), 10,685,715,231 (EpiLC), 10,816,660,412 (d4c7 mPGCLC), 11,460,377,233 (GSC), 5,065,685,049 (m220) and 1,975,617,710 (MEF) unique ligation pairs, of which 73.9%, 73.8%, 62.2%, 86.4%, 60.4% and 87.1% were intrachromosomal. For depth series, the pooled pairs of the four germline cell types were subsampled with pairtools sample (seed 42) to expected depths of 500 million, 2 billion and 5 billion pairs and converted to matrices in the same way; these are referred to as 500M, 2B and 5B maps.

Published Hi-C reads (GSE183828)[9] were downloaded from the public archive, concatenated per replicate and processed as the Micro-C libraries above.

RCMC reads were quality- and length-filtered with fastp (--qualified_quality_phred 20 --length_required 30),[28] aligned and parsed as above, and then filtered to retain only pairs in which both ends mapped within the same capture region. Pairs were deduplicated per capture region and per replicate, merged across regions and replicates, and converted to matrices with cooler (cload pairs at 50-bp bin size, zoomify --balance). For the comparisons with model predictions, RCMC matrices were additionally binned at 256 bp with balancing parameters --mad-max 7 --min-nnz 20.

#### Compartment analysis

Compartment profiles were computed with cooltools eigs-cis at 25-kb resolution on the balanced matrices, using GC content as the phasing track and a view excluding chrM, and the first eigenvector (E1) was used as the compartment score.[1] Principal component analysis was performed on the same matrix after imputing missing values with the per-bin mean, discarding bins with fewer than two finite values or zero variance, and centering and scaling.

Saddle plots were computed with cooltools from the cis expected-contact decay and the 25-kb E1 track using 38 quantile groups spanning the 0.025-0.975 quantile range. Compartmentalization strength was defined as $(AA + BB)/(AB + BA)$ using the extreme corner bins of the saddle matrix.

#### Insulation analysis

Insulation profiles were computed with the cooltools insulation at 4,096-bp resolution with a 131,072-bp diamond window (ignore_diags=2, min_frac_valid_pixels=0.66), applied to 256-bp-based matrices of the Micro-C and Hi-C data. Bins flagged as bad were removed. Insulation concordance between assays was quantified as the Pearson correlation of $\log_2$ insulation scores across bins, with hierarchical clustering on $1 - r$. Boundaries were defined as bins with a raw boundary strength above 0.3, rather than by the automatic thresholding provided by cooltools; thresholds from 0.1 to 1.0 were examined and 0.3 is shown.

#### Contact-map visualization

Contact maps were plotted with CoolBox[29] or with custom matplotlib scripts, as log10 of the balanced contact frequency unless stated otherwise. Combined maps show one dataset in the upper-right and another in the lower-left triangle, as indicated in the figure legends.

#### Loop calling

Micro-C maps from all four cell types (ESC, EpiLC, d4c7 mPGCLC, GSC) were merged into a single merged.mcool file using cooler v0.10.4 (cooler merge, followed by cooler zoomify with tags --balance and -r 1000,2000,5000). Loops were then called at 1-kb, 2-kb, and 5-kb resolution using mustache v1.2.0 (with tags -pt 0.1 -sz 1.6 and -d 2mb to set FDR q-value threshold, the default Gaussian blur for Mustache to begin with, and max distance of loop calls). At 1-kb resolution, -st 0.95 sets the sparsity threshold to be more restrictive than for lower resolutions which use the default -st 0.88. Loops were then filtered for those with an FDR <= 0.01, yielding m=132,164 loops. The three resolutions were then merged, filtering out any lower resolution loops that overlapped a higher resolution loop, within 5 kb, using bedtools v2.31.1 pairToPair, leaving $n$=84,883 loops. A custom python script was used to further filter loops before calculating AbLE scores, ensuring that all loops were at least 32 kb in size, not overlapping the ends of chromosomes, had no Micro-C NaN stripes within 5 kb of the center of the loop, have the global maximum pixel strength of their given 10-kb by 10-kb window within 2.5 pixels of the called loop, and have at least 0.4 reads per pixel. Then, any loops called in the mm10 blacklist region were excluded. Then, using this final set of $n$ = 51,898 loops, the AbLE score of remaining loops were quantified on a per-cell-type basis using the source code from Jusuf et al.[30] (Figure 2A). As AbLE uses the $P(\mathrm{s})$ curves to subtract background signal to calculate loop strength, the $P'(\mathrm{s})$ curves for each cell type and the merged map were plotted in Figure S3A.This resulted in a set of 207,592 loop measurements, counting loops called in multiple cell types as separate loops. Loops with either negative or NaN AbLE scores were dropped. BEDPE files were uploaded to HiGlass using clodius v0.20.4 and higlass-manage v0.8.0 for manual inspection and verification of a random subset of loop calls and strengths using both the merged and cell line Micro-C maps.

#### Epigenomic extraction in loop anchors

Following this, all loops were separated into their two constituent anchors, and duplicate anchors collapsed, for a final set of $n$ = 234,437 anchors. Using pyBigWig v0.3.22, the $\log_2$(Signal/Input) value of each epigenomic signal was calculated for a 3-kb window surrounding the center of each anchor for signals: H3K27ac, H3K4me1, H3K4me3, CTCF, RAD21, STAG1, STAG2, RING1B, H2AK119ub1, H3K9me2, H3K9me3, H3K27me3, H3K36me2, H3K36me3, and Lamin B1 (Figure 2B). Additionally, the average ATAC signal was calculated. Each of these features was converted to a z-score with respect to all other anchors. Dataframe manipulations and basic statistics were performed using pandas v1.5.3 and numpy v1.23.5. Anchors were then classified using a manual rules-based approach based on ChIP peak calls. ChIP-seq peaks were called from aligned-read BED files using MACS2 callpeak (v2.1.2), with broad peak calling for H3K27ac. For this rule-based annotation, enhancer anchors overlapped both H3K27ac and H3K4me1 peaks. Anchors were overlapped with peaks using pybedtools v0.12.0. An anchor was defined as a CTCF-cohesin anchor if it overlapped a CTCF and a RAD21 peak. An anchor was defined as an enhancer if it overlapped a H3K27ac peak or a H3K4me1 peak, a promoter if it overlapped a TSS, and a CRE anchor if it was classified as an enhancer and/or a promoter. An anchor was defined as a PRC anchor if it overlapped an H2AK119ub1 peak and a RING1B peak. These definitions were used to sanity check the results of later bottom-up clustering to ensure reasonable concordance.

#### Loop anchor clustering

Using scanpy v1.11.5 and anndata v0.11.4, anchor features were clipped to a min/max z-score of ±10 standard deviations, after which PCA was run on all the anchors to identify the four principal components explaining the majority of the variance in the data preceding the elbow in a PC-variation plot. These PCs roughly corresponded to CRE features, CTCF features, PRC features, and nuclear lamina association (PCs 1–4, explaining roughly 27%, 23%, 14%, and 8% of variation, respectively). While the fourth PC was not highly intuitive, similar subsequent analyses were re-run using 3 or 5 PCs, as well as all underlying features directly, and yielded very similar results. Using the first 4 PCs, scanpy's built-in K-nearest neighbors function was used to construct a KNN graph (using n_neighbors=15), upon which Leiden clustering (using a resolution of 0.5) was run to partition the graph into clusters. A heatmap displaying the average z-score of epigenomic features in each cluster was generated. This, alongside pileups of epigenomic signals at anchors using deeptools v3.5.5 computeMatrix function smoothed using scipy v1.11.4 (Figure S3C), manual inspection of many anchors and loops (Figure S4), was used to assign labels to each cluster, and eventually combine similar clusters into interpretable groups: CTCF, CRE, PRC, Mixed, K9-bivalent, and STAG2-CRE. UMAP plots were also generated, showing anchor classes clustering together and cell types mostly mixing, but are not shown for brevity. In this process it became clear that inter-cell state differences in signal led to a bias against calling PRC anchors in GSCs, where many became categorized as Mixed or CRE, despite having PRC features, including many canonical Polycomb loci. To rectify this, anchors were reclustered per cell type using the same methods and parameters, and new cluster heatmaps were generated, which were used to reassign "missed" PRC anchors to the PRC cluster. Anchors were labeled and colors assigned. Afterwards, a final cluster feature heatmap was generated (Figure 2C). A sankey plot was generated to visualize the transitions between loop classes and changing strength throughout development.

#### PC distance analysis

To quantify developmental changes in loop-anchor epigenomic states, we calculated Euclidean distances in principal-component space. Using the top four principal components, a 4-dimensional distance was calculated between stages of development to identify potential interesting loops for manual inspection. This concept is displayed as trajectories for each anchor in the examples shown in Figures 2J, 2K and S4, and the distribution of distances traveled between cell state transitions is shown as a histogram in Figure 2L.

#### Loop strength prediction

These anchors were then re-merged with the original loop dataframe, so that every loop contained all the anchor features for both anchors. In addition to anchor epigenomic features, three size features were generated: size, log(size), and inv_size (1/size). For a cursory look at the relationship between epigenomic features at each anchor and loop strength, anchors' epigenomic signals were segmented into deciles, and the mean AbLE score of all anchors were plotted on a 10 × 10 grid for each epigenomic feature (Figures 2F and S3D). The relationships displayed are confounded by the differing AbLE scores across loop classes. For example, the median strength of CTCF-CTCF loops (AbLE=0.0121) is more than double that of CRE-CRE loops (AbLE=0.0051). So, while H3K27ac predicts stronger CRE-CRE loops, it also predicts that a loop will be CRE-CRE as opposed to CTCF-CTCF, and therefore weaker on average, and so shows an inverse relationship with loop strength. This motivated the use of loop class specific models for predicting strength.

Preliminary regressions were fit to all loops with and without size features, demonstrating the importance of size in predicting loop strength. Log-log strength-size decay plots were generated for all loop classes and cell types, showing differing relationships between size and loop strength across cell types and loop classes. Violin plots confirmed different size and strength distributions between different loop classes (Figures S3E and S3F). A histogram of loop strength distribution shows that the distribution of strengths differs between cell types (Figure S3B), and APA pileups using coolpuppy v1.1.0 (not shown) further supported this. Motivated by this, we moved forward with per-class, per-cell-type regression models. For each, models were fit on 80% of the data and tested on the remaining 20%. To better assess the predictive power of epigenomics alone, a spline with four degrees of freedom was fit to each loop class (CTCF-CTCF, CRE-CRE, PRC-PRC) using patsy v1.0.2 to residualize the effects of genomic separation on log-transformed loop strength. Following this, random forest regression (500 trees; scikit-learn v1.7.2) was used to predict the residualized loop strength from 32 epigenomic features (16 per anchor). The test-set $R^2$ values are shown in Figure 2H. Four-component PLS regression was also evaluated but is not shown.

#### Manta training and prediction

Genome-wide Micro-C datasets from ESCs, EpiLCs, d4c7 mPGCLCs and GSCs were subsampled to approximately 500 million, 2 billion and 5 billion contacts, in addition to the full datasets containing approximately 10 billion contacts per cell type. For each sequencing depth, a separate Manta model[31] was trained jointly on all four cell types. To extend the sequencing-depth comparison in Figure 3G, additional models were trained on datasets subsampled to 25 million, 50 million, 100 million and 200 million contacts. The trained models were used to generate genome-wide chromatin contact-map predictions at 1,024-bp resolution. No chromosomes were held out during training because Manta predictions were validated against higher-quality RCMC maps, none of which were used for model training.

#### Manta prediction and benchmarking against RCMC

Predicted O/E maps were generated genome-wide for the four germline cell types at each training depth and stored as matrices at 1,024 bp (and, for loop calling, 2,048 and 4,096 bp).

Predictions were benchmarked against the RCMC maps of the same cell types within the nine capture regions. Loops called in the predicted maps as in “Loop calling” section were compared with loops called in the RCMC maps by requiring both anchors of a pair to overlap within a 3-kb gap tolerance. Observed/expected (O/E) submatrices of ±50 kb around each loop were averaged, and the enrichment of each pileup was computed as the value of the central pixel divided by the mean of the four 10-pixel corner blocks**.** For loop-strength concordance (Figure S6C), a loop-strength statistic $S$ was computed for each loop as the sum of observed/expected values over the 1,024-bp bins within ±1,500 bp of each anchor. Pearson correlations of $\log_2 S$ were calculated between predicted or measured Micro-C maps and RCMC across 1,653 ESC RCMC loops within the nine capture regions and retaining loops with positive, finite strength values in both maps for each comparison. For the sequencing-depth analysis in Figure 3G, 47 loops with ICE-invalid values were excluded, leaving 1,606 common loops. Loop strengths were transformed as $\log_2(S + 1.403)$, retaining zero-valued measurements, before calculating correlations at each sequencing depth. As an additional external comparison (Figure S6), Manta-predicted ESC loops were compared with loops identified in a published pooled mouse ESC Micro-C dataset containing approximately 54 billion contacts.[30] A filtered reference set of 54B Micro-C loops[30] was converted from mm39 to mm10 using UCSC liftOver,[32] with reciprocal mapping and quality filtering. This yielded 65,262 reference loops and 1,092,355 eligible Manta loops. Loops were considered matched when both anchors overlapped or were within 3 kb of each other. For Figure S6A, loops were matched one-to-one, maximizing the number of matched pairs while counting each loop only once, to quantify the fraction of reference loops recovered by Manta. In contrast, Figures S6B and S6D–S6F allowed multiple matches per loop to define shared and dataset-specific loop groups. For the pileup analyses in Figure S6B, loops spanning 100–900 kb were evaluated using observed/expected contact maps at their respective native resolutions. Manta-specific loops were defined relative to the filtered 54B Micro-C reference set.

#### Loop calling in Manta maps, filtering, and loop anchor classification

Loops were called in the predicted maps with Mustache as well as “Loop calling” section[33] at 1,024-, 2,048- and 4,096-bp resolution, with a significance threshold of 0.1, a scale parameter of 1.6, a maximum distance of 2 Mb, and sparsity thresholds of 0.7 at 1,024 bp and 0.88 at 2,048 and 4,096 bp. Calls from the three resolutions were merged with a 5-kb slop. Calls were then filtered to remove loops with an anchor separation below 15,360 bp, loops overlapping stripes of missing data, loops whose brightest pixel within a $7 \times 7$ observed/expected window lay more than 2 pixels from the called position, and loops within 3 kb of bad bins. Figure 3H reports the number of loops retained at each filtering stage.

Absolute loop strength was then quantified for the retained loops with AbLE[30] as described above with parameters adapted to the predicted maps: 1,024-bp resolution, a 3-kb quantification region, a minimum of 2 pixels, an outlier-exclusion radius of 10 pixels, and the contact-decay curve of the corresponding 10B Manta prediction. For ESCs, 1,140,876 loops had a positive AbLE score and 857,447 exceeded the threshold of $10^{-3.5}$ used for the downstream analyses.

For the cross-cell-type analyses of Figures 3I and 3J, loop anchors from all four cell types were merged by extending each anchor by ±3 kb and taking connected components, yielding 1,923,395 unified loops. Loop anchors were classified by overlap of the anchor ±1.5 kb with ESC ATAC-seq peaks labelled by the published open-site chromatin-state clusters of the same differentiation system,[9] with promoters defined as transcription start sites ±1 kb. Anchors without a peak-based label were rescued by ChIP-seq signal: CTCF signal assigned the CTCF class, and H3K4me3, H3K27ac or H3K4me1 signal assigned the regulatory-element class. Classes are not mutually exclusive, and anchor pairs are described by the combination of their anchor classes.

#### Analysis of nested loop neighborhoods (GELADA)

Microcompartments were identified using graph-based election via Leiden clustering and degree averaging (GELADA). First, Manta[31] was used to create high-resolution contact maps for each cell type: ESC, EpiLC, d4c7 mPGCLC, and GSC. Loops were called from 2,048-bp-resolution maps and 1,024-bp-resolution maps using Mustache.[33] Loops with AbLE score above 0.0035 were retained.[30] Where possible, 2,048 bp loop anchors were mapped to a 1,024 bp anchor fully contained inside it to allow loops called at different resolutions to share the same anchor nodes.

Loop networks for each cell type were modeled by constructing a genome-wide graph where loop anchors are nodes and loops are edges. The graph was then separated into connected components,[34] within which Leiden clustering at 0.5 resolution was performed.[35] The average degree, or the average number of loops that each anchor is involved in, was calculated for each cluster. For the main analysis, all clusters with an average degree above two were retained and deemed potential microcompartments.

#### Conservation of 3D genome structures

Conservation of 3D genome features across ESCs, EpiLCs, d4c7 mPGCLCs, and GSCs was assessed using the corresponding feature definitions (Figure 4G). A/B compartment identity was considered conserved when the sign of the GC-phased E1 score was identical across all four cell types, using autosomal 25-kb bins with valid E1 values in every cell type. TAD boundary conservation was evaluated using ESC boundaries with a boundary-strength threshold above 0.3, excluding bins invalid in any of the four maps. An ESC boundary was considered conserved when a boundary was detected within ±5 bins (20,480 bp) in each of the other three cell types. Loop-anchor epigenomic class conservation was calculated using the common reference loop set, restricted to loops with quantifiable AbLE scores in all four cell types. A loop was considered conserved when its anchor-class combination remained unchanged across all four cell types.

For microcompartments, ESC GELADA calls were used as the reference. Regional loop-content similarity was calculated using all loops with AbLE scores above 0.0035 within each reference microcompartment interval and the corresponding target-cell-type interval extended by 4 kb. Loops were matched by their anchors within a 4-kb tolerance using greedy one-to-one matching, and similarity was quantified using the Jaccard index of matched loop sets. A microcompartment was considered conserved across all four cell types when its Jaccard index was at least 0.5 in each of EpiLCs, d4c7 mPGCLCs, and GSCs.

#### scMultiome library preparation and sequencing

Single-nucleus joint ATAC and RNA (scMultiome) libraries were prepared in a single experiment from ten stages of the ESC-to-mPGCLC differentiation and expansion system[2,8,9,10] and separately cultured GSCs derived from postnatal spermatogonia.[4,36] Nuclei were isolated following the 10x Genomics demonstrated protocol (CG000365, Rev. C), and libraries were prepared using the Chromium Next GEM Single Cell Multiome ATAC + Gene Expression reagents according to the manufacturer's user guide (CG000338, Rev. F). Frozen cells of each stage were thawed, sorted by FACS and pooled into two sets: set 1 contained ESCs, day-2 EpiLCs, day-2, day-4 and d4c5 mPGCLCs and GSCs, and set 2 contained day-1 EpiLCs and day-1, day-3, d4c3 and d4c7 mPGCLCs. Stages were not hashed; cell identity was assigned by clustering due to distinct RNA profiles of marker genes. Each pooled set was loaded into two channels, giving four GEM reactions and eight libraries; the two channels of a set are technical replicates of the same pooled material. ATAC and gene-expression libraries were indexed separately and sequenced on a NovaSeq X Plus instrument.

#### scMultiome data processing and cell-type annotation

Reads were processed with Cell Ranger ARC v2.0.2 (10x Genomics) against the mm10 reference refdata-cellranger-arc-mm10-2020-A-2.0.0, with intronic reads included. The four GEM reactions yielded 5,817, 6,027, 3,638 and 8,798 estimated cells, with median gene counts of 975-1,906 per cell and 47,524-58,960 high-quality ATAC fragments per cell.

Downstream analysis used R v4.1.2 with Seurat v4.1.0[37] and Signac v1.11.0.[38] The ATAC and gene-expression modalities were processed, embedded and clustered independently rather than by weighted-nearest-neighbour integration, giving 21,580 cells in 17 ATAC clusters (shared-nearest-neighbour clustering, resolution 0.8) and 12,254 cells in 15 RNA clusters (resolution 0.6) on a merged peak set of 333,169 peaks.

Clusters were annotated from marker-gene expression and gene-activity scores together with the set of origin of each cell, giving ten RNA labels (ESC, day-1 EpiLC, day-2 EpiLC, day-1 mPGCLC, day-2 mPGCLC, early mPGCLC, cultured mPGCLC, GSC and two somatic populations of the mPGCLC aggregates) and fourteen ATAC labels; "early mPGCLC" combines day-3 and day-4 mPGCLCs and "cultured mPGCLC" combines d4c3, d4c5 and d4c7 mPGCLCs, which are resolved into four ATAC clusters. Two small RNA clusters and one suspected-doublet ATAC cluster were excluded from the displayed analyses. The joint analyses used the 11,280 cells with both an RNA and an ATAC label after these exclusions.

The embeddings of Figure 5C are the independent RNA and ATAC uniform manifold approximation and projection (UMAP) embeddings.[39]

#### Motif accessibility analysis

Transcription-factor motif accessibility was computed with chromVAR[40] on the scATAC peak × cell matrix. Peaks on chr1–19, X, Y and M were retained (333,096 of 333,169). The suspected-doublet and two small populations were excluded (21,053 cells), and each cluster was downsampled to at most 1,000 cells (12,239 cells in 14 clusters; random seed 0). GC bias was computed against the mm10 genome, and 50 background peak sets were sampled. Motifs were the 746 vertebrate CORE matrices of the JASPAR2020 release,[41] taken from the JASPAR2020 R data package and matched to peaks with motifmatchr at package default settings, and deviations were computed with computeDeviations. Per-cell deviation z-scores were averaged within each cluster.

For display (Figure 5E), a curated starting set of 75 matrices representing 18 transcription-factor families was reduced by collapsing matrices within a family at a correlation of $r \geq 0.95$, requiring a maximum absolute mean z-score of at least 2.0, and greedily enforcing a between-row correlation below 0.80, giving the 18 rows shown; rows were z-scored across clusters.

#### scE2G and Micro-C-integrated scE2G analysis

Enhancer-gene predictions were generated with the scE2G pipeline as previously described,[42] with the human gene annotation replaced by the mouse genome annotation. The $\text{scE2G}^{\text{multiome}}$ pipeline was run using the 14 ATAC-defined cell types. In addition to estimating 3D chromatin contacts using the power-law model, we used Micro-C maps generated in this study to calculate ABC, ARC-E2G, and scE2G scores. For Micro-C-integrated predictions, ESCs and GSCs were assigned their corresponding Micro-C maps, while cPGCLC and early_PGCLC were assigned the d4c7 mPGCLC map. The remaining ten cell types (d1EpiLC, d2EpiLC, d1PGCLC, d2PGCLC, Doublet_suspected, Endoderm, PGCLC_Soma1_early_Soma, PGCLC_Soma2_Late_Soma, Small_Population1, and Small_Population2) were assigned the EpiLC Micro-C map as a proxy.

In the scE2G framework, the activity-by-contact score of element $e$ for gene $g$ is

$$\text{ABC}_{eg} = \frac{A_e \cdot C_{eg}}{\sum_{\substack{e' \text{ within 5 Mb} \\ \text{of } g}} A_{e'} \cdot C_{e'g}},$$

where A is normalized pseudobulk ATAC signal and C the contact term,[43,44] and the integrated score is

$$\text{ARC-E2G}_{eg} = \text{ABC}_{eg} \cdot \exp\left[\frac{1}{\beta} \cdot \frac{\sigma_{\ln\text{ABC}}}{\sigma_\tau} \cdot \tau_{eg}\right],$$

where $\tau_{eg}$ is the Kendall $\tau_b$ correlation between binarized element accessibility and log-normalized gene expression across single cells.

For the conventional scE2G analysis of Figure 5F, predictions of the power-law variant were filtered at a quantile-normalized score above 0.177, the threshold supplied with the predictions, which is the published cross-validated scE2G (multiome) score that yields 70% recall on the CRISPR benchmark[42]; the retained elements of all ten cell types (832,002 of 127,586,485 element-gene rows) were pooled and merged into 121,507 non-overlapping candidate elements, membership of a cell type was assigned by any overlap, and the 20 largest intersections of the resulting 1,022 patterns are shown as an UpSet plot.[45] The merged intervals include promoter elements, so the sets are candidate regulatory elements rather than only enhancers.

For the Micro-C-integrated analysis, ARC-E2G scores were recomputed with the contact term from each Micro-C; the scores used here are those derived from the 10B Micro-C maps. The score of a deleted element, referred to in the figures as the modified scE2G score, is the sum of ARC-E2G scores over all predicted elements that overlap the deleted interval and are not the target gene's own promoter. Micro-C maps were assigned to ATAC-defined cell types as described above. For the d4 mPGCLC nascent-transcription comparison in Figure 5L, we used the cultured-mPGCLC cluster with the d4c7 mPGCLC map because no separate day-4 mPGCLC prediction was available. Epigenomic annotations of the deleted elements were computed over the element ±750 bp.

#### Perturbation benchmark panel

The quantitative analyses of Figure 6 and Figures S10 and S11 use a benchmark of 98 element-gene pairs, comprising 40 enhancer-promoter and 58 promoter-promoter pairs, obtained from 22 deletion constructs at 6 loci (*Dnmt3b*, *Klf1*, *Otx2*, *Prdm14*, *Tfap2c* and *Tgif1*) and 24 target genes. 15 constructs delete distal elements and 7 delete promoter-proximal elements; a pair is classed as promoter-promoter when the deleted element is annotated as a promoter in the curated element annotation, irrespective of the identity of the target gene. 3 *Prdm14* pairs are taken from published measurements.

The measured response of a pair was defined from the RT-qPCR data. For each well, $\Delta\Delta\text{Cq}$ was computed relative to the mean of the wild-type wells of the same cell type and primer pair on the same plate, and the response was taken as the median over all wells of the deletion, pooled across clones and biological and technical replicates, expressed as

$$y = \log_2\left(\frac{\text{expression}_{\text{WT}}}{\text{expression}_{\text{deleted}}}\right) = \Delta\Delta Cq,$$

so that positive values denote loss of expression on deletion. For the classification metrics, a pair was defined as a positive when $y > 0.5$, giving 16 positives of 98 pairs.

#### Predictors of enhancer dependence

For each deleted element, the predicted elements of the ESC scE2G candidate set that overlap the deleted interval were identified, excluding the target gene's own promoter. Element activity A was quantified as H3K27ac ChIP-seq signal in reads per million within the element, from the pooled ESC track, without quantile normalization; alternative representations evaluated in Figure 6E and Figure S10C were ATAC-seq signal, the geometric mean of H3K27ac and ATAC signal, and their product.

Two configurations of the contact term C were evaluated. In the first, used in Figures 6C–6F and Figure S10, contacts were read from the SCALE-normalized matrices, normalized by the row mean, and corrected for distance by the power law

$$P(d) = \exp\left(s - \gamma \cdot \ln(\max(d, 5000) + 1)\right),$$

giving the distance-corrected contact

$$C = C_{\text{obs}} \cdot \frac{P_{\text{ref}}(d)}{P(d)} + P\left(\max(d, 5000)\right),$$

where $P_{\text{ref}}$ uses the reference exponent $\gamma_{\text{ref}} = 0.87$ and the corresponding scale $s_{\text{ref}} = -4.80 + 11.63 \cdot \gamma_{\text{ref}} = 5.3181$. Here, $\gamma$ represents the magnitude of the negative power-law decay exponent, such that $\gamma_{\text{ref}} = 0.87$ corresponds to a decay exponent of $-0.87$; this fixed reference value was adopted from the original ABC implementation rather than fitted to our data. This rescaling to a reference power law, the clipping of distances below 5 kb, the additive power-law pseudocount and the values of $\gamma_{\text{ref}}$ and of the coefficients $-4.80$ and 11.63, which derive from a regression of scale on exponent across Hi-C datasets, are those of the activity-by-contact implementation.[43,44] The 5-kb minimum distance (5000 bp) follows the original ABC implementation, which uses this threshold for power-law contact estimation and pseudocount calculation, and is unrelated to the 5-Mb candidate-element window. Three parameterizations of ($\gamma$, s) were compared: the implementation defaults (1.024239, 5.959451); values fitted at 5 kb (0.87804 and 4.09171 for Hi-C; 1.01770 and 5.46382 for Micro-C); and values refitted at the native 1- or 2-kb resolution by linear regression of log contact on log distance over separations from 5 kb to 1 Mb on chr1–19. In the second configuration, C is the balanced contact value of the pixel joining the element bin and the transcription-start-site bin, with missing values set to zero. The final model uses the RCMC matrices at 2-kb resolution with iterative correction.

A distance-only predictor, used as the baseline in Figures 6C and S10A, was formed by replacing the measured contact with the power-law expectation, i.e. H3K27ac signal multiplied by $P(\mathrm{d})$, normalized per gene.

The element-level predictor of a gene was then

$$Q_g = \frac{\sum_{e \in \mathcal{M}_g} A_e \cdot C_{eg}}{D_g},$$

$$D_g = \sum_{e' \in \mathcal{E}_g} A_{e'} \cdot C_{e'g},$$

Here, $\mathcal{M}_g$ denotes the predicted elements overlapping the deletion (excluding the target gene's own promoter), and $\mathcal{E}_g$ denotes all candidate elements within 5 Mb of the TSS of gene g. The denominator includes the gene's own promoter and comprises 506-1,353 candidate elements per gene. Because RCMC covers selected genomic regions, contact values for candidate elements outside the capture region containing the target-gene TSS were set to zero. Thus, although the denominator included candidate elements within 5 Mb of the TSS, only elements with nonzero contacts within the captured region contributed to the normalization.

Promoter features of the target gene were computed over the transcription start site ±1 kb. For ChIP-seq features,

$$P_{\text{ChIP}} = \log_2\left(\frac{\text{IP}_{\pm 1\,\text{kb}}}{\text{Input}_{\pm 5\,\text{kb}}/5} + 0.01\right),$$

and for accessibility, $P_{\text{ATAC}} = \log_2(\text{ATAC} + 0.01)$; the value for a gene is the median over the rows of that gene in the ESC prediction table.

#### Quantitative model of enhancer dependence

The measured responses were described by a saturating (logistic) function of a log-scale predictor. In the baseline model (M0), the predictor is $x = \log_2 Q$. In the final model (MAR), the predictor additionally includes two promoter features:

$$x = \log_2 Q + \eta \cdot P_{\text{RAD21}} - \delta \cdot P_{\text{ATAC}},$$

$$\hat{y} = B_0 + \frac{A}{1 + \exp[-k(x - x_0)]}.$$

Equivalently, $2^x = Q \frac{(\text{RAD21 IP/Input}+0.01)^{\eta}}{(\text{ATAC}+0.01)^{\delta}}$, so that promoter RAD21 occupancy increases and promoter accessibility decreases the predicted dependence of a gene on the deleted element. Parameters were estimated by non-linear least squares (SciPy; least_squares, Levenberg-Marquardt with a fallback to a trust-region reflective algorithm, exponents constrained to be non-negative, initialized at A = 0.8 × range(y), k = 1, x0 = median(x) and B0 = min(y)).[46] Fitted values for the 98-pair panel were A = 7.4065, k = 1.0517, x0 = 0.7409, B0 = 0.1364, $\eta = 2.935$ and $\delta = 0.3186$, giving $R^2 = 0.8206$, compared with $R^2 = 0.7468$ for M0. Intermediate models with a single promoter feature were also fitted: promoter H3K27ac (MK, exponent 0.911, $R^2 = 0.7677$), promoter accessibility (MA, exponent 1.040, $R^2 = 0.7689$) and promoter RAD21 (MR, exponent 3.040, $R^2 = 0.8182$). Model fits reported for the full 98-pair benchmark were evaluated in-sample. Separately, an exploratory leave-one-gene-out analysis was performed across 23 genes (94 perturbation-gene pairs), with Otx2 retained in the training set for model calibration.

Model comparison used the Akaike information criterion[47] and its small-sample correction,[48]

$$\text{AIC} = n \cdot \ln\left(\frac{\text{SSR}}{n}\right) + 2(k + 1),$$

$$\mathrm{AIC}_c = \mathrm{AIC} + \frac{2(k+1)(k+2)}{n-k-2},$$

where $k$ is the number of mean-function parameters and the additional parameter is the residual variance. Here, n = 98 perturbation–gene pairs and k is the number of fitted mean-function parameters, with the residual variance counted as an additional parameter. Differences in AICc (ΔAICc) were calculated relative to the Q-only model. Because multiple perturbations targeted the same gene and shared promoter features, AICc values were interpreted as descriptive in-sample comparisons of model fit and complexity.

#### Performance metrics and statistical tests for the model benchmark

Three classes of metric are reported.

**Average precision (AP)** was computed without interpolation, collapsing tied scores, on the binary labels.

**Spearman correlation** between predicted and measured responses. Two implementations were used across the figure panels, one assigning ordinal ranks and one averaging ranks within ties.

**Nonlinear $R^2$** was calculated as the coefficient of determination of the fitted logistic model. Values were obtained from a single in-sample fit (Figures 6D, 6F, 6H, 6I, S10B, S10D–S10G, S11A and S11C) or as the median of 1,000 bootstrap refits (minpack.lm::nlsLM, seed 1; Figures 6C, 6E, S10A, S10C and S10H). Figure 6K compares the in-sample $R^2$ of the fitted promoter-aware model with the zero-shot $R^2$ of AlphaGenome, whereas Figures 6J and S11F report AlphaGenome predictions without logistic-model fitting.

Comparisons between contact sources and configurations were tested as follows. In Figure S10G, nine matched representation × resolution families were compared between Micro-C and Hi-C by an exact two-sided sign-flip test on the mean paired difference ($n = 9$ families): Micro-C exceeded Hi-C in 9 of 9 families for non-linear $R^2$ ($P = 2/512 = 0.0039$), in 4 of 9 for AP ($P = 0.89$) and in 3 of 9 for Spearman correlation ($P = 0.46$). In Figure S10E, 2-kb resolution exceeded 5-kb resolution in 5 of 5 matched comparisons ($P = 0.0625$, exact sign test). In Figure S10H, five contact sources (Hi-C, Micro-C and RCMC at 2 kb with iterative correction, and Manta predictions from the 10B and 500M models at 2,048 bp without balancing) were compared over the $n = 87$ pairs with a defined value in all five sources; the 11 excluded pairs are promoter-promoter pairs of the *Klf1* cluster with no 2-kb Hi-C contact, and all 16 positives are retained.

In Figure S11B, the significance of the promoter-feature terms was assessed by a gene-preserving permutation test: the 24 gene-level promoter values were permuted across genes and broadcast to all pairs of each gene, the full model was refitted for each of 2,000 permutations, and a one-sided $P$ value was computed as (number of permutations with a statistic at least as extreme + 1)/(2,001), giving $P$ = 0.001000, 0.002499 and 0.005997 for the three comparisons shown. For Figure S11D, the multiplicative effect of each promoter feature on the linear-scale model input was calculated using the corresponding single-feature model (MK, MA, or MR). The input scaling factor between the 25th and 75th percentiles of each $\log_2$-transformed promoter feature across the 24 target genes was calculated as $2^{s\theta \cdot \Delta P}$, where θ is the fitted promoter-feature exponent, ΔP is the interquartile range, and s is −1 for H3K27ac and ATAC and +1 for RAD21. The resulting factors were 0.2236 for H3K27ac, 0.5589 for ATAC, and 4.1876 for RAD21. These factors describe changes in the model input rather than ratios of predicted deletion effects. Figure S11E reports the per-gene mean absolute error of the final model relative to the baseline, which improved for 17 of 24 genes.

#### Comparison with a sequence-based model

AlphaGenome (v0.3.0)[49] was used to predict transcriptional responses to perturbations of regulatory elements. The genomic coordinates of the experimentally deleted regulatory elements are provided in Table S3. Target-gene coordinates and transcription start sites (TSSs) were obtained from the mm10 (GRCm38) reference gene annotation. For each regulatory element-gene pair, a 1,048,576-bp genomic sequence centered on the target-gene TSS was used as input. The sequence corresponding to the experimentally deleted regulatory element was replaced with a randomly generated DNA sequence of identical length, preserving genomic distance. Ten independent random-sequence substitutions were generated and evaluated for each pair. AlphaGenome-predicted RNA-seq signals (EFO:0007075; ES-E14 mouse embryonic stem cells) were summed across the target-gene body on the corresponding strand for both the reference and substituted sequences. For each substitution, the percentage change in predicted expression was calculated as ΔP = 100 × (Psub − Pref)/Pref, where Psub and Pref denote the predicted signals for the substituted and reference sequences, respectively. The final prediction score was calculated as the negative mean of $\log_2(1 + \Delta P/100)$ across the ten substitutions, so that positive values indicate predicted reductions in gene expression. These scores were compared directly with experimentally measured deletion effects without task-specific fine-tuning or recalibration.

#### Statistical considerations

Sample sizes and units of analysis (loci, element-gene pairs, loops, loop anchors or cells) are specified in the corresponding figure legends. Pearson correlations were calculated using pairwise-complete observations unless Spearman correlations are indicated. For one-sided permutation tests, empirical $P$ values were calculated as $(b + 1)/(B + 1)$, where b is the number of permutations yielding a statistic at least as extreme as the observed value and B is the total number of permutations. $P$ values were not adjusted for multiple comparisons unless otherwise specified. For comparisons of regulatory-element content in the nested-neighbourhood analysis, $P$ values were adjusted using the Benjamini-Hochberg procedure.[50] Perturbation-benchmark models were evaluated in-sample unless otherwise indicated.

### Supplemental Information

#### Supplementary Tables

**Table S1.** Micro-C and RCMC sequencing datasets and quality-control statistics

**Table S2.** Genomic target regions for region-capture Micro-C

**Table S3.** Regulatory-element deletion constructs and knockout clones

**Table S4.** PGCLC induction efficiencies of knockout clones

**Table S5.** RT-qPCR measurements and gene-expression changes in knockout clones

**Table S6.** Oligonucleotide sequences used in this study
